# Spatial organisation of contact heterogeneity shapes collective scaling in chromosome contact networks

**DOI:** 10.64898/2026.12.27.777038

**Authors:** Kavana Priyadarshini Keshava, Dieter W. Heermann, Arnab Bhattacherjee

## Abstract

Chromosome contact maps encode spatial genome organisation together with heterogeneous contact coverage and a steep dependence of contact frequency on genomic separation. How much of a network’s collective connectivity follows from these two properties alone is unknown. We apply bond percolation to raw Hi-C and Micro-C counts across nested resolution ladders, characterising an effective connectivity scaling that is resolution-dependent rather than an asymptotic universality class. In a factorial comparison of nulls on 43 depth-matched tiles per line in GM12878, IMR90 and K562, neither property alone produces the measured scaling offset, whereas coverage arranged along the distance decay reproduces most of the measured offset, with a negative interaction in all six libraries. In a synthetic long-range network the interaction is positive with independent locus propensities and negative with spatially correlated ones, so within this model family spatial correlation reverses the sign, and the measured values fall within the range of the correlated model. What the null rebuilds depends on the observable: it leaves a small residual in the offset and a larger one in the susceptibility exponent on chromosome 1. A sequential decomposition assigns most of the difference between Hi-C and Micro-C to coverage. During cohesin recovery the collapse-derived threshold falls in 19 of 20 arms and the null reproduces its mean time course, although the response depends on the observable and the resolution. These results give a statistical-physical reference for collective connectivity: differences between maps, assays or conditions should be read against it before being attributed to loops, domains or compartments.

## Introduction

Contact maps from Hi-C and Micro-C are increasingly compared across cell types, developmental stages, disease states and perturbations, and the differences are read as changes in chromatin loops, domain boundaries and compartmental organisation [1–6]. These features arise through mechanisms including cohesin-mediated loop extrusion, CTCF-associated boundaries and compartmental segregation [7–11], and they are associated with gene regulation, replication timing and cellular identity [12–14]. Yet every contact map also carries two statistical properties that vary between datasets. The first is coverage *κ_i_*, the total number of contacts recorded for locus *i*: the row sum of the raw, unbalanced contact matrix, with adjacent bins excluded. Coverage varies from locus to locus, whereas a uniform rescaling of all counts changes the depth without changing relative coverage. The second is the decay *P* (*s*) of contact frequency with genomic separation *s*. Coverage reflects biological variation as well as technical influences such as mappability, GC content, restriction-site density and, in aneuploid cells, copy number [15], and the distance dependence is itself shaped by chromosome organisation, including cohesin activity [16]. A difference between two contact maps therefore cannot automatically be attributed to a change in higher-order chromatin architecture. How much of an observed difference coverage and distance decay explain on their own, and how much needs additional chromosome-specific organisation, remains unresolved.

Existing comparison methods handle coverage and distance dependence mainly through normalization or statistical similarity. Matrix balancing adjusts locus-specific visibility [17–19], subsampling reduces differences in sequencing depth, and reproducibility metrics compare contacts within distance strata [20], smoothed contact patterns [21], graph spectra [22] or local structural features [23]. These approaches have been benchmarked for reproducibility [24], and learned representations can relax the need for direct locus-by-locus comparison [25]. They assess similarity, but they do not directly quantify how much of a contact network’s collective connectivity follows from its coverage profile and distance dependence. Answering that requires comparing the observed network with a statistical reference that preserves these two properties without explicitly encoding loops, domains or compartments.

Although contact maps are built from pairwise interactions, the connectivity they imply is collective: it depends on how those interactions are distributed along the chromosome and on how they combine. Two networks with the same total number of contacts can differ in how readily they link distant genomic regions, and that difference is not visible in any single pair. What is unclear is how much of that collective connectivity follows from coverage heterogeneity and genomic-distance dependence alone, without specifying additional architectural features.

Percolation lets us examine these contributions through collective network connectivity. We represent a contact map as a stochastic graph whose nodes are genomic loci and whose bond probabilities increase with the observed contact counts. As a global connectivity parameter increases, the network passes through a transition at which a giant connected component emerges [26]. We locate the transition by finite-size scaling [27, 28] across a nested ladder of map resolutions, which gives an extrapolated effective threshold and effective scaling exponents without balancing the contact matrix. Percolation has been considered in chromatin before, as a mechanism of phase separation on loop networks [29]. Here we use it as a probe of connectivity. In random networks, heterogeneous degree statistics can produce non-mean-field critical scaling even when the connectivity threshold is determined by those statistics alone [30–33]. Chung–Lu random graphs prescribe a heterogeneous expected-degree sequence without imposing any dependence on genomic distance; when that sequence follows a power law they give a reference for the effect of degree heterogeneity on scaling, and such a graph can show non-classical scaling with no genomic organisation at all. Uncorrelated networks also obey a fixed relation between the two fitted exponents, *γ/ν̄* = 1*/ν̄* for *g >* 3 [33, 34], so the offset *γ/ν̄* − 1*/ν̄* measures departure from it. Chromosome contact networks add a constraint: coverage is arranged along the genome, and contact probabilities decay with genomic separation. Together these shape the spectral structure of the expected-contact matrix and hence the connectivity threshold [35]. The distance-only null is an empirical counterpart of homogeneous one-dimensional long-range percolation; introducing locus-specific propensities yields a heterogeneous long-range network [34, 36]. In its simplest form the bond probability factorises as *q_ij_* ∼ *u_i_u_j_f* (|*i* − *j*|), with locus-specific propensities *u_i_* and a distance kernel *f* ; the question is whether the two together produce connectivity behaviour that neither produces alone. Chung–Lu controls instead calibrate the uncorrelated-network reference. Neither comparison establishes an asymptotic universality class [37, 38]. Here, we investigate how coverage heterogeneity and genomic-distance dependence jointly shape collective connectivity in chromosome contact networks. Using a factorial design of statistical nulls, we find a non-additive contribution of the two properties to the effective scaling offset, in six chromosome 1 windows and in 43 depth-matched tiles from three human cell lines. A synthetic heterogeneous long-range network reproduces the sign of that interaction only when the locus propensities are spatially correlated. We then show that reproducing the offset does not reproduce the individual scaling exponents, so different collective observables report different aspects of the same network. Comparisons between Hi-C and Micro-C, and across cohesin recovery, show how these statistical contributions enter the interpretation of measured chromosome organisation.

## Results

### Collective connectivity and effective scaling in chromosome contact networks

We represent a map as a random graph on its *N* loci. Pair (*i, j*) is joined with probability *q_ij_* = 1 − *e^−θMij /T^* , where *M_ij_* are raw, unbalanced counts and *T* normalises for depth. Pairs with |*i* − *j*| ≤ 1, the polymer backbone, are removed once, at 10 kb (Fig. 1A). The control parameter is the exact mean degree *λ* = (2*/N* ) ∑ *_i<j_ q_ij_*, set by *θ*. Coarse-grained bond probabilities follow the exact OR rule for independent fine-scale bonds, 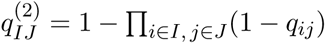, at the same *θ* and *T* . On coarser rungs only the diagonal blocks (*I* = *J* ) are excluded; adjacent blocks are kept, because they still contain contacts with |*i* − *j*| ≥ 2. Fine pairs with |*i* − *j*| = 1 fall only within a block or between adjacent blocks, so the order of the two exclusions does not change the retained graph.

**Figure 1:**
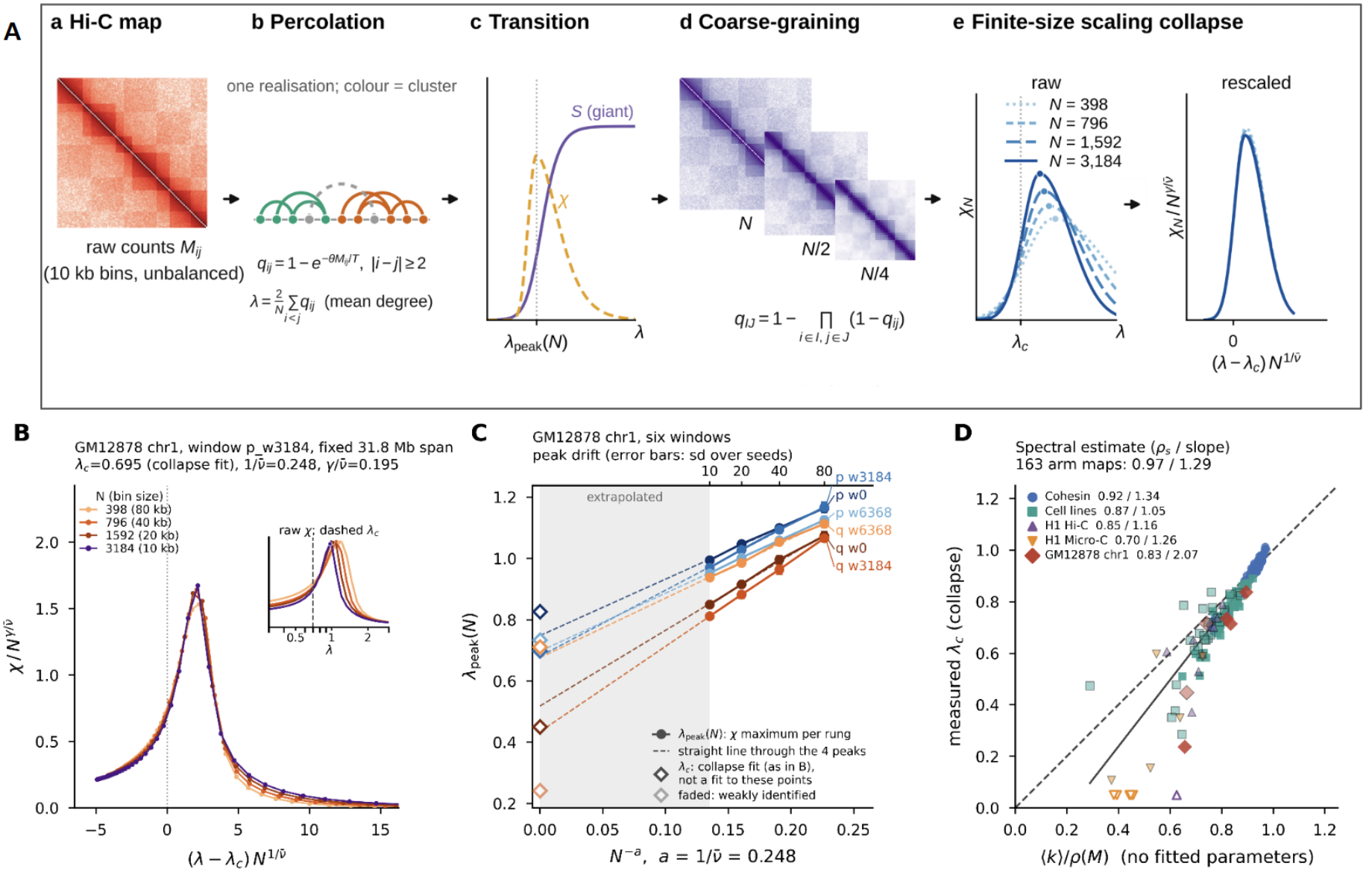
From contact maps to effective connectivity scaling. **(A)** Schematic of the analysis pipeline. Raw contact counts *M_ij_* define bond probabilities *q_ij_* = 1 − *e^−θMij /T^* , excluding adjacent-bin bonds (|*i − j*| ≤ 1) once, at 10 kb;. Bonds are added using the Newman-Ziff algorithm, tracking the giant component and susceptibility *χ* as functions of the mean degree *λ*. Nested genomic coarsening generates a fixed-span resolution ladder, and finite-size scaling yields the effective threshold *λ_c_* and exponents *a* = 1*/ν̄* and *b* = *γ/ν̄*. Matched null models undergo the same analysis. **(B)** Finite-size scaling collapse of *χ/N^b^* against (*λ − λ_c_*)*N^a^* for GM12878 chr1 p_w3184 (31.8 Mb; *N* = 3184-398; 12 seeds), with *λ_c_* = 0.695, *a* = 0.248 and *b* = 0.195. The coarsest rungs separate on the high-*λ* side, indicating corrections to scaling. Inset shows the unscaled susceptibility; dashed line marks *λ_c_*. **(C)** Susceptibility-peak position *λ*_peak_(*N* ) versus *N ^−a^* for p-arm (blue) and q-arm (red) windows of GM12878 chr1, using *a* = 0.248 from (B). Dashed lines denote linear extrapolations; open diamonds indicate collapse-derived *λ_c_*. Extrapolated intercepts agree with *λ_c_* within 0.02 for p_w3184 and 0.08 for the other four windows; q_w3184 (faded; *λ_c_* weakly identified) shows a deviation of 0.19. Shading indicates the extrapolated region beyond the finest resolution. Error bars denote SD across 12 seeds. (**D**) Measured *λ_c_* versus the parameter-free spectral estimate *〈k⟩* /ρ(*M* ), where *〈k⟩* (written *〈κ⟩* in the text) and *ρ*(*M* ) are the mean row sum and largest eigenvalue of the backbone-excluded contact matrix. Dashed and solid lines indicate the identity and the least-squares fit, respectively. Across 163 arm-level maps (100 cohesin-series maps, 20 arms under five conditions, and 63 cell-line maps; not independent), Spearman *ρ_s_* = 0.97 and slope = 1.29 (*R*^2^ = 0.79 about the identity line); the legend gives *ρ_s_*/slope for each subgroup (SI Appendix, Table S4). Hollow symbols indicate seven H1 maps at the fit floor (*λ_c_* = 0.05; bounds, not values), excluded from the statistics; outlined symbols indicate localised leading eigenvectors (*N* · IPR *>* 10).

We construct a nested resolution ladder of *N* = 398, 796, 1592 and 3184 loci within a fixed 31.8 Mb window, which changes the effective resolution of the network and not its genomic extent. On each rung we sweep the bonds with the Newman–Ziff algorithm [39, 40] and record the susceptibility *χ*(*λ*) of the finite clusters. The peak position *λ*_peak_(*N* ) shifts systematically with *N* (Fig. 1C), and a common collapse of all four curves onto one function gives an extrapolated effective threshold *λ_c_* together with two exponents,

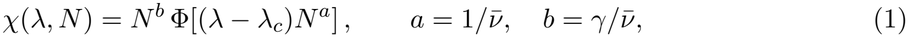

illustrated for one window in Fig. 1B (*λ_c_* = 0.695, *a* = 0.248, *b* = 0.195). The threshold comes from this global collapse (open symbols in Fig. 1C) and not from a separate fit to *λ*_peak_(*N* ), so the map itself locates it, without balancing the matrix. The ladder changes resolution at fixed physics, so *a* and *b* describe the ladder rather than the asymptotic behaviour of the system, and we calibrate them on controls of known class passed through the identical ladder and estimator. The extrapolated threshold lies well beyond the drift of *λ*_peak_(*N* ), rests on a resolution-based scaling ansatz, and shifts with the exponents assumed in the collapse (SI Fig. S13A), so we compare maps analysed identically and do not interpret *λ_c_* in absolute terms.

Two combinations of the exponents carry different information, and we use both throughout:

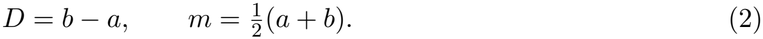

The offset *D* measures whether the two fitted exponents agree with each other; the level *m* is their average, which moves when both exponents move together. A change along the uncorrelated-network relation moves *m* and leaves *D* fixed, whereas a change across it moves *D*. Two networks can share an offset and still differ in their individual exponents, so the comparisons below keep the two coordinates apart.

Judging whether the transition is the generic one needs a reference. At mean field (*a, b*) = (1*/*3, 1*/*3), and across the uncorrelated family the threshold is set by the first two moments of the degree distribution [30, 31, 35]. Because the expected degree of a locus is closely related to its coverage, departures from mean-field scaling have to be evaluated against controls of known class before they can be attributed to chromosome-specific organisation. The measured exponents differ from mean field: in the representative window they are 0.248 and 0.195, and a calibrated collapse statistic rejects the mean-field reference in 28 of 30 windows (SI Appendix, “Two-stage collapse test”). To ask whether they also leave the family of uncorrelated networks, consider the branch 3 *< g <* 4 of percolation on such networks with degree exponent *g* [33, 38], where *β/ν̄* = 1*/*(*g* − 1) and

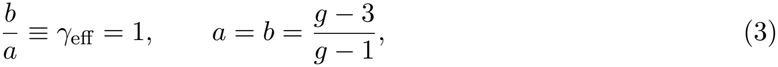

because the tree-level susceptibility has a simple pole whenever the second moment is finite [41], so *γ* = 1 for every *g >* 3, and likewise at mean field. The offset *D* vanishes everywhere in this family. A negative *D* from a free collapse is not by itself evidence against the family. Constrained fits imposing *a* = *b* are rejected in 29, 6 and 0 of 30 windows as the lower fitting edge moves from 5 to 30 to 50% of the susceptibility peak, so the verdict follows the fitting window rather than the data, and we base our conclusions on the offset, which is stable across fitting windows. What is stable is the relative comparison: refit Chung-Lu controls themselves return negative offsets, and the real windows are 0.027 to 0.035 more negative at every edge (−0.030 ± 0.002, −0.027 ± 0.003 and −0.035 ± 0.003 at the 5, 30 and 50% edges), in 30 of 30 windows. The controls of the original calibration instead sit near zero: the absolute calibration depends on the analysis setting (ladder, grid and fit edge; *SI Appendix*, Table S2), so real maps are compared only with controls analysed in the same setting (SI Appendix, “Calibration on controls of known class” and “Constrained refit”). We use the effective label *ĝ* only as a calibrated ordering coordinate for maps analysed identically, and do not read it as a degree-tail exponent.

The threshold has a simple spectral approximation. For sparse, locally tree-like random graphs with independent bonds and a sufficiently delocalised leading eigenvector, extensive connectivity appears when the leading eigenvalue of the bond-probability matrix reaches one [35]. To first order in *θM/T* this gives, in mean degree, *λ_c_* ≃ ⟨*κ*⟩*/ρ*(*M* ), where *M* is the raw contact matrix with the backbone entries |*i* − *j*| ≤ 1 set to zero, as in the simulated graph, *ρ*(*M* ) is its spectral radius, and ⟨*κ*⟩ is the mean of its row sums *κ_i_* = ∑ *_j_ M_ij_*. Evaluated with no fitted parameter on 163 arm-level maps (100 maps of a perturbation time series, 20 arms at five conditions, and 63 arm maps from GM12878, IMR90 and K562), the expression ranks the collapse threshold closely (Spearman *ρ* = 0.97) and accounts for 79% of the variance about the identity line (Fig. 1D).

Quantitative agreement is dataset-dependent. It is good for the cohesin series (*R*^2^ about the identity line 0.89) and poor for the cell lines (0.36), the H1 Hi-C arms (0.03), the six chr1 windows (0.02) and the H1 Micro-C arms (−0.46; maps at the fit floor excluded) , where the leading eigenvector is most often localised on a few loci. The least-squares slope of measured on predicted *λ_c_* is 1.29, so measured thresholds spread more widely than predicted. The 163 observations are not independent, since 100 are repeated time points on 20 arms, and agreement across arms does not establish tracking within arms. We read ⟨*κ*⟩*/ρ*(*M* ) as an approximate physical predictor and not as a quantitative threshold relation (SI Appendix, “Closed-form threshold”). It does use the whole matrix and not only its row sums: the degree-only estimate ⟨*κ*⟩^2^*/*⟨*κ*^2^⟩, to which it reduces when *M* has rank one, ranks the maps nearly as well (Spearman *ρ* = 0.94) but accounts for only 18% of the variance about the identity line. Unlike the collapse, it does not depend on the exponents, which matters for the threshold comparisons below.

### Coverage heterogeneity and distance decay interact non-additively to shape effective scaling

To separate the contributions of the two properties, we built four nulls in which they are varied independently: flat coverage without distance decay (an Erdős–Rényi reference), measured coverage heterogeneity without distance decay (a Chung–Lu construction), measured distance decay with flat coverage, and both together (Fig. 2A). All four pass through the same ladder, mask, backbone removal and estimator as the real map, and none of them encodes loops, domains or compartments explicitly, although the input profiles may carry statistical signatures of these features. Writing *D_cp_* for the offset of the null with coverage *c* and distance decay *p*, each absent (0) or measured (1), the design gives an interaction

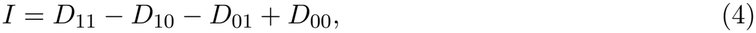

which measures how far the combined effect departs from the sum of the separate ones. All four constructions were evaluated on the same *λ* grid.

**Figure 2:**
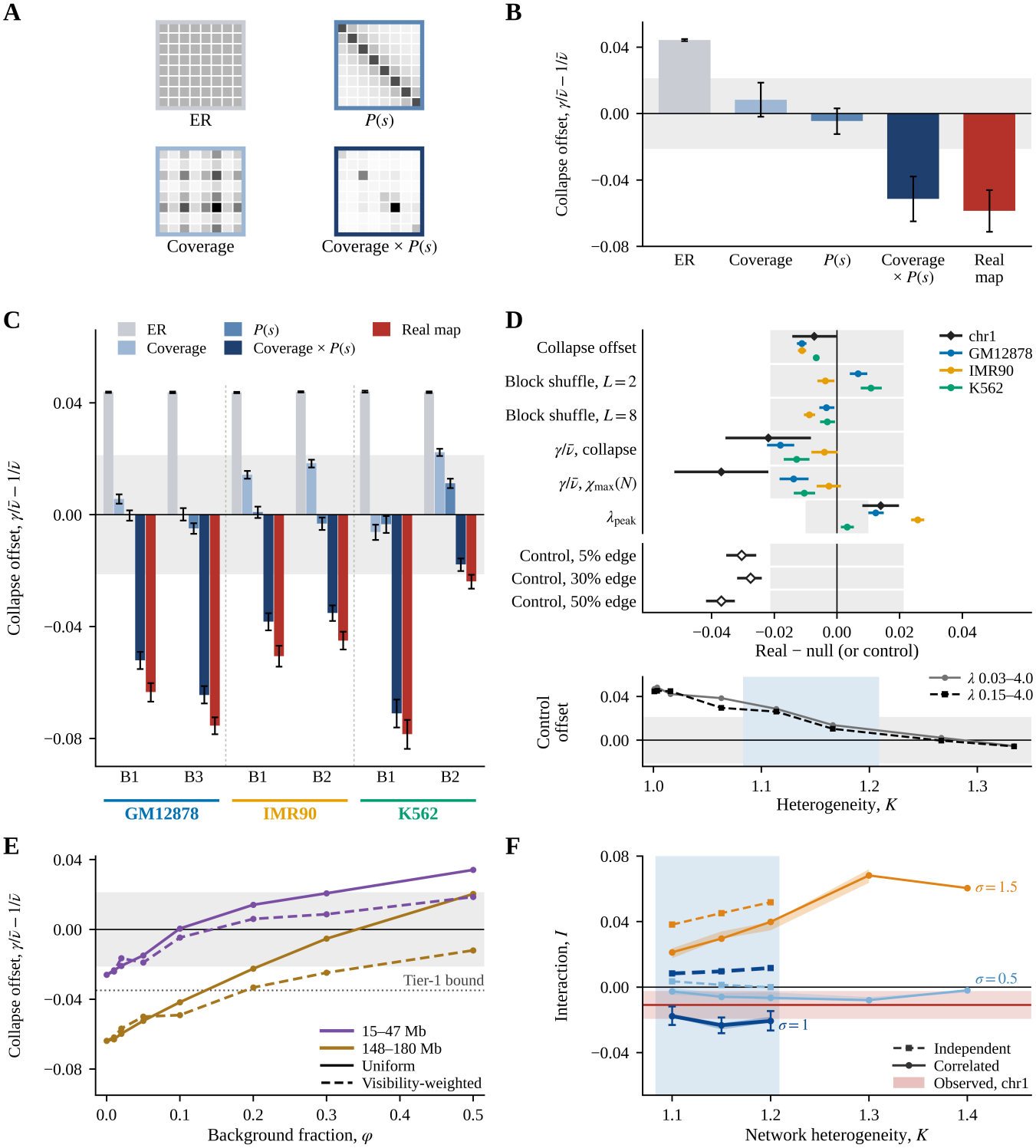
Coverage heterogeneity and distance decay jointly shape the effective connectivity scaling. The collapse offset, *γ/ν̄* – 1*/ν̄*, comes from a finite-size collapse of *χ*(*λ, N* ) on *N* = 398–3184 bins of 10 kb. Absolute offsets carry an estimator bias, so only differences at matched *K* = 〈*k*^2^⟩ */* 〈*k*⟩^2^ are interpreted; grey bands, ±0.021, show the calibrated bias and are not equivalence margins. Intervals are 90%. (*A*) Null constructions (schematic, not data): flat (ER), coverage only, distance decay *P* (*s*) only, and coverage ×*P* (*s*) at the *K* of the real map; frame colours as in *B* and *C*. (*B*) Offsets in six GM12878 chr1 windows (31.8 Mb each; mean, *t*-interval). The interaction, [coverage × *P* (*s*) – *P* (*s*)] – [coverage – ER], is –0.011 [– 0.019, –0.002], negative in five of six windows. (*C* ) The same comparison in 234 tile–library pairs (*n* = 42, 35, 43, 42, 30 and 42 tiles, left to right). Error bars on individual bars are 90% bootstrap intervals from resampling tiles within each library. Interactions, left to right, are –0.014, –0.016, –0.010, –0.006, –0.017 and –0.008; their 90% intervals are computed separately by resampling whole chromosomes, and all exclude zero (SI Appendix). The two libraries of a line share tiles, so no pooled interval is given. (*D*) Top, real minus null: offset against the *K*-matched null, offset against block-shuffled coverage (blocks of *L* bins; at *L* = 8 the null is not *K*-matched), *γ/ν̄* from the collapse and from the growth of *χ*_max_(*N* ), and the finest-rung peak position *λ*_peak_ (absolute *λ*; band ±0.01). Diamonds, the six chr1 windows; circles, cell lines. Middle, open diamonds: real minus known-class control graphs at the nearest control level of the fitted *ĝ* (30 GM12878 windows, chr1–3; arm-cluster bootstrap), at fit edges of 5, 30 and 50% of *χ*_max_. Bottom, offset of known-class controls (true value 0) against *K* for two *λ* ranges. (*E*) Offset against injected background fraction for two chr1 windows; dotted line, Tier-1 bound. With uniform background the offset crosses zero at *φ* = 0.10 (15–47 Mb) and 0.34 (148–180 Mb). (*F* ) Interaction in the model *q_ij_* = 1 − exp(*–A u_i_u_j_ |i*–*j| ^−σ^*) at equal realised *K*, for independent and spatially correlated propensities *u* (line, 16-bin kernel; shading, range over kernels of 12–20 bins; intervals shown for *σ* = 1). Ten realisations per cell; fits at a parameter bound are dropped; *σ* = 2 is not identified. Red, observed chr1 interaction and its interval. Pale blue in *D* and *F*, *K* range of the real chr1 windows.

In the six GM12878 chr1 windows the flat reference sits at *D*_00_ = +0.044, and the null carrying both properties reaches *D*_11_ = −0.0514, about 88% of the measured offset of −0.0586. The single-factor steps include the estimator’s *K*-dependent bias, so we interpret the interaction rather than the individual steps. The step from the Erdős–Rényi reference to the Chung–Lu construction follows the estimator-bias curve of Chung–Lu controls as network heterogeneity *K* rises (Fig. 2D; *SI Appendix;Table S1* ). The interaction does not share this problem. On known-class controls with true offset zero (*g* = 3.1 to 50, ten realisations each, same ladder, grid, and fitting window), the estimator bias is strongly curved but depends on the network heterogeneity *K* rather than on the fitted exponent *ĝ*: for *g* ≥ 4.5 the fitted *ĝ* saturates near 3.9 to 4.0 while the bias keeps rising from +0.010 to +0.045 (*SI Appendix*, Fig. S7 and Table S1). At matched *K* this curve reproduces both corners without distance decay (Erdős–Rényi residual −0.001, Chung–Lu −0.009). Because Eq. 4 compares corners at matched *K*, the calibrated *K*-dependent component of the bias approximately cancels from *I* once all four corners are analysed on one *λ* grid (remaining contribution +0.0003); because this calibration uses networks without distance decay, it does not establish that the bias is independent of the distance kernel or of multiscale heterogeneity. With the four corners on a common grid, *I* = −0.011 (90% CI −0.019 to −0.002), negative in five of six windows (Fig. 2B). The combination of the two properties therefore moves the offset further than the sum of their separate effects. The non-additive part is about 11% of the total movement from the flat reference to the combined null (−0.011 of −0.096), so most of that movement is additive; the interaction matters because it is reproducibly negative across libraries and is tied to the spatial arrangement of coverage (below).

The interaction does not account for the whole offset. The residual of the real maps from the matched null is −0.007 (90% *t*-interval −0.014 to −0.0002), about an eighth of the measured offset. This small but resolved residual is the part of the offset that this particular null does not reproduce. The same pattern holds beyond chromosome 1.Repeating the design on 43 depth-matched tiles per line in GM12878, IMR90 and K562 (3,184 bins per tile, 234 usable tile–library pairs), on the same *λ* grid as chr1, the interaction is negative in every line (Fig. 2C). The combined null reproduces 84, 77 and 86% of the real offset there, and real minus matched null is −0.011, −0.011 and −0.007, respectively, of the same order as on chr1. We computed the interaction per tile, retaining each tile’s chromosome and library identity, and resampled at the chromosome level with tiles paired. We report the two libraries of each line separately, without pooling: −0.014 and −0.016 (GM12878), −0.010 and −0.006 (IMR90), and −0.017 and −0.008 (K562). All six 90% intervals exclude zero, and 90 to 100% of tiles are negative in each library. A coarser sweep starting at *λ* = 0.03 gave values 0.002 to 0.005 more negative, which we take as a systematic uncertainty on the size, not the sign. Tiles with high *K* could not all be identified (24 of 258 pairs), so the result describes mainly the lower-*K* range.

Two comparisons bear on how well the null does, and they answer different questions. The first measures the departure of the real maps from an uncorrelated-network reference: the offsets of the real windows are more negative than those of Chung–Lu controls at matched *g* by 0.030, 0.027 and 0.035 at lower fitting edges of 5, 30 and 50% of the susceptibility peak, respectively, and are more negative in 30 of 30 windows at every edge (SI Appendix, Constrained refit). The second measures how much of the real offset the statistical null rebuilds: paired over the six chr1 windows, the residual after the matched coverage-and-distance null is −0.007 (90% *t*-interval: −0.014 to −0.0002, *n* = 6). These comparisons use different window sets, different references and different pipelines: 30 windows against Chung–Lu controls and six against a matched null. Their absolute offsets are therefore compared within, not across, these sets. (Fig. 2D) therefore shows them separately: the top group is real minus the null maps (the *K*-matched null and block shuffles at *L* = 2 and *L* = 8, with *γ/ν̄* from the collapse and from *χ*_max_(*N* ), and *λ*_peak_), and the open symbols are real minus the Chung–Lu controls at each of the three fitting edges.

What the null rebuilds depends on the observable (Fig. 2D). The offset differs from the *K*-matched null by −0.007 on chr1 and by −0.011 to −0.007 in the cell lines, about 12% of the real offset on chr1 and 14 to 23% in the cell lines. The exponent *b* = *γ/ν̄* differs between the real map and its *K*-matched null by −0.022 ± 0.007 on chr1 (six-window mean ± s.e., 0.189 against 0.211), about three times the offset difference (−0.007±0.0035), and by −0.018, −0.004 and −0.013 in the GM12878, IMR90 and K562 cell lines (the IMR90 interval includes zero). Measured from the growth of *χ*_max_(*N* ) without a collapse, the differences are −0.014, −0.003 and −0.010, within 0.005 of the collapse values (the IMR90 interval again includes zero); on chr1 the same estimate gives −0.037 ± 0.007, which lies 0.015 ± 0.008 (paired s.e.) below the collapse value, a gap that is not resolved with six windows (90% *t*-interval −0.002 to 0.032). Both estimators therefore give a difference in *b* several times the offset difference on chr1, so it is not specific to the collapse fit. What separates *b* from the offset is the 1*/ν̄* term, which moves by −0.015 ± 0.009 in the same direction: the two exponents shift together along the collapse ridge (window-by-window correlation 0.95), so their difference, the offset, moves far less than either. The finest-rung *λ*_peak_ differs by +0.014 on chr1 and by +0.012, +0.026 and +0.003 in the cell lines; it is not an offset-type quantity and has no equivalence band, so we read it only as a diagnostic. Networks that agree in *D* can therefore differ in the individual exponent, so agreement in one collective observable does not establish that two networks are equivalent, although on these data that statement rests on chromosome 1.

This residual is not necessarily pair-specific structure. The matched nulls reproduce the excess coverage heterogeneity *K* − 1 of the real map at the native 10 kb resolution but exceed it by about 21% after coarse-graining to *N* = 398 (Methods; Tables S5 and S6), so unmatched multiscale heterogeneity remains a candidate for part of the difference. Rearranging coverage along the chromosome changes the individual exponents more than it changes the offset. At block length *L* = 32, block shuffling raises *b* toward the distance-only value (1*/ν̄* from 0.247 to 0.298, and *γ/ν̄* from 0.189 to 0.228), shifting the level *m* and showing that arrangement on scales above 80 to 320 kb affects the exponents. The offset, however, changes by only 0.011 (−0.070 for the shuffled maps against −0.059 for the real windows;SI Appendix, Table S6 ). The offset nevertheless follows the realised heterogeneity *K* of the shuffled map: across block lengths from 2 to 2048 bins, *K* increases with block length and the offset changes accordingly (SI Fig. S6). The block shuffle at *L* = 32 carries 1.4 to 1.5 times the real excess *K* and is therefore not *K*-matched. The full shuffle loses most of its excess *K* at coarse rungs (*K* − 1 falls to 0.23 of the real value at *N* = 398), so its offset (−0.058) is not interpreted.At *L* = 2, where the excess *K* over the real map is about 0.01, the real-minus-block-shuffle offsets are +0.007, −0.004 and +0.011 in GM12878, IMR90 and K562; at *L* = 8 they are −0.003, −0.009 and −0.003, but there the block null carries 0.02 to 0.04 more *K* and is not *K*-matched. These compare with −0.011, −0.011 and −0.007 for the *K*-matched null, showing that the sign depends on the construction. Changes in the offset after rearrangement are strongly associated with changes in the realised heterogeneity *K*, whereas the individual exponents also move with the spatial organisation itself. These comparisons do not separate the two contributions, and two of the six chr1 windows do not follow the common offset-against-*K* relation at all (SI Fig. S6). What is clear is that the offset is sensitive to arrangement rather than invariant to it. Adding structureless contacts moves the offset toward zero and can remove it (Fig. 2E). We injected background at 10 kb into two 31.8 Mb chr1 windows. A uniform background, which dilutes coverage heterogeneity, raises the offset from −0.026 (p arm) and −0.064 (q arm) through zero at injected fractions of *φ* ≈ 0.10 and 0.34; the q-arm window crosses the Tier-1 bound (−0.035) at *φ* ≈ 0.14, whereas the p-arm window starts above it. Only the uniform p-arm curve leaves the bias band (+0.034 at *φ* = 0.5). A visibility-weighted background, which leaves heterogeneity nearly unchanged, has a weaker effect: at *φ* = 0.5 the offset is +0.019 in the p-arm window and still −0.012 in the q-arm window, which crosses the Tier-1 bound at *φ* ≈ 0.19. The offset cannot be characterised by the amount of coverage heterogeneity alone and is sensitive to how heterogeneous contact propensities combine with the distance kernel. Background injection also changes other properties of the matrix, so it is a controlled perturbation consistent with that reading rather than a demonstration of it; random long-range shortcuts are in any case expected to drive percolation on a lattice-like graph toward mean field beyond a crossover size [42].

A synthetic model gives the sign of the interaction. In a network with *q_ij_* = 1 − exp[−*A u_i_u_j_*|*i* − *j*|*^−σ^*], passed through the same ladder and estimator, we compared independent log-normal propensities *u* with spatially correlated ones (a Gaussian kernel of 12, 16 or 20 bins and a white fraction of 0.25, taken from the measured coverage autocorrelation). The two families share the same marginal propensity distribution and are compared at equal realised network heterogeneity *K*, because matching the propensities alone does not match the network. At *σ* = 1 and *K* = 1.10–1.20 the interaction is positive for independent propensities (+0.008 to +0.012) and negative for correlated ones (−0.016 to −0.026); all 90% intervals exclude zero (Fig. 2F; SI Appendix, Table S13). The reversal is specific to *σ* ≈ 1: at *σ* = 0.5 the interaction is near zero for independent propensities and at most weakly negative for correlated ones, at *σ* = 1.5 both families are positive, and at *σ* = 2 the collapse is not identified. The measured chr1 interaction (−0.011, 90% CI −0.019 to −0.002) lies between the two families at *σ* = 1, about 1.5 to 2.4 times smaller than in the correlated one. At *σ* = 1 the correlated model also approximates the chr1 offsets of the coverage-only and coverage ×*P* (*s*) nulls, but it underestimates that of the *P* (*s*)-only null (−0.030 against −0.049, relative to the flat graph). Spatially correlated coverage is therefore sufficient for a negative interaction in this model and a plausible contributor in the real maps; it is not established as the cause. This is consistent with the factorial result: the empirical null is built from the measured coverage in its measured genomic order, so it already carries that spatial correlation, whereas the independent model does not.

### Assay-dependent coverage contributes to the difference in collective connectivity between Hi-C and Micro-C

A difference between two maps can come from losing reads or from redistributing them, and the two act differently here. Independent thinning admits an exact ensemble identity: writing *ε* = 1−*e^−θ/T^* , a bond is occupied when at least one of its *M_ij_* reads fires, so *q_ij_* = 1 − (1 − *ε*)*^Mij^* , and thinning each read independently with probability *p* while running the model at per-read probability *ε^′^* reproduces the unthinned ensemble at *ε* = *pε^′^*. Since 1 − (1 − *ε*)*^M^* ≤ *εM* , a map needs at least *λ_c_N/*2 reads to reach its critical point at all, about 4 × 10^3^ for chr1-q at 10 kb against 9.5 × 10^7^ available, and thinning six chr1 windows accordingly leaves *λ*_peak_ and the offset unchanged down to 1*/*512 depth (SI Fig. S7A). The identity does not guarantee identical estimates for individual thinned maps, so this probes sampling fluctuations and not systematic depth effects such as library complexity; replicate libraries of the same cells are the real test of those (SI Appendix, “Cell-line comparison”). Uniform rescaling of the counts leaves the model unchanged, so a protocol that only changes efficiency acts like depth. A protocol that redistributes contacts among loci changes the state itself.

Micro-C fragments chromatin to mononucleosomes with micrococcal nuclease [43, 44]. Hi-C and Micro-C of H1 human embryonic stem cells, compared at matched depth and bin size [43], differ in exactly that way: on chr10 at 10 kb the coefficient of variation of coverage is 0.34 for Micro-C against 0.28 for Hi-C, at equal reads in the window (Fig. 3A). On 10 of 11 chromosome arms Micro-C sits further from mean field than Hi-C, and on the five arms where both fits are clean (chr2-p, chr9-p, chr10-p, chr15-q and chr16-p) the difference is Δ*g* = −0.34 ± 0.03, negative in 5 of 5 (Fig. 3B). On the remaining six arms at least one of the two maps has *λ_c_* on the fit floor, where *g* is only an upper bound, and those arms are excluded from the summary. A null built from each map’s own coverage and *P* (*s*) reproduces the real *g* for both assays without a systematic offset (null − real, mean ± s.e. over the five clean arms: Hi-C −0.01 ± 0.02, Micro-C +0.02 ± 0.03; single arms differ by up to 0.06 and 0.09, in both directions; values not plotted), and it reproduces the protocol gap to within 0.03 ± 0.03.

**Figure 3:**
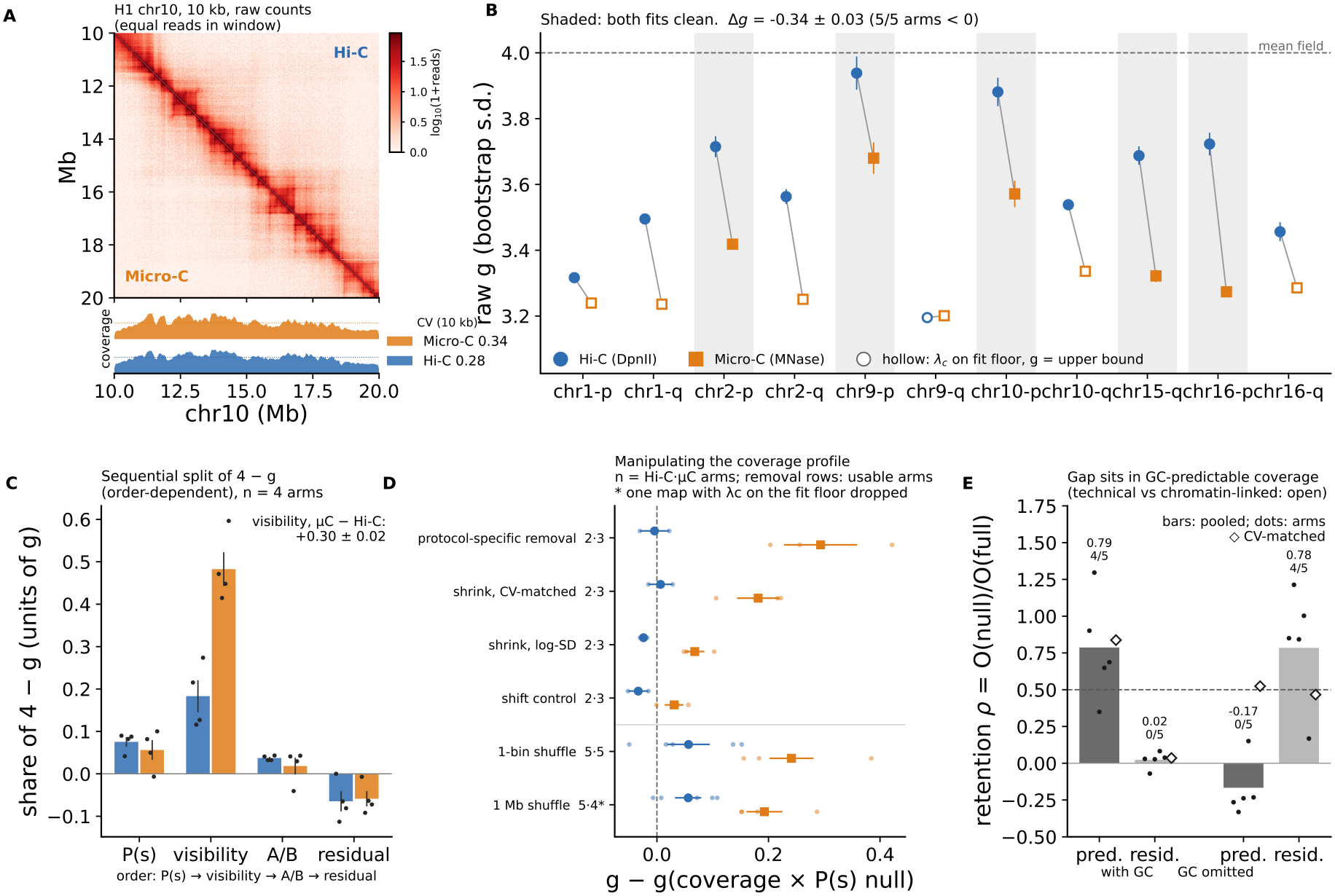
Assay-dependent coverage accounts for much of the difference between Hi-C and Micro-C (H1, depth-matched). (**A**) Raw counts for H1 chr10 at 10 kb with equal reads in the window, Hi-C above the diagonal and Micro-C below, with the two coverage tracks beneath; the coefficient of variation of coverage at 10 kb is 0.34 for Micro-C and 0.28 for Hi-C. (**B**) Raw *g* (bootstrap s.d.) for Hi-C (DpnII, blue) and Micro-C (MNase, orange) on 11 chromosome arms. Shaded: the five arms where both fits are clean, giving Δ*g* = –0.34±0.03 (5 of 5 below zero). Hollow markers: *λ_c_* on the fit floor, so *g* is an upper bound. Dashed line, mean field. **(C)** Sequential split of 4 − *g* into the *P* (*s*) kernel, coverage, a compartment-associated term, and a residual, replaced in that order, on four arms. The coverage term shows the largest difference between the protocols, +0.30±0.02 (Micro-C minus Hi-C). The split is order-dependent, and the residual is the part of 4 –*g* that a null with *P* (*s*), coverage and A/B compartments does not reproduce; it is not a measurement of loops and domains. **(D)** Manipulations of the coverage profile: *g* minus *g* of the coverage ×*P* (*s*) null for protocol-specific removal, shrinks matched in coefficient of variation and in log s.d., a shift control, and single-bin and 1 Mb block shuffles. Arm counts (Hi-C · Micro-C) are given at the left of each row; removal and shrink rows use the usable arms only. *, the 1 Mb shuffle of Micro-C chr16-p is excluded because its *λ_c_* lies on the fit floor. **(E)** Retention *ρ* = *O*(null)*/O*(full) for nulls built from the sequence-predicted and residual parts of coverage, with and without GC content in the regression. Bars, pooled over arms; dots, individual arms; diamonds, CV-matched (equivalently *K*-matched, *K* = 1 + CV^2^). Fractions give the arms in which at least half the statistic is retained. The statistic *O* is defined in SI Appendix, “Sequence-bias control”.

Splitting the departure 4 − *g* by successive replacement in the null, first the distance kernel, then coverage, then compartments, then whatever is left, assigns most of the difference between the assays to coverage (Fig. 3C, four arms). The kernel term is about 0.08 for Hi-C and 0.06 for Micro-C, and the compartment-associated term about 0.04 and 0.02; the coverage term is about 0.18 for Hi-C and 0.48 for Micro-C, a difference of +0.30 ± 0.02; and the remaining difference between the compartment-augmented null and the real map is small and slightly negative in both (about −0.06). That last term is a residual, g of the compartment-augmented null minus g of the real map; no loop or domain model is fitted, so it does not measure loops and domains on its own. As with any sequential decomposition, the split depends on the order of replacement (Methods). Under this order the coverage term shows the largest difference between the protocols and the compartment-associated term is small, which is the conclusion the factorial design reaches by another route. The distance decay does differ between the protocols, with Micro-C steeper at every scale on every arm (SI Fig. S11), yet the kernel term differs by only −0.015 ± 0.011 between them (11 arms), so the steeper decay does not carry the difference in g.

Manipulating the coverage profile moves *g* in the direction this implies (Fig. 3D). Removing the protocol-specific component of coverage raises g of the Micro-C null toward mean field (+0.29), and an untargeted shrink to the same coefficient of variation does so in part (+0.18); a shrink matched in log s.d. has a smaller effect (+0.07), and the shift control changes little (+0.03). Hi-C hardly moves at all; the shift control moves neither. Shuffling coverage in 1 Mb blocks, which changes the arrangement while leaving the distribution nearly intact, moves Micro-C by about 0.19 and Hi-C by about 0.06, the same arrangement test used on the GM12878 windows, here in a second dataset; shuffling single bins mixes arrangement with a drop in the coefficient of variation. The removal and shrink rows rest on two Hi-C and three Micro-C arms the 1-bin shuffle on five and five arms and the 1 Mb shuffle on five and four, so how much of the 0.34 gap coverage accounts for depends on how coverage is matched, and these rows are not generalised to other chromosomes.

Coverage mixes chromatin accessibility with mappability, GC content and restriction-site density [15, 45]. We modelled per-bin coverage by a negative-binomial regression on splines of GC content, mappability and, for Hi-C only, restriction-site density, which predicts held-out 1 Mb blocks with *R*^2^ of 0.70 to 0.92 on five arms, and built one null from the sequence-predicted coverage and one from the residual (Fig. 3E). With GC content in the model the sequence-predicted null retains 79% of the Hi-C–Micro-C gap in *g* (at least half in 4 of 5 arms) and the residual null 2% (0 of 5). Omitting GC content reverses both verdicts, to −17% for the sequence-predicted null and 78% for the residual. Micro-C coverage depends on GC content 1.5 to 1.8 times more strongly than Hi-C coverage on every arm, and the restriction-site term is small. The retention statistic is defined in SI Appendix, “Sequence-bias control”; it is a ratio of differences in *g* between the two protocols and is not the offset *D*.

Taken together, these comparisons show that an assay-dependent redistribution of contacts can change effective network scaling even after depth matching, and that coverage accounts for a substantial, matching-dependent part of the Hi-C to Micro-C difference. Attributing that part to sequence-predictable coverage depends on whether GC content is counted as a sequence covariate, and GC content at this scale is associated with compartments and accessibility as well as with experimental visibility. The analysis identifies a statistical contribution of coverage without separating technical from biological origins.

### Coverage and distance decay account for part of a resolution-dependent connectivity response during cohesin recovery

Cohesin shapes the decay of contacts with genomic distance, and washout of auxin in the RAD21 degron system restores it [16]. Across 20 chromosome arms the collapse-derived effective threshold falls by about 1.5% between 20 and 60 minutes after washout and then stays at that level to 180 minutes; it is lower at 180 than at 20 minutes in 19 of 20 arms (Fig. 4A). One arm, chr10-q, is conspicuously noisy and is kept in every analysis below.

**Figure 4:**
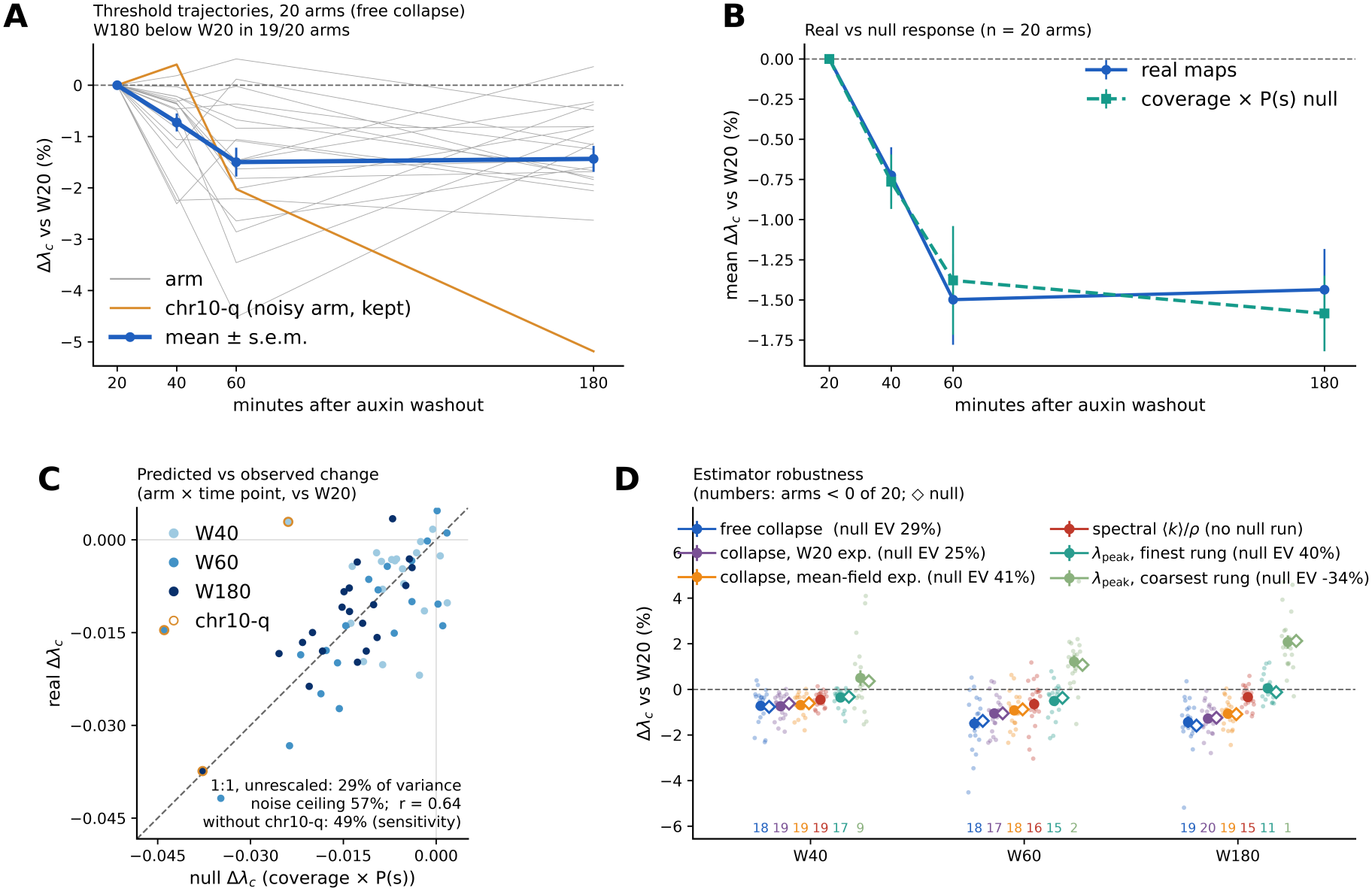
Cohesin recovery lowers the collapse-derived threshold, and coverage ×*P* (*s*) reproduces its mean time course. (**A**) Change of *λ_c_* relative to 20 minutes (%) against minutes after auxin washout, free collapse, for 20 arms (grey) and their mean (blue, ±s.e.m.); *λ_c_* is lower at 180 than at 20 minutes in 19 of 20 arms. The noisy arm chr10-q (orange) is kept. (**B**) Mean change of *λ_c_* for the real maps and for the coverage ×*P* (*s*) null, over the same 20 arms. (**C**) Real against predicted change, one point per arm and time point. Unrescaled, the null explains 29% of the variance about the 1:1 line (*r* = 0.64) against a noise ceiling of 57%; without chr10-q, 49%. (**D**) The same change read with six estimators on the same arms: free collapse, collapse with the exponents fixed at their 20-minute values, collapse with mean-field exponents, the spectral estimate 〈*κ*⟩ */ρ*(*M* ), and the directly measured susceptibility peak at the finest and at the coarsest rung. Filled symbols, real maps; open diamonds, the coverage ×*P* (*s*) null (mean over seeds); small dots, individual arms. Numbers below each group give the arms of 20 in which the change is negative. The legend gives the variance in the real change explained by the null for each estimator.

A null built from each map’s coverage profile and distance decay reproduces the mean time course closely. Both the real maps and the null fall to about −1.5% by 60 minutes and stay there, and at 180 minutes the real mean is −1.4% against −1.6% for the null (Fig. 4B). The average threshold response during recovery is thus close to what the two contact statistics alone predict.

Arm by arm the agreement is weaker. Pooled over arms and time points the null prediction correlates with the observed change (*r* = 0.64, *r*^2^ = 0.41; 0.60 within time point) and, used without rescaling, explains 29% of the variance against a noise ceiling of 57% (Fig. 4C). Omitting chr10-q as a sensitivity analysis raises this to 49% (*r* = 0.72). The null captures the average response better than the differences between arms.

Which observable is read matters more than which exponents are assumed (Fig. 4D). At 180 minutes the threshold is lower than at 20 minutes in 19 of 20 arms under the free collapse, in 20 of 20 with the exponents fixed at their 20-minute values, and in 19 of 20 with mean-field exponents, so the direction does not follow from the fitted exponents. The parameter-free spectral estimate agrees in 15 of 20. The directly measured susceptibility peak does not: it is lower in 11 of 20 arms at the finest rung and in 1 of 20 at the coarsest, where the mean response changes sign. Sign counts at 40 and 60 minutes are given in (*SI Appendix*, SI Table S9). The recovery-associated change is therefore a robust property of the collapse-derived threshold, which is an extrapolation across the whole ladder, and not a resolution-independent displacement of the susceptibility peak. This statement concerns the collapse-derived threshold; other observables are compared in *SI Appendix*. Where the null was run, it explains 25 to 41% of the variance in the real change, and −34% at the coarsest rung.

The threshold remains the most method-sensitive quantity in this work. For one window *λ_c_* is 0.609 or 0.703 depending on the exponents assumed in the collapse (SI Fig. S13A), a 14% difference against a 1.5% effect, and it is an extrapolation lying about 1.5 times further beyond the ladder than the whole drift of *λ*_peak_(*N* ) across it (Fig. 1C). The comparison is paired and within arm under one fixed procedure, so a systematic difference of this kind is expected to cancel largely, and the estimator panel shows that it does within the collapse family. A transient dip in the effective label *g* at 60 minutes and its partial reproduction by the null, together with the weak associations between the change in sequence-adjusted coverage and compartment E1, insulation score and distance to the nearest TAD boundary, are reported in SI Appendix, “Cohesin recovery: estimators and secondary analyses”.

Changes in coverage and distance decay therefore account for a measurable part of the connectivity response that accompanies cohesin restoration, and for most of its mean time course. The remainder is the candidate contribution of cohesin-dependent architecture beyond coverage and distance decay.

## Discussion

Collective connectivity in chromosome contact networks is not determined only by features that can be pointed to on a map. Heterogeneous contact coverage and the decay of contact frequency with genomic separation together generate most of the measured effective scaling offset, and they do so non-additively. Neither alone reproduces the measured offset; arranged together along the chromosome they produce most of the measured one, and more than the sum of their separate effects, in six chromosome 1 windows and in 43 depth-matched tiles from three human cell lines. A multiplicative null built from these two summaries, with no loops, domains or compartments specified, reproduces 77 to 88% of the offset, and injecting structureless contacts removes it. A synthetic heterogeneous long-range network puts a condition on the sign: with independent locus propensities the same interaction comes out positive, and only spatially correlated propensities turn it negative. The measured interaction lies within the range of the correlated model and well below the independent one, so within the tested model family the sign is consistent with spatially arranged coverage. The empirical null keeps the measured coverage in its measured order, so it already carries that arrangement, and the synthetic comparison names an ingredient the independent model lacks rather than contradicting the factorial result. These results identify a statistical origin for part of the collective behaviour of contact networks. Connectivity differences between maps, assays or conditions must therefore be read against this reference before they are attributed to loops, domains or compartments.

Where that null stops working is as useful as where it works, and the answer depends on the observable. The paired differences between the real maps and the matched nulls are small next to the offsets they rebuild: −0.007 against −0.059 on chromosome 1, and −0.011 to −0.007 in the cell lines. On chromosome 1 that difference is small but resolved, and it identifies what this particular null does not reproduce. The individual exponent behaves differently again: on chromosome 1 it sits 0.022 below the matched null (0.037 from the growth of *χ*_max_), several times the residual in the offset, while in the three cell lines it sits 0.004 to 0.018 below, with the IMR90 interval including zero. Agreement in one collective observable therefore does not establish that two networks behave alike, although on these data that statement rests on one chromosome. The two coordinates also respond differently when coverage is rearranged: the shift in the offset is strongly associated with the heterogeneity the new arrangement realises, while the individual exponents move with the arrangement as well, and the present comparisons do not separate those contributions. Part of the residual may be unmatched multiscale heterogeneity rather than pair-specific organisation, since the nulls match the excess heterogeneity of the real maps at the native resolution and exceed it after coarse-graining.

The experimental implication is that coverage is not only a nuisance variable. It is commonly removed by matrix balancing or related normalisation before maps are compared [17, 18], which is appropriate for many questions. For collective network observables, coverage heterogeneity is itself one of the determinants of the measured behaviour, so the connectivity of the observed network and that of its normalised representation are different objects and answer different questions. The two observables are complementary and report different aspects of the same network. The comparison between Hi-C and Micro-C makes the point concretely: the two assays of the same cells differ in their effective scaling coordinate by 0.34, a sequential decomposition assigns almost all of that difference to coverage and little to compartments or to loops and domains, and the attribution of coverage itself to sequence-predictable components turns on whether GC content is counted as technical.

For biological perturbations the same framework separates what a measurement shows from how it was read. During cohesin recovery the collapse-derived threshold falls in 19 of 20 chromosome arms and the mean time course is reproduced by coverage and distance decay alone, but the response depends on the observable: it survives every change of the exponents used in the collapse, weakens at the finest directly measured susceptibility peak and reverses at the coarsest. A connectivity response reported from one estimator at one resolution is not transferable without the kind of comparison shown here. Part of the measured response can be rebuilt from changes in coverage and distance decay, although those two statistics may themselves reflect changes in chromosome organisation.

Several limitations bound these conclusions. The scaling is effective and tied to a resolution ladder, not an asymptotic universality class. Coverage and *P* (*s*) are summaries of the observed matrix rather than independent molecular mechanisms, so reproducing behaviour from them does not show that chromosome folding is irrelevant. The nulls match heterogeneity only at the native resolution. The effect of coverage alone on the offset is entangled with an estimator bias that depends on *K*, so we interpret the interaction, from which the calibrated component of that bias approximately cancels at matched *K*, and not the single factors. This cancellation assumes that distance decay does not alter the *K*-dependence of the bias, which structureless controls cannot test. The synthetic model reaches the measured interaction only when propensities are spatially correlated, and this was tested at a few conditions rather than fitted. The analysis concerns ensemble-averaged contact matrices and does not speak to single-cell connectivity. Each cell line contributes two libraries, so between-line comparisons are descriptive. The assay comparison and the recovery series each rest on one dataset. Within those bounds, the framework provides a controlled statistical reference for the collective connectivity of a contact map, and a way of asking which part of an observed difference this reference does not reproduce.

## Materials and Methods

### Datasets and processing

All Hi-C and Micro-C datasets were accessed through the 4D Nucleome (4DN) Data Portal. GM12878, IMR90 and K562 (Rao et al.) in situ Hi-C datasets comprised two biological replicates per cell line. The six chr1 windows (Figs. 1–2) use the combined GM12878 in situ Hi-C map (4DNFIYECESRC); the cell-line tiles use the individual replicate libraries . H1-hESC Hi-C and Micro-C datasets were obtained from the Krietenstein et al. [43] study through separate 4DN experiment sets (Hi-C: 4DNES2M5JIGV; Micro-C: 4DNES21D8SP8). These datasets were depth-matched within their respective comparison groups.The RAD21-mAC cohesin-depletion and recovery series was obtained from the 4DN Data Portal (Rao et al., 2017; GSE104334; Erez Lieberman Aiden laboratory, BCM) [16]. The series included a 6-h auxin-depletion condition and subsequent washout/recovery measurements at 20, 40, 60 and 180 min. For each comparison group, contact-pair files were downsampled to the lowest available valid-pair count using sampling fractions calculated from the original library depths. Downsampled contact-pair files were converted into multi-resolution Cooler matrices[46]. Assembly gaps were masked, and unbalanced contact counts were retained for downstream analyses.

### Count model and mean-degree axis

Bond probabilities are *q_ij_* = 1 − *e^−θMij /T^* on raw counts, with *T* normalising depth. Pairs with |*i*−*j*| ≤ 1 were removed once, at 10 kb; *T* was fixed on that map, and coarser rungs were block sums from which only the diagonal blocks were excluded. The control parameter *λ* = (2*/N* ) ∑ *_i<j_ q_ij_* is the exact mean degree. It is a function of *θ/T* alone, so it is unchanged when *T* and *θ* are rescaled together, and it is recomputed on every rung: it is not invariant under decimation at fixed *θ/T* .

Each pair with *M_ij_ >* 0 received an activation threshold θ*_ij_ = −(*T/M_ij_*) ln(1 − *U_ij_*), with *U_ij_* uniform on (0, 1), and bonds were added in increasing order of θ*_ij_, so that every pair is occupied with exactly its probability *q_ij_*(*θ*). Clusters were merged incrementally as in the Newman–Ziff algorithm (39, 40), but with these weighted thresholds in place of a uniform random permutation of bonds (SI Appendix).

### Resolution ladder and windows

Fixed windows of 3184 bins (31.8 Mb at 10 kb) are coarsened by OR-decimation, *q_IJ_* = 1−∏ (1−*q_ij_*), to *N* = 3184, 1592, 796 and 398; the adjacent-bin backbone (|*i* − *j*| ≤ 1) is removed at once,at 10-kb. Raw, unbalanced counts are used throughout. Arm boundaries are taken from the data, not from an annotation, so that the centromere and the pericentromeric heterochromatin are excluded as one unmappable block. For the GM12878 and H1 maps, a bin is low-coverage if its marginal coverage is below 5% of the median over non-empty bins, low-coverage runs of at least 1 Mb that lie less than 2 Mb apart are fused, and the arms are the covered stretches on either side of the largest interior low-coverage zone; in the H1 pair a bin counts as low-coverage if it is low in either map. In the cohesin series one set of arm cuts, set from the union of low-coverage bins over all conditions, is shared by every condition, and arms with fewer than 1200 bins or more than 5% empty bins are dropped. No window therefore spans a centromere. In GM12878 chr1 (Figs. 1–2), three windows per arm start at bin offsets 0, 3184 and 6368 from the start of each arm matrix (p arm 12,384 bins, q arm 10,432 bins); windows on one arm do not overlap, giving six windows. The cell-line tiles (Fig. 2C, D) are 44 copy-number-uniform tiles of 3184 bins, cut from depth-matched chromosome maps that share one bin mask across the six libraries, and selected by a copy-number screen applied before any offset was computed, from a list frozen before any result was read (see “Depth matching and copy number”). The windows of the two-stage test (Fig. S12 and 13A; chr1–3) have widths of 3184 and 4368 bins; windows of one width do not overlap, windows of different widths do, so the six arms, not the 30 windows, are the independent units. The distance windows (Figs. S14 and S15) are 149 windows of 1592 bins (15.9 Mb) that overlap by at most 30 kb. Arm-level analyses (H1 Hi-C/Micro-C, cohesin series, cell-line arms) use whole arms, coarsened by factors up to 8, 16 or 32 depending on arm length (4–6 rungs, coarsest rung at least 300 bins) and cropped to a multiple of the largest factor, so that every rung is an exact block sum. The genomic coordinates of every window and tile are listed in Supplementary Data 1. Grid phase, cropping and commensurability are checked in the SI (SI Appendix, “Grid phase, cropping and commensurability”).

### Susceptibility collapse

On each rung a Newman–Ziff sweep [39] gives, at each value of the control parameter *λ* on a geometric grid, the finite-cluster susceptibility

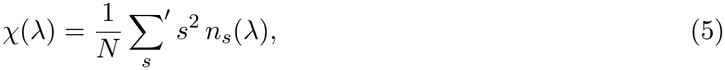

where *n_s_* is the number of clusters of size *s* and the primed sum excludes the largest cluster; *χ* is averaged over realisations (*R* = 1000 per rung, 110 for the cell-line arm battery; 12 independent Monte-Carlo seeds for the GM12878 windows and the cell-line tiles). The exponents *a* = 1*/ν̄* and *b* = *γ/ν̄* and the threshold *λ_c_* are obtained by a free collapse across the ladder. For trial (*λ_c_, a, b*), each rung’s curve is rescaled to *x* = (*λ* − *λ_c_*)*N^a^*, *y* = *χ/N^b^* and interpolated linearly onto 60 common points spanning the overlap of the rescaled *x* ranges; all points in the overlap are used (no fit edge; the dependence on a fit edge is examined in SI Appendix, Fig. S3). The cost is the mean over these points of the variance of *y* across rungs, divided by the mean squared rung-averaged *y*; all points carry equal weight. It is minimised by a grid search (17 × 16 × 17 nodes, six rounds of refinement) followed by a bounded Nelder–Mead polish, with *λ_c_* ∈ [*λ*_min_, 1.4], *a* ∈ [0.03, 0.6] and *b* ∈ [0.02, 0.6]. *λ*_min_ = 0.05 for all the cellines. The offset is *γ/ν̄* − 1*/ν̄* and *γ*_eff_ = (*γ/ν̄*)*/*(1*/ν̄*). No correction-to-scaling term is fitted; corrections to scaling are instead diagnosed from the drift of the exponents as the ladder is moved to larger *N* (SI Appendix, Fig. S5A, B). Uncertainties: for the GM12878 windows and cell-line tiles, the spread over the 12 Monte-Carlo seeds; for arm-level maps, a bootstrap in which the finest map’s counts are Poisson-resampled, the whole ladder is rebuilt and a fresh sweep is run in each replicate (12 replicates for the H1 and cohesin maps at *R* = 1000, 8 for the cell-line arms at *R* = 110). The collapse determines two independent exponents, 1*/ν̄* and *γ/ν̄*. The largest-cluster exponent *θ* (*s*_max_ ∝ *N^θ^*; *θ* = *D_f_ /d* on a lattice) is not independent of them: *χ* ∼ *s*^2^_max_/*N* gives the hyperscaling relation *γ/ν̄* = 2*θ* − 1, so *θ* is reported only as a consistency check (SI Appendix, Table S3). The Binder cumulant of the largest cluster estimates *λ_c_* and 1*/ν̄* again and adds no independent exponent; it was measured on the GM12878 windows but is not reported.

### Controls of known class and calibration

Chung–Lu graphs with expected degree sequence of exponent *g*_0_ [32] are passed through the identical ladder to calibrate the response of the free-fit label to *g* (response slope *s_ĝ_* = 0.38 to 0.56, by ladder shape) and of Δ to *g* (*s*_Δ_ ≈ 3.95).

### Matched nulls (Figs. 1–2)

In the *P* (*s*)-only null, expected counts followed the measured distance decay with uniform coverage. In the coverage × *P* (*s*) null, the expected count on diagonal *d* was *S_d_ κ_i_κ_i_*_+_*_d_/* ∑ *κκ*, where *S_d_* is the total count on that diagonal of the real map and *κ* is the measured coverage profile raised to an exponent *α*; counts were drawn from a Poisson distribution. In the *K*-matched variant, *α* was tuned so that the coverage heterogeneity *K* = ⟨*k*^2^⟩*/*⟨*k*⟩^2^ equalled that of the real map (*α^∗^* = 0.62–0.74 on chr1). The *K*+fill-matched variant additionally retained each pair with probability *t* and drew its count from Poisson(*µ/t*), which set the fraction of non-zero pairs (the fill) to the real value without changing the mean count on any diagonal. In the block-shuffled null, *κ* was permuted in blocks of of *L* bins (*L* = 2 to 2048 on chr1; *L* = 2, 8, 32 and 128 in the cell lines). Injected background added uniform or visibility-weighted counts amounting to a fraction *φ* of the total.

All nulls were matched at the native 10 kb resolution. On chr1, *K* was matched to within 0.001 in both variants; the fill was matched to within 0.1% in the *K*+fill variant and was 3% above the real value in the *K*-only variant; and *P* (*s*) was exact in expectation in the *K*-only variant, whereas in the *K*+fill variant it differed from the real *P* (*s*) by a total-variation distance of 0.007, with no diagonal deviating by more than 13.5% (SI Appendix, Table S13; values for the real maps in Table S3). Because the matching was done at 10 kb, the excess heterogeneity *K* − 1 of the matched nulls after coarse-graining to *N* = 398 was about 21% larger than that of the real map. Since the offset becomes more negative as *K* increases, this makes the real − null difference in the offset conservative. The block-shuffled null at *L* = 32 was not *K*-matched; its excess heterogeneity was 1.2–1.5 times that of the real map, depending on the window. In the cell lines the excess *K* was about 0.01 at *L* = 2 and 0.02–0.04 at *L* = 8. For the cell-line tiles (Fig. 2C, D), the null was run at α = 0.5, 0.7, 0.9 and 1, and its observables were interpolated linearly to the value α*^∗^* at which its mean *K* equalled the real *K* of the tile (SI Appendix). The expected-count matrix *E_ij_ ∝ w_i_w_j_ P* (|*i* − *j*|) is the product of a rank-one coverage term and the distance kernel and is not itself of rank one; we refer to it as the multiplicative coverage-and-distance null.

### Doubly constrained coverage × *P* (*s*) null (Figs. 3–4)

For the comparison of Hi-C with Micro-C and for the cohesin series, the coverage × *P* (*s*) null was constrained by both marginals of the real map rather than by a single moment of its coverage distribution. Expected counts were *W_ij_* = *a_i_a_j_F* (|*i* − *j*|), with the bin factors *a_i_* and the distance kernel *F* fitted by iterative proportional fitting so that the expected strength of every bin, *a_i_* ∑ *_j_ a_j_F* (|*i* − *j*|), equalled the real bin strength, and the expected total on every diagonal, *F* (*d*) ∑ *_i_a_i_a_i_*_+_*_d_*, equalled the real diagonal total. The real number of contacts on each diagonal was then distributed multinomially in proportion to *W_ij_*. *P* (*s*) and the total count *T* were therefore exact in every realisation and bin strengths were matched in expectation, whereas the fill was not constrained and exceeded the real value by a few per cent (e.g. 0.252 against 0.246). Bins without contacts in the real map remained empty, so each null shared the bins, *N* and coarse-graining ladder of its real map. Derived nulls modified the fitted *a_i_* and were resampled in the same way: a dose series, in which log *a_i_* was replaced by its mean plus *κ*(log *a_i_* − ⟨log *a*⟩) with *κ* = 1, 0.8, . . . , 0.2; and block shuffles of *a_i_* in blocks of 1 or 100 bins (10 kb or 1 Mb), which preserve the distribution of *a_i_* but not its arrangement on scales above the block. In the *P* (*s*)-only null, each diagonal total was distributed over the non-empty pairs of that diagonal with Poisson counts, so that *P* (*s*) was exact in expectation only. Two seeds per null were used for the cohesin series and three for the Hi-C/Micro-C comparison, with *R* = 1000 realisations per rung. All null maps and sweeps are seeded and reproduce exactly (SI Appendix).

### Decomposition of 4 − *g* (Fig. 3C)

The departure from mean field, 4 − *g*, was decomposed by successive replacement. All conditions were constructed within distance shells *d* = |*i* − *j*|, so that *P* (*s*) was preserved in each: (i) a shell-mean null, in which the real number of non-zero positions in each shell was placed at random and each weight was redrawn from a Poisson distribution with the shell mean; (ii) a coverage × *P* (*s*) null with expected weights *κ_i_^a^κ_j_^a^* within each shell, with the exponent *a* and a zero-inflation parameter fitted to the real *K* and fill; (iii) a compartment null (+A/B) with expected weights *κ_i_^a^κ_j_^a^*(1+*γs_i_s_j_*), where *s_i_* is the sign of the compartment eigenvector E1 and *a* and *γ* were fitted jointly to the real *K* and to the real checkerboard strength *c*, defined as the median over positions of the ratio of same- to opposite-compartment mean weights in the 1–10 Mb band (*c* = 1 in the absence of compartments); and (iv) the real map. On the arms analysed, the nulls reproduced the real *K* to within 0.2%, the real fill to within 0.9% (slightly below it in every case) and, for (iii), the real *c* to within 0.02, with no calibration parameter at a bound. The terms were defined as kernel = 4 − *g*(shell mean), coverage = *g*(shell mean) − *g*(coverage × *P* (*s*)), compartment-associated = *g*(coverage × *P* (*s*)) − *g*(+A*/*B), and remaining real–null difference = *g*(+A*/*B) − *g*(real), and sum to 4 − *g*(real) by construction. No separate model of loops or domains was constructed, so the last term is a residual that contains whatever the preceding nulls do not capture; it is not attributed to loops or domains specifically.

A control term, *g*(shell mean) − *g*(shell shuffle), in which the shell shuffle preserves the distribution of weights within each shell exactly, measures the contribution of the heavy tail of contact weights and was close to zero (Micro-C − Hi-C: +0.017 ±0.023). The decomposition is reported for the four H1 arms on which no condition of either map had *λ_c_* at the lower bound of the fit (chr2-p, chr9-p, chr10-p and chr15-q), with *R* = 1000 and three seeds per condition. The uncertainty of each term is √2 *σ*(*g*), with *σ*(*g*) pooled over seeds sharing a ladder (0.022 for ladders of factor 16, 0.036 for factor 8). The order of replacement matters because coverage is partly aligned with compartments: the coverage null alone reproduced 67–84% of the real checkerboard, (*c*_cov_ − 1)*/*(*c* − 1), on chr9-p and 31–36% on chr15-q, compared with 2–3% on chr2-p and 11% on chr10-p (ranges over the two protocols). On chr9-p the checkerboard was also weak (*c* = 1.20–1.26) and the fitted *γ* was 0.01–0.02, so the compartment term is not identifiable on that arm. The division between the coverage and compartment terms is therefore specific to this order of replacement, whereas their sum is independent of it. The difference between protocols in the coverage term was of the same sign and similar magnitude on the two arms with little overlap (+0.26 and +0.32) as on the two with substantial overlap (+0.30 and +0.32).

### Estimator bias band

Known-class controls (CBH power-law family, *g* = 3.3, 3.6, 4.5; true offset 0) were passed through the identical collapse pipeline. The band ±0.021 is the largest absolute control offset (0.0178) plus two standard errors (2 × 0.0018); it calibrates the absolute offset of a single fit and is not an equivalence tolerance. The Tier-1 bound (−0.035) is the mean of the *P* (*s*)-only reference minus three of its standard deviations (−0.0045 − 3 × 0.0101), or −bias (−0.021) if that is lower. It is a one-sided detection threshold for a departure from the *P* (*s*)-only reference and is therefore wider than the symmetric band, which calibrates a different quantity. All six real windows (−0.039 to −0.077) pass this bound, but so does the *K*-matched coverage×*P* (*s*) control (−0.051); Tier-1 therefore does not discriminate real maps from coverage-containing nulls, and that comparison rests on the paired, *K*-matched analysis. Paired-difference uncertainty was calibrated on pairs of controls through the same pipeline: the differences were −0.007 ± 0.002 (Δ*g* = 0.3) and up to −0.034 ± 0.003 (Δ*g* = 1.2) even though the true offset is 0 throughout, i.e. the estimator drifts with the class parameter by an amount comparable to the observed real-minus-null shift (−0.0072 ± 0.0035; 90% interval [−0.014, −0.0002]). These paired differences follow the *K*-dependence of the bias described below, and we report the real-minus-null shift as a *K*-matched paired difference.

### Bias curve and the interaction

We extended the known-class controls to *g* = 3.1, 3.3, 3.45, 3.6, 3.8, 4.0, 4.5, 5, 6, 10, 20 and 50 (Chung–Lu, chr1 depth, ladder 398–3184, *R* = 1000 realisations per rung, 10 graphs per class, none pinned), on both the main and the low-*λ* grid. On the main grid the offset is lowest near *K* ≈ 1.7 (−0.015) and rises to +0.045 as *K* → 1; at *K* ≈ 2 it is −0.008. For *g* ≥ 4.5 the offset still changes, from +0.010 to +0.045, while *ĝ* saturates at 3.9 to 4.0; the bias therefore tracks *K* rather than *ĝ* (*SI Appendix*, Table S1).

Interpolated at the measured *K*, the curve reproduces the Erdős–Rényi corner (residual −0.001) and most of the step to the Chung–Lu corner (residual −0.009). Since *I* = (*D*_11_−*D*_01_)−(*D*_10_−*D*_00_) pairs corners of nearly equal *K*, the bias contribution to *I*, *b*(*K*_11_) − *b*(*K*_10_) − *b*(*K*_01_) + *b*(*K*_00_), is below 0.001 in magnitude. Re-sweeping the Erdős–Rényi and Chung–Lu corners on the main grid changes *I* from −0.014 (corners on two grids) to −0.011.

### Factorial design and usable observations

Each tile (3184 bins, copy-number-uniform) is built in four configurations: Erdős–Rényi (00), Chung–Lu (10), *P* (*s*) only (01), and coverage ×*P* (*s*) at matched *K* (11; *α^∗^* interpolated). The interaction is *I* = (11 − 01) − (10 − 00), evaluated within a tile and library. All constructions and the real maps were swept on 50 geometrically spaced values of *λ* from 0.15 to 4.0, the grid used for chr1. All libraries were thinned chromosome by chromosome to the shallowest of the six libraries on that chromosome (4.31 × 10^6^ contacts on chr1; 0.47–4.31 × 10^6^ across chromosomes), so depth is equal across libraries within a chromosome. Of 264 tile–library pairs (3 lines × 2 libraries × 44 tiles), 6 pilot pairs are excluded, leaving 258. A pair is usable if at least 6 of 12 seeds are unpinned for the real map and for both null levels that bracket its *K*, and if the real *K* lies within the range of the null; 234 qualify (GM12878, 42 and 35; IMR90, 43 and 42; K562, 30 and 42). The comparison was repeated with fitting edges at 5, 30 and 50% of *χ*_max_. The interaction keeps its sign at all three edges, on chr1 (−0.016, −0.032 and −0.042) and in all six libraries (−0.008 to −0.023, −0.013 to −0.045 and −0.014 to −0.054), and grows in size with the edge. An earlier sweep from *λ* = 0.03 under-resolved the Erdős–Rényi peak at the 50% edge (offset +0.16, against +0.03 on the present grid) and is not used.

### Synthetic model

Edges are drawn with *q_ij_*= 1 − exp[−*A u_i_u_j_*|*i* − *j*|^−σ^ ]. The amplitude *A* is swept from 0.3 to 5 times the position of the pilot *χ* peak (50 points), and each rung is rescaled to unit mean weighted degree. The curves are collapsed against the exact mean degree, *λ* = (2*/N* ) ∑ *_i<j_ q_ij_*, as for the measured maps, with a fit edge of 5%. The propensities *u* have an exact log-normal marginal (rank transform) and are independent or spatially correlated (Gaussian kernel of 12, 16 or 20 bins plus a white part carrying 25% of the log-variance). Families are compared at equal realised network heterogeneity *K* of the weighted degree at *N* = 3184, not at equal heterogeneity of *u*. Each cell has ten realisations with *R* = 1000; fits at a parameter bound are dropped, cells with fewer than six remaining fits are not used, and 90% intervals are from 500 bootstrap resamples.

### Constrained refit

Each window is refitted with *γ/ν̄* = 1*/ν̄* imposed, with *λ_c_* free. The penalty is *c* = ln *S*_con_−ln *S*_free_ ≥ 0. Chung–Lu controls with *g*_0_ = 3.3, 3.6 and 3.9 (16 each) passed through the identical pipeline give a 99% prediction limit on ln(*c* + *δ*) per *g*_0_; a window is rejected when *c* exceeds the limit. The lower edge of the fit range is set relative to the peak (5%, 30%, 50%) and all three are reported, because the verdict depends on it.

### Sequence-bias control

Per-bin coverage of each depth-matched H1 map is modelled by a negative-binomial regression (log link) on cubic B-spline terms in GC content, mappability (Umap k50) and, for Hi-C only, log(1 + *n*_GATC_), the DpnII site count; Micro-C has no site term. Predictions are out of sample, by leaving out one 1 Mb block at a time, and the fit is summarised by the leave-one-block-out *R*^2^ of log coverage. Each map is modelled with and without the GC term. Three coverage × *P* (*s*) nulls are then built, all with *P* (*s*) exact: the full null, with the real coverage *κ*; the sequence-predicted null, with *κ* replaced by the model’s prediction; and the residual null, with the real *κ* divided by the prediction. The sequence-predicted and residual nulls are run unmatched and *K*-matched, in which log coverage is rescaled so that the coefficient of variation of the expected bin strength equals the real map’s. The statistic is the protocol gap *O* = *g*(Hi-C null) − *g*(Micro-C null), the difference in the effective label between the two protocols reproduced by a null built from each map’s coverage.

*O* is a difference in *g* between protocols, not the collapse offset *γ/ν̄* − 1*/ν̄*. The retention of a null is *ρ* = *O*_null_*/O*_full_ per arm; the pooled value is the ratio of the arm means, ⟨*O*_null_⟩*/*⟨*O*_full_⟩. The sequence-predicted null counts as reproducing the gap when *ρ* ≥ 0.5, and the residual null counts as retaining it when *ρ* ≥ 0.5; these are separate tests, and neither verdict is given unless the pooled *O*_full_ is positive at *t* ≥ 2. Five arms (chr2-p, chr9-p, chr10-p, chr15-q, chr16-p), three seeds per null, *R* = 1000.

### 0.1 Depth matching and copy number

The sensitivity of the GM12878 windows to sequencing depth was assessed by binomial thinning of every count, *m_ij_* → Binomial(*m_ij_, p*), which is exact for Poisson-distributed counts, at *p* = 1, 2*^−^*^1^, 2*^−^*^2^, 2*^−^*^4^, 2*^−^*^6^, 2*^−^*^8^ and 2*^−^*^9^ on the six chr1 windows. Each level *p <* 1 comprised 6 independent thinnings with 2 Monte-Carlo seeds each, and the unthinned map 12 Monte-Carlo seeds, giving 12 sweeps per level (*R* = 1000 realisations per rung). Maps that are compared with one another were brought to equal depth by thinning the deeper map binomially to the depth of the shallower one before analysis. For the H1 Hi-C and Micro-C maps this was done per arm, on the bins covered in both maps, with total counts *T* equal to within 0.012% and identical coarse-graining ladders. For the cohesin series it was done per arm, to the shallowest of the five conditions, on arm boundaries common to all conditions. For the cell lines it was done per chromosome, to the total contact count of the shallowest of the six libraries (GM12878 B1 and B3, IMR90 B1 and B2, K562 B1 and B2), which ranged from 4.7 × 10^5^ (chr21) to 4.3 × 10^6^ (chr1) contacts; each count was replaced by Binomial(*m, T*_target_*/T*_lib_) with a fixed seed per library, and the shallowest library was left unchanged. A common bin mask was then applied, removing from all six libraries any bin without contacts in at least one of them, so that all libraries share the same set of bins.

Copy-number variation was addressed by restricting the analyses to regions of uniform copy number rather than by correcting for it. The cell-line tiles and the 30 windows used for the distance controls were selected by a copy-number screen applied before any offset was computed. Log_2_ coverage ratios were computed in 1 Mb blocks (test library K562 B1, baseline IMR90 B1, reference GM12878 B3), and a copy-number step was called where the ratio changed by more than the largest step observed in the baseline on the same chromosome, with a minimum of 0.25 and at least 3 Mb on each side; 44 of 65 candidate tiles were classified as uniform. The full set of 149 distance windows and the arm-level comparison of the three cell lines (Fig. S13C) were not restricted in this way. In the arm-level comparison, four of the 32 K562 arm libraries (all from replicate B1), and none in GM12878 or IMR90, on the 16 arms compared, had *λ_c_* at the lower bound of the fit and were excluded;

### Cohesin analysis

Changes in *λ_c_* and *g* are computed relative to the 20-minute map, per arm. Bootstrap noise is the ±2 s.e. band. Coverage adjusted for measured sequence covariates is obtained by regressing per-bin coverage on mappability, GC content and site density; *R*^2^ is the share explained. Spearman correlations of coverage change with compartment E1, insulation and distance to TAD boundary are compared with a circular-shift null.

### Data and code availability

All Hi-C datasets analysed in this study are publicly available and were obtained and preprocessed as described in the Dataset and Preprocessing section. The percolation analysis code, together with the associated scripts and parameters required to reproduce the analyses, will be made publicly available through the Arnab Bhattacherjee Lab GitHub repository.

## Acknowledgement

We gratefully acknowledge the financial support from DST India (CRG/2023/000636), DBT India (BT/PR46247/BID/7/1015/2023), DBT CoE research grant and JNU ANRF PAIR grant (ANRF/PAIR/2025/000029/PAIR-A). D.H. gratefully acknowledges the support from Deutsche Forschungsgemeinschaft (DFG, German Research Foundation) under Germany’s Excellence Strategy EXC 2181/1 - 390900948 (the Heidelberg STRUCTURES Excellence Cluster). The authors acknowledge the generous computational resources provided at the Param Rudra NSM facility hosted by the Inter-University Accelerator Centre (IUAC), New Delhi. All scientific content, analyses, and interpretations were developed solely by the authors.

