## Supplementary File for "Spatial organisation of contact heterogeneity shapes collective scaling in chromosome contact networks"

[1]School of Computational and Integrative Sciences, Jawaharlal Nehru University, New Delhi 110067, India
[2]Institute for Theoretical Physics, Heidelberg University, Heidelberg 69120, Germany
[*]Corresponding author: arnab@jnu.ac.in


### Percolation framework and estimators

**Graph ensemble.** For a map with $N$ loci, locus pair $(i, j)$ with $|i-j| \geq 2$ is joined with probability

$$q_{ij} = 1 - e^{-\theta M_{ij}/T}, \qquad \lambda = \frac{2}{N} \sum_{i<j} q_{ij}, \tag{S1}$$

where $T$ normalises depth and $\theta$ sets the control parameter. The adjacent-bin backbone $|i-j| = 1$ are removed once,at 10kb,and T is fixed on that map. The mean degree $\lambda$ depends on $\theta/T$ only and is recomputed on every rung.

**Resolution ladder.** Windows of 31.8 Mb are coarsened by OR-decimation to $N = 3184$, 1592, 796 and 398 loci. Blocks $I, J$ of fine bins are joined with probability

$$q_{IJ}^{(2)} = 1 - \prod_{i \in I,\, j \in J} (1 - q_{ij}), \tag{S2}$$

at the same $\theta$ and $T$, which is exact for independent fine-scale bonds.

Coarser rungs are block sums of the backbone-free 10 kb map from which only the diagonal blocks ($I = J$) are excluded. Adjacent blocks ($|I - J| = 1$) are retained, because after the 10 kb backbone is removed they still contain contacts with $|i - j| \geq 2$.

**Susceptibility and collapse.** Each pair with $M_{ij} > 0$ receives an activation threshold

$$\theta_{ij}^{*} = -\frac{T}{M_{ij}} \ln(1 - U_{ij}),$$

where $U_{ij}$ is drawn uniformly from $(0, 1)$. Bonds are added in increasing order of $\theta_{ij}^{*}$, ensuring that each pair is occupied with exactly its prescribed probability $q_{ij}(\theta)$. Clusters are merged incrementally, following the Newman–Ziff algorithm [1, 2], but using these weighted thresholds instead of a uniform random permutation of bonds. Stored curves for one chr1 window and one cell-line tile agree with those obtained from independent Bernoulli draws of every bond at fixed $\lambda$. Each rung is swept over $R$ independent realisations ($R = 1000$, unless otherwise stated; 12 Monte Carlo seeds per map for the GM12878 windows).

$$\chi(\lambda) = \frac{1}{N} \sum_{s}{}^{'} s^2 \, n_s(\lambda), \tag{S3}$$

with $n_s$ the number of clusters of size $s$ and the primed sum excluding the largest cluster; $\chi$ is averaged over the $R$ realisations. Across the ladder the curves are collapsed onto one function,

$$\chi(\lambda, N) = N^b \, \Phi[(\lambda - \lambda_c)N^a], \qquad a = 1/\bar{\nu}, \; b = \gamma/\bar{\nu}, \tag{S4}$$

with $a$, $b$ and $\lambda_c$ free (free collapse).

The collapse minimises a scale-invariant residual. For a trial $(\lambda_c, a, b)$, each rung's curve is rescaled as

$$x = (\lambda - \lambda_c)N^a, \qquad y = \frac{\chi}{N^b}. \tag{S5}$$

The rescaled curves are interpolated linearly onto 60 evenly spaced points $x_j$ spanning the interval common to all rungs, from the largest of the rungs' smallest $x$ to the smallest of their largest $x$. The collapse residual is

$$S = \frac{\dfrac{1}{60}\displaystyle\sum_{j=1}^{60} \mathrm{Var}_N[y_N(x_j)]}{\dfrac{1}{60}\displaystyle\sum_{j=1}^{60} \left(\dfrac{1}{n}\sum_N y_N(x_j)\right)^2}, \qquad \mathrm{Var}_N[y_N(x_j)] = \frac{1}{n}\sum_N \left[ y_N(x_j) - \frac{1}{n}\sum_{N'} y_{N'}(x_j) \right]^2, \tag{S6}$$

where $n$ is the number of rungs and $y_N(x_j)$ is the interpolated value of rung $N$ at $x_j$. All common points carry equal weight, and $S$ is unchanged when $\chi$ is multiplied by a constant.

$S$ is minimised by a grid search ($17 \times 16 \times 17$ nodes in $\lambda_c$, $a$ and $b$; six rounds, each re-centring the grid on the best node and narrowing it to one grid step on either side), followed by a bounded Nelder–Mead polish, within

$$\lambda_c \in [\lambda_{\min}, 1.4], \qquad a \in [0.03, 0.6], \qquad b \in [0.02, 0.6]. \tag{S7}$$

The lower bound $\lambda_{\min}$ is 0.05 for all the maps and controls (Table. S11). Fits reaching a parameter bound are flagged.

Uncertainties are the spread over Monte Carlo seeds for the GM12878 windows and the cell-line tiles, and a Poisson bootstrap of the finest map's counts, with the whole ladder rebuilt, for arm-level maps. No correction-to-scaling term is fitted. The threshold is read from the global collapse, not from a separate fit to the peak position $\lambda_{\mathrm{peak}}(N)$.

**Derived quantities.** The offset, the level and the exponent ratio are

$$D = b - a, \qquad m = \tfrac{1}{2}(a + b), \qquad \gamma_{\mathrm{eff}} = \frac{b}{a}. \tag{S8}$$

For percolation on uncorrelated networks with degree exponent $g$ in the range $3 < g < 4$, $\beta/\bar{\nu} = 1/(g - 1)$ and, because the tree-level susceptibility has a simple pole whenever the second moment is finite [3],

$$\gamma = 1, \qquad a = b = \frac{g - 3}{g - 1}, \qquad D = 0, \tag{S9}$$

as at mean field, where $a = b = 1/3$ [4, 5]. The offset $D$ therefore tests whether the two fitted exponents agree. It does not test whether a map belongs to the family, and it is an estimator-defined coordinate on this ladder, not an asymptotic exponent. The effective label $\hat{g}$ is the degree exponent that Chung–Lu controls of known $g$ would need for the free fit to return the measured exponents, read from the response curves of the same ladder (section “Calibration on controls of known class”) .The raw label is $\hat{g} = (3 - a)/(1 - a)$, the inverse of $a = (g - 3)/(g - 1)$, with $a = 1/\bar{\nu}$

from the free fit. In the constrained refit, $a = b = \epsilon$ and $\hat{g} = (3 - \epsilon)/(1 - \epsilon)$.The calibrated value (Table. S12) is obtained by reading $\hat{g}$ back through the response curve of the Chung–Lu controls on the same ladder; outside the controls’ range, it is censored ($> 4.2$ or $< 3.1$). Its response slope to the true $g$ is $s_{\hat{g}} = 0.38$ to $0.56$, depending on ladder shape. $\Delta$ (below) responds to $g$ with slope $s_\Delta \approx 3.95$.

### Calibration on controls of known class

Chung–Lu graphs with expected-degree sequence of exponent $g_0$ [6] are passed through the identical ladder and estimator. Table S3 places the measured effective exponent ratio next to the catalogued classes.

Three observations limit what the fitted exponents can be used for.

First, the Fisher exponent $\tau$ of the cluster-size distribution is overestimated at every $g_0$ at these system sizes, by $+0.11$ to $+0.40$, and most strongly far from mean field (Fig. S1A). The largest-cluster exponent $\theta$ ($s_{\max} \propto N^\theta$, which is $D_f/d$ on a lattice) is nearly unbiased for $3.3 \leq g_0 \leq 3.9$ and overshoots at mean field (Fig. S1B). Neither is used as a class indicator here.

$\tau$ is the maximum-likelihood power-law exponent of $n_s$ over $2 \leq s \leq 43$. $\theta$ is the slope of $\ln\langle s_{\max}\rangle$ against $\ln N$ over the three largest rungs ($N = 796, 1592, 3184$). Both are evaluated at a single $\lambda$ common to all seeds of a given $g_0$: the median collapse $\lambda_c$ across seeds. This keeps the $\lambda_c$ scatter of the collapse out of their noise; at a seed’s own $\lambda_c$, $D_f/d$ varies by 0.24 between two seeds.

The estimator was calibrated on synthetic Chung–Lu networks of known exponent, $g_{\text{true}} = 3.0$, 3.3, 3.6, 3.9 and 4.2, on the same four sizes as the windows ($N = 398$, 796, 1592 and 3184). At each size an independent network was built with expected-degree weights $\kappa_i = (N/i)^{1/(g_{\text{true}}-1)}$, normalised to unit mean; the rungs are therefore separate networks of the same class, not coarse-grainings of one network. Each of the $R = 1000$ realisations per rung draws a new edge set from these weights, and $\chi$ was swept on 50 geometrically spaced values of $\lambda$ from 0.15 to 6 times $\langle\kappa\rangle^2/\langle\kappa^2\rangle$. For each $g_{\text{true}}$, five independent seeds were run and collapsed with the same polished estimator as the real maps (grid search followed by Nelder–Mead); the recovered $g$ is the mean over seeds and its uncertainty the standard deviation across the five seeds.

Second, the $g$ recovered from the $\chi$ collapse is compressed and saturates below 4 (Fig. S1C and Fig. S2). On the 19 arm ladders (six rungs, finest rung $N = 3872$ to 14368), the slope of recovered against true $g$ over $3.3 \leq g_0 \leq 3.9$ is 0.43 (median; range 0.38–0.51 across ladders; Fig. S2A). On the four-rung window ladder of the main text ($N = 398$ to 3184), it is 0.48 (Fig. S2B), while on the 3184- and 4368-bin windows of the two-stage test it is 0.56. Shorter ladders read higher: by up to 0.20 at true $g_0 = 3.1$ (3.47 at $N = 3872$ against 3.27 at $N = 14368$), and by approximately 0.1 at $g_0 = 4.2$, where the arm ladders return values between 3.78 and 3.88 (Fig. S2C). The response slope of the free-fit label to the true $g$ therefore lies between 0.38 and 0.56, depending on ladder shape. Values of $\hat{g}$ above 4 reflect estimator compression and noise, and inverting the compression would amplify every error. We therefore do not use the absolute value of $\hat{g}$ to assign a class or compare with theory; it serves only as an ordering coordinate for maps analysed using the identical ladder and estimator.

Third, the offset returned by a control depends on the analysis settings, so no single number defines zero. The estimator-bias band is defined from controls whose exact offset is zero: it is the largest absolute offset among these controls plus 2 s.e., giving $\pm 0.021$. This band applies only to this control set and setting; it does not apply to the extended Chung–Lu and Erdős–Rényi calibration below, whose absolute offsets range from $-0.018$ to $+0.048$ (Table S1). These controls are CBH count maps of known class at $g_0 = 3.3$, 3.6, and 4.5: synthetic maps with no spatial structure and expected weights $\kappa_i = (N/i)^{1/(g_0-1)}$, placed at random positions. Their $N$ and number of off-band reads are copied from window $p_{w3184}$, so that read density, and therefore fill, matches that of a real window to within sampling variation. An independent map is drawn at each rung ($N = 398$, 796, 1592, and 3184; the maps are not block-summed), with six maps per $g_0$, each swept once ($R = 1000$) on the low-$\lambda$ grid of Fig. 2 and collapsed using the main-text fit. The resulting bias band applies only to this ladder, grid, and fit; it is not transferred to the 1592-bin ladder or to other fit edges. At other fit edges, the reference is a second control set: the Chung–Lu controls used in the constrained refit (16 per $g_0 = 3.3$, 3.6, and 3.9, on the ladders of the two-stage test). These controls return offsets between $-0.04$ and $-0.10$, although the constraint $a = b$ holds exactly for them (Fig. S3B). A real window is therefore never compared with zero or with a control analysed using a different fit window. Instead, real maps are compared with controls at the window's constrained $\hat{g}$, with the control offset interpolated linearly in $g$ between $g_0 = 3.3$, 3.6, and 3.9, and held at the corresponding endpoint value outside this range. This comparison is reported in the lower group of Fig. 2D.

### Estimator bias as a function of network heterogeneity

To calibrate the bias that enters the factorial design, we extended the known-class Chung–Lu controls (true offset 0) to $g = 3.1$–$50$ at chr1 depth, on the ladder 398–3184 ($R = 1000$, ten realisations per class, none pinned), on both the main and the low-$\lambda$ grid (Table S1). The bias is strongly curved but is not a function of the fitted exponent: for $g \geq 4.5$, $\hat{g}$ saturates at 3.9–4.0 while the offset continues to rise from $+0.010$ to $+0.045$. It is a single function of the network heterogeneity $K$ at $N = 3184$, approaching $+0.045$ to $+0.048$ as $K \to 1$. Interpolated at the measured $K$, this curve reproduces the two factorial corners without distance decay (Erdős–Rényi residual $-0.001$, Chung–Lu $-0.009$). Because the interaction $I = (D_{11} - D_{01}) - (D_{10} - D_{00})$ pairs corners of equal $K$, the bias contribution $b(K_{11}) - b(K_{10}) - b(K_{01}) + b(K_{00})$ is $+0.0003$ when all four corners share one grid. With the corners re-swept on the main grid, $I = -0.011$ (90% CI $-0.019$ to $-0.002$; 5/6 windows negative), compared with $-0.014$ when two grids were used. The cancellation assumes that distance decay does not change the $K$-dependence of the bias.

**Table S1: Estimator bias on known-class controls (true offset $0$).** Chung–Lu, chr1 depth, ladder 398–3184, $R = 1000$, ten realisations per class, none pinned; mean $\pm$ s.e.$K$ is that of the control graph at $N = 3184$; values marked $\approx$ are calculated from the weights $\kappa_i = (N/i)^{1/(g-1)}$. $\hat{g}$ is not listed for $g = 20$ and 50.

| $g$ | $K$ ($N = 3184$) | $\hat{g}$, main grid | $\hat{g}$, low grid | Offset, main grid | Offset, low grid |
|---:|:---:|:---:|:---:|:---:|:---:|
| 3.1 | $\approx 1.99$ | $3.288 \pm 0.008$ | $3.303 \pm 0.009$ | $-0.0076 \pm 0.0010$ | $-0.0129 \pm 0.0012$ |
| 3.3 | $\approx 1.68$ | $3.477 \pm 0.011$ | $3.481 \pm 0.011$ | $-0.0152 \pm 0.0015$ | $-0.0179 \pm 0.0012$ |
| 3.45 | $\approx 1.54$ | $3.569 \pm 0.011$ | $3.566 \pm 0.012$ | $-0.0120 \pm 0.0012$ | $-0.0137 \pm 0.0012$ |
| 3.6 | $\approx 1.43$ | $3.668 \pm 0.015$ | $3.672 \pm 0.016$ | $-0.0097 \pm 0.0010$ | $-0.0114 \pm 0.0009$ |
| 3.8 | 1.334 | $3.753 \pm 0.011$ | $3.735 \pm 0.014$ | $-0.0057 \pm 0.0013$ | $-0.0054 \pm 0.0017$ |
| 4.0 | 1.267 | $3.838 \pm 0.017$ | $3.807 \pm 0.015$ | $-0.0004 \pm 0.0017$ | $+0.0022 \pm 0.0012$ |
| 4.5 | 1.166 | $3.933 \pm 0.013$ | $3.892 \pm 0.013$ | $+0.0104 \pm 0.0009$ | $+0.0138 \pm 0.0010$ |
| 5 | 1.114 | $3.924 \pm 0.014$ | $3.891 \pm 0.016$ | $+0.0261 \pm 0.0018$ | $+0.0287 \pm 0.0020$ |
| 6 | 1.063 | $3.999 \pm 0.007$ | $3.888 \pm 0.007$ | $+0.0296 \pm 0.0016$ | $+0.0385 \pm 0.0019$ |
| 10 | 1.016 | $3.965 \pm 0.012$ | $3.961 \pm 0.016$ | $+0.0448 \pm 0.0015$ | $+0.0422 \pm 0.0014$ |
| 20 | 1.0034 | – | – | $+0.0452 \pm 0.0014$ | $+0.0483 \pm 0.0025$ |
| 50 | 1.0008 | – | – | $+0.0446 \pm 0.0010$ | $+0.0470 \pm 0.0019$ |

**Table S2: Control ensembles and analysis settings.** The absolute offset returned by a control of known class depends on the setting, so each comparison in the paper uses controls analysed in the same setting.

| Ensemble | Classes | Ladder, grid, fit | Control offsets | Used for |
| --- | --- | --- | --- | --- |
| CBH count maps | $g_0 = 3.3, 3.6, 4.5$; six maps each | 398–3184; low-$\lambda$ grid; main fit | near 0 | Bias band $\pm 0.021$ (Fig. 2B) |
| Chung–Lu, refit | $g_0 = 3.3, 3.6, 3.9$; 16 each | two-stage-test ladders; fit edges 5, 30, 50% | $-0.04$ to $-0.10$ | Constrained refit; Fig. 2D lower group |
| Chung–Lu, extended | $g = 3.1$–$50$; ten each | 398–3184; main and low-$\lambda$ grids; main fit | $-0.018$ to $+0.048$ | $K$-dependence of bias; factorial interaction |

**Table S3: Measured effective exponents against catalogued classes.** $\gamma_{\mathrm{eff}} = (\gamma/\bar{\nu})/(1/\bar{\nu})$, which equals $\gamma$. $\theta = 1 - \beta/\bar{\nu}$ is the largest-cluster scaling exponent ($s_{\max} \propto N^{\theta}$). For lattices, it equals $D_f/d$; on the $3 < g < 4$ network branch, $\theta = (g-2)/(g-1)$. An embedding dimension is not defined for Hi-C contact networks, so $\theta_{\mathrm{Hi-C}}$ is reported directly; its mean is 0.66. It is not converted to a degree exponent, because $2\theta - 1 \approx 0.31$ does not match the fitted $\gamma/\bar{\nu}$ of 0.19 on this ladder. The fifth row gives the values returned by the same estimators for Chung-Lu controls of known $g$ on the window ladder Fig. S1. The collapse underestimates $\gamma_{\mathrm{eff}}$ (whose exact value is 1), so measured $\gamma_{\mathrm{eff}}$ should be compared with that row rather than with the exact value, whereas $\theta$ is recovered with little bias. Hi-C values correspond to six GM12878 chr1 windows (3184 bins, four rungs), with 12 Monte Carlo seeds per window.

| **Class** | $\boldsymbol{\gamma_{\mathrm{eff}} = \gamma}$ | $\boldsymbol{D_f/d}$ **or** $\boldsymbol{\theta}$ |
| --- | --- | --- |
| 2D percolation | 2.39 | 0.95 |
| 3D percolation | 1.79 | 0.84 |
| Network, mean field ($g \geq 4$) | 1 | 0.67 |
| Network, $3 < g < 4$ | 1 | 0.50–0.67 |
| Network controls as read by our estimators ($g = 3.3/3.6/3.9$) | 0.74/0.83/0.89 | 0.54/0.61/0.67 |
| Hi-C windows, GM12878 chr1 (six windows) | 0.52–0.88 (mean 0.74) | $\theta_{\mathrm{Hi-C}} = 0.59$–$0.69$ (mean 0.66) |

### Constrained refit

To ask whether the exponents leave the uncorrelated-network family without relying on the free-fit offset, each window is refitted with $a = b$ imposed and $\lambda_c$ free. With $S$ the scale-invariant residual of the collapse, the cost of the constraint is

$$c = \ln S_{\mathrm{con}} - \ln S_{\mathrm{free}} \ \geq 0. \tag{S10}$$

The controls (16 per $g_0$) passed through the identical pipeline define a one-sided 99% prediction limit on $\ln(c + \delta)$ for each $g_0$, where $\delta = 10^{-4}$ is a small constant added to keep the logarithm finite when the constrained and free fits coincide ($c = 0$). Let $m$ and $s$ denote the mean and standard deviation, respectively, of $\ln(c + \delta)$ across the $n = 16$ controls. The corresponding upper prediction limit on $c$ is

$$c_{\mathrm{lim}} = \exp\left[ m + t_{0.99,n-1} s \sqrt{1 + \frac{1}{n}} \right] - \delta.$$

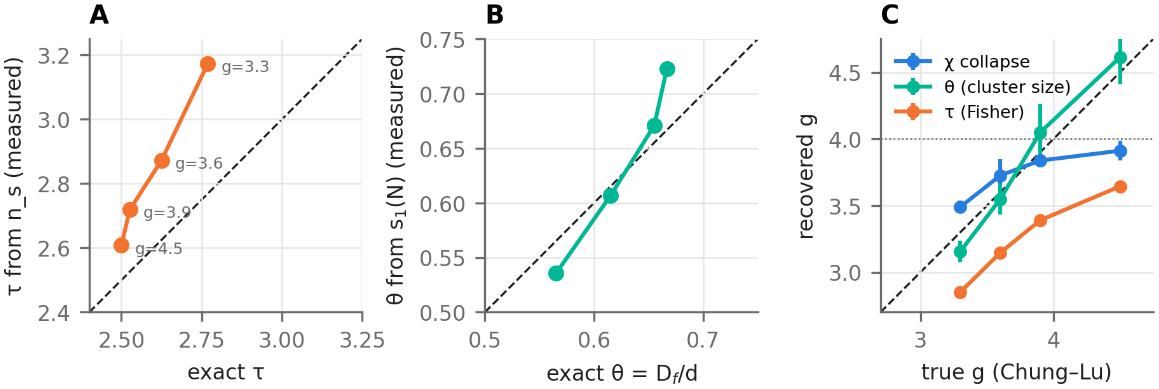


**Figure S1: The Fisher exponent is biased at these system sizes.** (**A**) $\tau$ from the cluster-size distribution plotted against its exact value for Chung–Lu controls of known $g$. It is overestimated at every $g$ (by 0.11–0.40), with the largest bias far from the mean-field regime. (**B**) Largest-cluster exponent $\theta$ ($s_{\max} \propto N^{\theta}$; $D_f/d$ on a lattice) plotted against its exact value. It is nearly unbiased for $3.3 \leq g \leq 3.9$ and overshoots in the mean-field regime. (**C**) $g$ recovered by each route plotted against the true $g$ (mean ± s.d., three seeds). Using the exact relation $g = (2\tau - 3)/(\tau - 2)$, the biased $\tau$ places the inferred $g$ between 0.45 and 0.85 below its true value, with the largest deviation in the mean-field regime. The estimate from $\theta$, using $g = (2 - \theta)/(1 - \theta)$, lies closest to the identity, whereas the $\chi$-collapse estimate is compressed and saturates below 4 (dotted line). Dashed lines indicate the identity. Controls use the window ladder $N = 398$–$3184$, with $R = 300$ realisations per rung. $\tau$ is fitted by maximum likelihood over $2 \leq s \leq 43$, and $\theta$ over the three largest rungs; both are evaluated at the median collapse $\lambda_c$ across seeds.

A window is rejected when its $c$ exceeds the prediction limit for the control $g_0$ nearest to its constrained $\hat{g}$.

For the 30 GM12878 windows on chr1 to chr3, the constrained fit is rejected in 29, 6, and 0 windows at the 5%, 30%, and 50% edges, respectively (Fig. S3A). The rejected sets are nested: all six windows rejected at 30% are among the 29 rejected at 5%. The cost $c$ of the real windows changes by less than a factor of two across the edges (medians of 0.99, 1.64, and 1.29), whereas the 99% prediction limit from the controls widens by a factor of three to five (from 0.55–0.75 at 5% to 2.1–3.3 at 50%). Thus, the rejection verdict is driven primarily by the fit window rather than by changes in the data. We therefore make no claim that the real maps lie outside this family. The free fit never reaches the $\lambda_c$ bound (0 of 30 real windows and 0 of 48 controls at every edge). The constrained fit reaches the bound in 3, 4, and 4 of the 30 real windows at the three edges, respectively, and in none of the controls; across the real windows, the constrained $\hat{g}$ spans 3.25–3.86. The relative offset is more stable: the magnitude of the free-fit offset for real windows exceeds that of Chung–Lu controls at matched constrained $\hat{g}$ by 0.030, 0.027, and 0.035 at the three edges, respectively, and is more negative in all 30 windows at every edge (Fig. S3C). This excess is approximately ten times the scatter of the controls at fixed $g_0$ (s.d. 0.003–0.004), but is comparable to the change in the control offset across the calibrated range (0.03 between $g_0 = 3.3$ and 3.9). It therefore depends on matching in $\hat{g}$. The windows are also not independent, because they have overlapping widths and are drawn from six arms.

### Closed-form threshold

**Derivation.** Let $\kappa_i = \sum_{j,\,|i-j|\geq 2} M_{ij}$ be the coverage of locus $i$ with the backbone excluded, $\langle\kappa\rangle = N^{-1}\sum_i \kappa_i$, and let $\rho(M)$ be the largest eigenvalue of the symmetric matrix $M$ with $|i-j| \geq 2$.

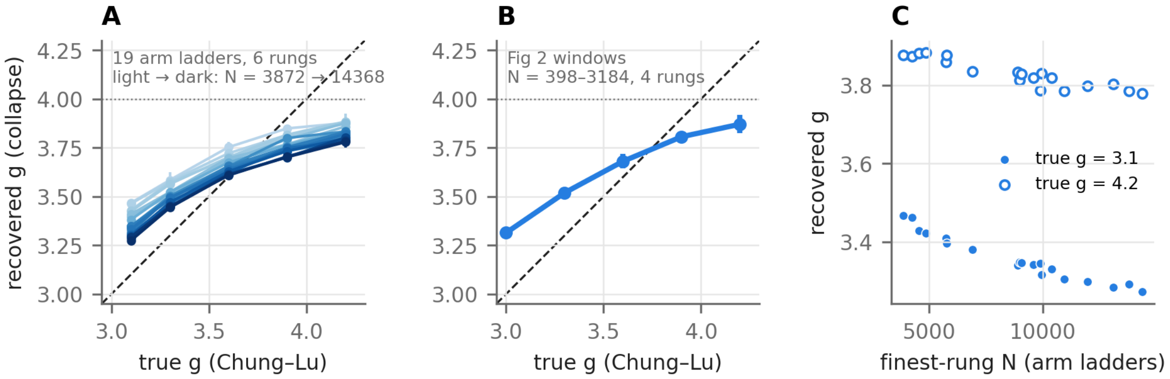


**Figure S2: Recovered $g$ against true $g$ for power-law and window-ladder controls.** (**A**) Recovered $g$ against true $g$ for power-law Chung–Lu controls on the 19 arm ladders (six rungs). Shade: finest-rung $N$, light (3872) to dark (14368). Slope 0.43 over $g = 3.3$–$3.9$. (**B**) The same for the window ladder of Fig. 2 of the main text ($N = 398$–$3184$, four rungs). Slope 0.48. (**C**) Recovered $g$ at true $g = 3.1$ (filled) and 4.2 (open) against finest-rung $N$. Shorter ladders read higher, by up to 0.2. Dashed: identity; dotted: $g = 4$.

For $\theta M_{ij}/T \ll 1$, $q_{ij} \simeq (\theta/T)M_{ij}$ and, to first order, $\lambda \simeq (\theta/T)\langle\kappa\rangle$. In the branching approximation for percolation with independent bonds of probabilities $q_{ij}$, a giant component appears when the leading eigenvalue of $Q = (q_{ij})$ reaches 1 [7], that is $(\theta_c/T)\rho(M) \simeq 1$, so that

$$\lambda_c \simeq \frac{\langle\kappa\rangle}{\rho(M)}. \tag{S11}$$

Two properties help the interpretation. Because $M$ is symmetric and nonnegative, $\rho(M) \geq \mathbf{1}^\top M \mathbf{1}/N = \langle\kappa\rangle$, so the prediction cannot exceed 1. For a rank-one matrix $M_{ij} = \kappa_i\kappa_j/\sum_k \kappa_k$, $\rho(M) = \sum\kappa^2/\sum\kappa$ and Eq. S11 reduces to the degree-only estimate $\langle\kappa\rangle^2/\langle\kappa^2\rangle$.

**Assumptions.** (i) Linearisation: saturation of $q_{ij}$ at large $M_{ij}$, mostly near the diagonal, lowers the true bond probability; the exact version solves $\rho(Q(\theta)) = 1$ for $\theta$ and evaluates $\lambda(\theta)$. (ii) Locally tree-like structure: short loops produced by the distance kernel reduce connectivity relative to the branching estimate. (iii) The leading eigenvector is not localised on a few loci. Localisation is measured by $N \cdot \mathrm{IPR}$ with $\mathrm{IPR} = \sum_i v_i^4$ for the unit-normalised leading eigenvector $v$; we call a map localised when $N \cdot \mathrm{IPR} > 10$.

**Benchmark.** Table S4 reports the comparison with the collapse threshold, with no fitted parameter, on the finest rung of each map (full arm at 10 kb). Across all 163 maps the median predicted-to-observed ratio is 1.01, and the least-squares fit of measured on predicted $\lambda_c$, with intercept, has slope 1.29 (intercept $-0.28$). The leading eigenvector is localised in 26 maps, all from the cell lines; the cutoff was chosen after inspecting those maps. In the other 137 maps the identity-line $R^2$ is 0.82, against 0.36 for the cell-line maps alone. In the H1 maps the closed form overestimates the threshold by a median of about 10% when the 7 maps whose $\lambda_c$ sits at the fit floor (a lower bound) are excluded ($n = 15$, 13 localised), and by 59% when they are included. The six chr1 windows give a median ratio of 1.14, with over-prediction confined to the cell lines and the short windows (Fig. S4A,C). The degree-only estimate ranks the maps nearly as well (Spearman $\rho = 0.94$) but accounts for only 18% of the variance about the identity line (Fig. S4B). The 100 time-series maps are 20 arms at five conditions and the observations within a set are not independent; agreement across arms does not establish tracking within arms.

**Robustness.** The maps are not independent: 100 of the 163 are 20 cohesin-series arms under five conditions. We therefore resampled whole chromosome arms (23 arms, 2000 cluster-bootstrap

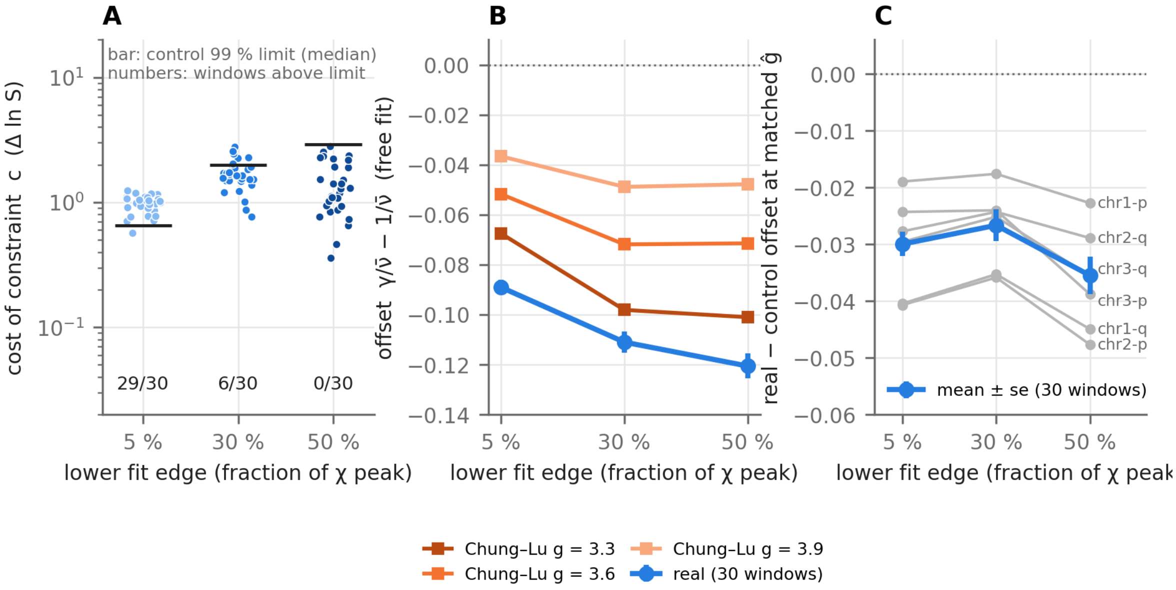


**Figure S3: The refit depends on the fit window; the relative offset does not.** (**A**) Cost of the constraint $c$ for the 30 GM12878 windows (chr1 to chr3) at three lower fit edges. Bars: median 99% limit from Chung–Lu controls matched in $g$; numbers: windows above the limit (29, 6, 0). The real $c$ changes little; the limit widens. (**B**) Free-fit offset of the real windows (mean ± s.e.) and of Chung–Lu controls of known $g$ (16 each). The constraint holds exactly for the controls, yet they read $-0.04$ to $-0.10$, shifting with the window. (**C**) Real offset minus control offset at the window's constrained $g$: $-0.030$, $-0.027$, $-0.035$ at the three edges. Grey: arm means; blue: mean ± s.e. Negative in 30 of 30 windows at every edge.

replicates). The resulting 95% confidence intervals were 0.74–0.83 for the identity-line $R^2$ (0.785) and 1.05–1.59 for the least-squares slope (1.29). Leave-one-arm-out analysis gave $R^2$ values between 0.78 and 0.80. As predictor-free baselines, a single constant gives $R^2 = 0$ by construction, whereas predicting each map from the mean $\lambda_c$ of its dataset gives $R^2 = 0.58$; thus, the closed form carries information beyond the dataset means.

Within the cohesin series, after subtracting each arm's mean from both measured and predicted $\lambda_c$, the two remain correlated ($r = 0.87$, Spearman $\rho = 0.85$; identity-line $R^2 = 0.68$, slope 1.45). Without the 6-h auxin maps, which come from a separate and deeper library, the within-arm correlation is $r = 0.72$ (identity-line $R^2 = 0.49$) and the pooled identity-line $R^2$ is 0.765 ($n = 143$). For changes relative to the 20-min map, the correlations across arms are $r = 0.57$, 0.87 and 0.50 at 40, 60 and 180 min, respectively. The predicted change has the same sign as the measured change in 95%, 90% and 80% of arms, respectively. However, the predicted mean changes are smaller than the measured changes ($-0.004$, $-0.006$ and $-0.003$, compared with $-0.007$, $-0.014$ and $-0.013$ in $\lambda$). Thus, the closed form captures the direction of within-arm change in most arms but underestimates its magnitude, by factors of 1.6, 2.4 and 4.1 at 40, 60 and 180 min.

The cohesin series is the RAD21-mAC degron in HCT-116 cells (15): one map after 6 h of auxin (RAD21 depleted) and maps at 20, 40, 60 and 180 min after auxin washout, on 20 chromosome arms.

**Table S4: Closed-form threshold $\langle\kappa\rangle/\rho(M)$ against the collapse threshold $\lambda_c$.** $R^2_{1:1}$: about the identity line, no fitted parameters (can be negative). $r^2$, slope: OLS of measured on predicted $\lambda_c$, with intercept. $\tilde{q}$: median predicted/observed. Loc.: maps with $N \cdot \mathrm{IPR} > 10$. All maps here were fitted with the lower bound $\lambda_{\min} = 0.05$; a fit at the bound gives an upper limit on $\lambda_c$, not a value. Cell lines: both libraries of GM12878, IMR90 and K562 on 11 arms; 3 of the 66 arm-libraries (chr9-p GM12878 B3, chr9-q and chr10-q K562 B1) have $\lambda_c$ at the bound and are excluded, leaving 63. “No floor”: excludes the 7 H1 maps with $\lambda_c$ at the bound. Maps within a set are not independent.

| Set | $n$ | $R^2_{1:1}$ | $r^2$ | Slope | $\rho_S$ | $\tilde{q}$ | Loc. |
|---|---|---|---|---|---|---|---|
| All arms (Time series + lines) | 163 | 0.785 | 0.862 | 1.29 | 0.970 | 1.010 | 26 |
| Time series (20 arms × 5) | 100 | 0.888 | 0.949 | 1.34 | 0.917 | 1.000 | 0 |
| Cell lines (11 arms × 6 libraries) | 63 | 0.361 | 0.632 | 1.05 | 0.873 | 1.085 | 26 |
| Delocalised only | 137 | 0.817 | 0.964 | 1.53 | 0.965 | 1.007 | 0 |
| chr1 windows (Fig. 2 of main text) | 6 | 0.016 | 0.792 | 2.07 | 0.829 | 1.144 | 2 |
| H1, all | 22 | 0.123 | 0.793 | 1.68 | 0.889 | 1.587 | 20 |
| H1, no floor | 15 | 0.297 | 0.714 | 1.39 | 0.846 | 1.099 | 13 |
| H1 Hi-C, no floor | 10 | 0.028 | 0.516 | 1.16 | 0.855 | 1.083 | 8 |
| H1 Micro-C, no floor | 5 | −0.460 | 0.525 | 1.26 | 0.700 | 1.831 | 5 |

### Nulls and factorial design

**Constructions.** Let $\kappa_i$ be the measured coverage and $P(s)$ the measured decay of contact frequency with genomic separation $s$. The nulls pass through the same ladder, mask, backbone removal and estimator as the real map.

- *$P(s)$ only*: expected counts from the measured distance decay with flat coverage.

- *Coverage $\times P(s)$*: multiplicative expected counts $E_{ij} \propto w_i w_j \, P(|i-j|)$ with weights $w_i = \kappa_i^\alpha$. The coverage factor $w_i w_j$ is of rank one, but its product with the distance kernel is not, so we call this the multiplicative coverage-and-distance null and reserve “rank one” for the coverage factor alone. $\alpha = 1$ is the measured coverage and $\alpha < 1$ lowers the weight given to coverage (dose-response). $K$-matched and $K$+fill-matched variants tune $\alpha$ so that $K = \langle k^2\rangle/\langle k\rangle^2$, and the fill, match the real window.

- *Block-shuffled coverage*: $\kappa$ permuted in blocks of $L$ bins, from $L = 2$ to $L = 2048$. Structure shorter than $L$ survives and longer structure does not, so $L$ sets how much of the coverage arrangement is kept. $L = 1$ is the full shuffle.

- *Injected background*: uniform or visibility-weighted counts of fraction $\varphi$ added to the map.

- Chung–Lu and Erdős–Rényi graphs without distance dependence, as controls.

$K$ is matched at the native 10 kb resolution. The matched nulls reproduce the excess coverage heterogeneity $K - 1$ of the real map there, but carry 21–22% more of it at the coarsest rung (Table S5). This mismatch may contribute to the real–null differences. For the offset its direction is known: the offset becomes more negative as $K$ rises, so the excess $K$ of the nulls at coarse rungs makes their offset more negative and the real–null offset difference conservative. For $\gamma/\bar{\nu}$ and $\lambda_{\mathrm{peak}}$ the direction has not been established. The full shuffle loses 77% of the excess heterogeneity by $N = 398$ and is not a $K$-matched control; a block shuffle at $L = 32$ has about 1.4 times the real excess (Fig. S6). Windows keep 60 to 80% of their excess heterogeneity after eightfold coarsening (Fig. S5C), and the expected-degree distributions are narrow, without the power-law tails of the Chung–Lu references (Fig. S5F). The achieved $K$, fill and $P(s)$ of every null are given in Table S5.

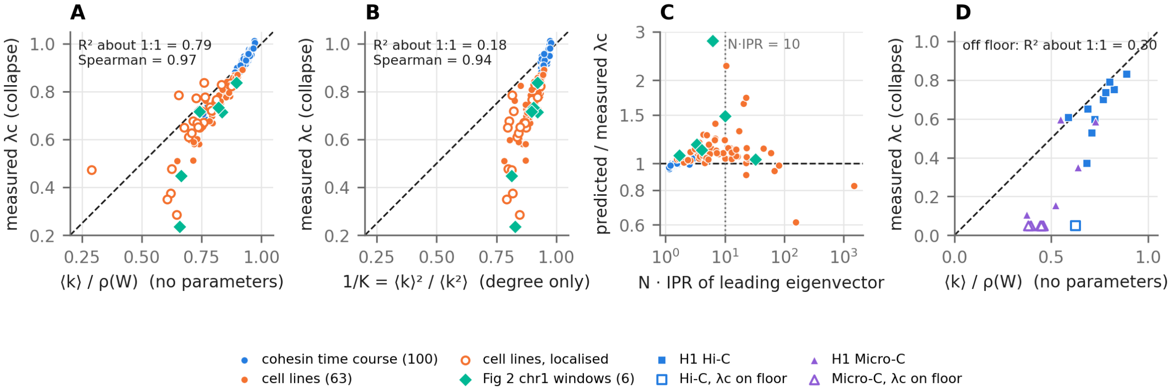



**Figure S4: A parameter-free spectral estimate of the threshold.** (**A**) Measured collapse $\lambda_c$ against $\langle\kappa\rangle/\rho(M)$ for 163 arm maps and the six chr1 windows of Fig. 2 (diamonds). Open circles: cell-line maps with a localised leading eigenvector ($N \cdot \mathrm{IPR} > 10$). $R^2$ about the identity line = 0.79 (163 arm maps). (**B**) The same against the degree-only estimate $\langle\kappa\rangle^2/\langle\kappa^2\rangle$, which ranks the maps similarly but with values too high ($R^2$ about the identity line = 0.18). (**C**) Predicted over measured $\lambda_c$ against $N \cdot \mathrm{IPR}$ (log axes). Over-prediction is confined to the cell lines and the short chr1 windows. (**D**) H1 Hi-C (squares) and Micro-C (triangles). Open symbols: $\lambda_c$ on the 0.05 floor. $R^2$ about the identity line = 0.30 off the floor and $-0.46$ for Micro-C.

The $K$-matched nulls constrain the second moment of coverage, not individual bin strengths; bin strengths are matched in expectation only in the doubly constrained null of Figs. 3 and 4 (Methods).

**Table S5: Achieved properties of each null against its target (chr1, six windows).** Values are relative to the real map of the same window, averaged over the six windows (ranges in brackets). $K$ excess is defined as $(K_{\mathrm{null}} - 1)/(K_{\mathrm{real}} - 1)$, where $K = \langle k^2\rangle/\langle k\rangle^2$. Fill ratio is the fraction of non-zero pairs relative to the real map. $P(s)$ is quantified by the total-variation distance, $\frac{1}{2}\sum_d |p_{\mathrm{null}}(d) - p_{\mathrm{real}}(d)|$, and the maximum relative deviation on any single diagonal. The two coverage $\times P(s)$ nulls reach their $K$ targets to within 0.002 in absolute $K$. The $K$+fill-matched variant reproduces its fill target to within 0.1%, at the cost of a small deviation in $P(s)$. Each null is reconstructed exactly as analysed.

| Null | Target | $K$ excess, 10 kb | $K$ excess, $N = 398$ | Fill ratio | $P(s)$: TV / max. diagonal |
|---|---|---|---|---|---|
| Coverage $\times P(s)$, $K$ matched | $K$, $P(s)$ | 0.996 (0.99–1.00) | 1.21 (1.14–1.30) | 1.030 (1.014–1.049) | 0 / 0 |
| Coverage $\times P(s)$, $K$+fill matched | $K$, fill, $P(s)$ | 1.007 (1.00–1.01) | 1.22 (1.15–1.31) | 1.000 (0.999–1.001) | 0.007 / 14.7% |
| Block shuffle, $L = 32$ | coverage distribution, $P(s)$ | 1.42 (1.21–1.51) | 1.48 (1.37–1.56) | 1.006 (0.98–1.03) | 0 / 0 |
| Full shuffle | coverage distribution, $P(s)$ | 1.03 (1.01–1.06) | 0.23 (0.17–0.29) | 1.007 (0.99–1.04) | 0 / 0 |
| $P(s)$ only | $P(s)$ | 0.03 (0.01–0.04) | 0.05 (0.02–0.09) | 1.057 (1.03–1.09) | 0 / 0 |
| Chung–Lu | $K$ | 0.997 (0.99–1.00) | 1.07 (1.06–1.11) | 2.19 (1.99–2.32) | 0.66 / – |
| Erdős–Rényi | none | 0.003 | 0.001 | 2.37 (2.10–2.66) | 0.67 / – |

**Factorial design.** Coverage (flat or measured) and $P(s)$ (absent or present) are varied independently. With the first index for coverage and the second for $P(s)$, and $D_{cp}$ the offset of the null in cell $(c, p)$, the interaction is

$$I = D_{11} - D_{10} - D_{01} + D_{00}. \tag{S12}$$

For the six GM12878 chr1 windows the four cells are $D_{00} = +0.044$ (flat coverage, no distance decay), $D_{10} = +0.008$ (coverage only), $D_{01} = -0.005$ ($P(s)$ only) and $D_{11} = -0.051$ (both), against $-0.059$ for the real maps, all on one $\lambda$ grid, giving $I = -0.011$ (90% CI $-0.019$ to $-0.002$; Fig. 2B of the main text). An earlier calculation in which the Erdős–Rényi and Chung–Lu corners were swept on a separate grid gave $-0.014$ and is superseded.

Three readings of these numbers should be kept apart. The total movement from the flat reference to the combined null is $-0.096$; the interaction is $-0.011$, about 11% of it, so most of the movement is additive and each ingredient contributes on its own. The statement supported by the design is that neither ingredient alone reproduces the magnitude of the negative offset and that the combination exceeds the additive expectation. An interaction is also defined on the scale of the response, here the offset in native units, and would change if the response were transformed. Separately, the retention of the offset by a null is the ratio of its offset to that of the real map; for the matched coverage $\times P(s)$ null it is about 88% (real $-0.0586$, null $-0.0514$), and the paired real-minus-null offset is $-0.007$ (s.e. 0.0035, $n = 6$; 90% $t$-interval $-0.014$ to $-0.0002$).

**Generality across cell lines.** The same four-cell design was repeated on 43 depth-matched tiles per line in GM12878, IMR90 and K562, at 3184 bins per tile and 234 usable tile–library pairs over the three lines (Fig. 2C of the main text), on the same $\lambda$ grid as chr1 (0.15–4.0, 50 points). The interaction was computed per tile with its chromosome and library retained and resampled at the chromosome level with tiles paired, and the two libraries of a line are reported separately rather than pooled: $-0.0136$ $[-0.0154, -0.0117]$ and $-0.0160$ $[-0.0179, -0.0142]$ in GM12878, $-0.0097$ $[-0.0110, -0.0086]$ and $-0.0064$ $[-0.0074, -0.0053]$ in IMR90, and $-0.0174$ $[-0.0208, -0.0140]$ and $-0.0076$ $[-0.0085, -0.0065]$ in K562 (90% intervals), negative in all six. An earlier sweep of the same tiles from $\lambda = 0.03$ gave values 0.002 to 0.005 more negative; we take this as a systematic uncertainty on the size of the interaction. The combined null reproduces 84, 77 and 86% of the real offset, and real minus matched null is $-0.011$, $-0.011$ and $-0.007$, of the same order as the paired residual on chr1 ($-0.007$). The order Erdős–Rényi $>$ coverage only $>$ $P(s)$ only $>$ coverage $\times P(s)$ holds in 70, 96 and 74% of pairs. The claim supported by these runs is that the interaction is reproducible across the sampled genomic regions and libraries, not that its distribution across human cells has been established.

The tiles comprise 44 copy-number-uniform regions, each spanning 3184 bins (31.8 Mb), selected from 65 candidates across 21 chromosomes using a copy-number screen applied before any offset was computed and frozen before any results were examined. The first tile analysed (chr1) was treated as a pilot and excluded, leaving 43 tiles per library. Tiles were extracted from arm matrices in which each library had first been thinned binomially, chromosome-wide, to the read depth of the shallowest of the six libraries, ensuring that $K$ was compared at equal depth.

Each of the $3 \times 2 \times 43 = 258$ cells contains the real map (12 Monte Carlo seeds) and four null constructions for the same tile and library: Erdős–Rényi, Chung–Lu, $P(s)$ only, and coverage $\times P(s)$ at four exponents, with three seeds per exponent and $R = 1000$. Seeds whose collapse is pinned at the lower $\lambda_c$ bound are discarded. A tile–library pair is retained only if at least 6 of the 12 real-map seeds and at least 6 seeds at both null levels that bracket the real $K$ remain, and if the real $K$ lies within the range of the null. Twenty-four pairs fail (GM12878, 1 and 8; IMR90, 0 and 1; K562, 13 and 1), leaving 234: GM12878, 42 and 35; IMR90, 43 and 42; and K562, 30 and 42. Ten of the 24 were usable on the earlier, wider $\lambda$ grid; all ten have real-map $K$ between 1.15 and 1.34. The high-$K$ end is therefore under-represented but not absent (52 of the 234 usable pairs have $K \geq 1.17$). K562 B1 is the library most affected: including the six of its tiles that were usable on the earlier grid would change its interaction from $-0.017$ to $-0.012$. The threshold of 6 usable seeds out of 12 was set after the counts of the first sweep were known.

We refitted the stored curves with lower fitting edges at 5, 30 and 50% of the $\chi$ peak. The interaction remained negative in all six libraries at every edge ($-0.008$ to $-0.023$ at 5%, $-0.013$ to $-0.045$ at 30% and $-0.014$ to $-0.054$ at 50%), as on chr1 ($-0.016$, $-0.032$ and $-0.042$). Its size grows with the edge, so the sign is robust but the magnitude depends on the fit. On the earlier grid the Erdős–Rényi reference returned $+0.16$ at the 50% edge, because only three $\lambda$ points remained at the largest rung; on the present grid it returns $+0.03$. Because the two libraries of each cell line share tiles, no pooled interval across them is reported.

**Table S6: What each null preserves: six chr1 windows, means.**

| **Map** | $\overline{1/\nu}$ | $\overline{\gamma/\nu}$ | **Offset** | $\lambda_{\text{peak}}$ | $K$ **excess 10 kb** | $K$ **excess** $N = 398$ | $P(s)$ TV |
|---|---|---|---|---|---|---|---|
| Real | 0.247 | 0.189 | −0.059 | 0.919 | 1.00 | 1.00 | 0.000 |
| Coverage $\times P(s)$, $K$ matched | 0.262 | 0.211 | −0.051 | 0.905 | 1.00 | 1.21 | 0.000 |
| Coverage $\times P(s)$, $K$ + fill matched | 0.261 | 0.210 | −0.051 | 0.904 | 1.01 | 1.22 | 0.007 |
| Block shuffle, 32 bins | 0.298 | 0.228 | −0.070 | 0.896 | 1.42 | 1.48 | 0.000 |
| Full shuffle | 0.290 | 0.233 | −0.058 | 0.964 | 1.03 | 0.23 | 0.000 |
| $P(s)$ only | 0.330 | 0.325 | −0.005 | 1.083 | 0.03 | 0.05 | 0.000 |
| Chung–Lu (no $P(s)$) | 0.325 | 0.338 | +0.013 | 0.940 | 1.00 | 1.07 | 0.66 |
| Erdős–Rényi (no $P(s)$, flat) | 0.320 | 0.366 | +0.046 | 1.062 | 0.00 | 0.00 | 0.67 |

$K$ excess is defined as the ratio of $(K - 1)$ for the null to $(K - 1)$ for the real map, averaged over windows, and is reported at the finest rung (10 kb) and the coarsest rung ($N = 398$). $\lambda_{\text{peak}}$ denotes the susceptibility peak at the finest rung. $P(s)$ TV is the total-variation distance between the null and real-map distributions of reads over genomic distance,

$$\text{TV}\big(P_{\text{null}}(s), P_{\text{real}}(s)\big) = \frac{1}{2} \sum_{d} \left| p_{\text{null}}(d) - p_{\text{real}}(d) \right|,$$

where 0 indicates identical distributions and 1 indicates disjoint distributions. The matched nulls are matched at 10 kb only and retain 21–22% more excess heterogeneity at $N = 398$. The real map, the two coverage $\times P(s)$ nulls, the shuffles, and the $P(s)$-only null were analysed in paired sweeps on a common grid ($\lambda = 0.15$–$4$, 50 points, 12 runs per map), allowing like-for-like comparisons of their differences. The Chung–Lu and Erdős–Rényi rows were re-swept on the same grid for the interaction reported in the main text (see “Estimator bias as a function of network heterogeneity”). Erdős–Rényi has an exact offset of zero but returns $+0.046$, demonstrating that absolute offsets contain estimator bias; we therefore interpret only differences between rows. Neither distance decay alone ($P(s)$ only, $-0.005$) nor coverage alone (Chung–Lu, $+0.013$) approaches the real-map offset ($-0.059$), whereas coverage $\times P(s)$ gives $-0.051$.

### Block shuffling and the heterogeneity the arrangement realises

Block shuffling keeps the coverage structure shorter than $L$ bins and destroys what is longer. As $L$ grows the realised $K$ of the null rises toward that of the unshuffled map, and the offset follows $K$: in the three p windows and $q_{\mathrm{w6368}}$ the real map, the dose-matched nulls and the block nulls lie on one offset-against-$K$ curve (Fig. S6). At $L = 32$ the block null carries 1.42 times the real excess $K$ at 10 kb and 1.48 times at $N = 398$ (six-window means; Table S6), and 1.2 to 1.5 times per window; in the cell lines the factor is 1.4 to 1.5. Block shuffles at large $L$ are therefore not $K$-matched, and an offset of $-0.070$ against $-0.059$ for the real windows at $L = 32$ is what a null carrying that much excess $K$ should give.

The fair comparisons are the $K$-matched dose null and the block null at $L = 2$, where the excess $K$ over the real map is about 0.01 ($+0.011$, $+0.009$ and $+0.010$ in GM12878, IMR90 and K562). At $L = 8$ the block null already carries more $K$ ($+0.037$, $+0.020$ and $+0.027$) and is not $K$-matched. Real minus block shuffle is $+0.007$, $-0.004$ and $+0.011$ at $L = 2$ and $-0.003$, $-0.009$ and $-0.003$ at $L = 8$, against $-0.011$, $-0.011$ and $-0.007$ for the $K$-matched dose null. The real-minus-null differences are small next to the offsets themselves and their sign depends on the construction, so we do not read a consistent residual shift beyond coverage $\times P(s)$ from the block nulls. The band of $\pm 0.021$ is not used as the criterion here: it calibrates the absolute offset of a zero-offset network, not the uncertainty of a paired difference.

The full shuffle keeps an excess $K$ of 1.03 relative to the real value at 10 kb but only 0.23 at $N = 398$, a loss of 77%, because coarse-graining averages shuffled coverage over blocks of bins; so its offset of $-0.058$ is not read as evidence about heterogeneity. The $K$-matched nulls reproduce the real excess $K$ at 10 kb and exceed it by about 21% at $N = 398$ (Table S6), so unmatched multiscale heterogeneity remains a candidate for part of the real-minus-null difference.

Two chr1 windows, $q_{\mathrm{w0}}$ and $q_{\mathrm{w3184}}$, do not follow the $K$-only relation: at matched $K$ their shuffled nulls sit 0.03 to 0.05 below the dose curve, and their real maps have pinned seeds, with the collapse sitting on its $\lambda_c$ bound. They are shown in Fig. S6 and are included in the six-window means, but they do not support a relation in $K$ alone. This analysis shows that $D$ is sensitive to the arrangement of coverage through $K$. It does not show that $D$ is insensitive to arrangement, and it does not show that $K$ alone determines $D$, because the shuffled maps differ from the real map in correlations between $P(s)$ and coverage that $K$ does not capture.

### Read thinning and protocol controls

Independent thinning of reads admits an exact ensemble identity. Write $\varepsilon = 1 - e^{-\theta/T}$, so that a bond is occupied when at least one of its $M_{ij}$ reads “fires” with probability $\varepsilon$, and $q_{ij} = 1 - (1 - \varepsilon)^{M_{ij}}$. Thinning each read independently with probability $p$ and running the model with per-read probability $\varepsilon'$ gives, averaged over thinning, $\mathbb{E}[q'_{ij}] = 1 - (1 - p\varepsilon')^{M_{ij}}$, and since thinned counts are independent across pairs the whole graph ensemble equals the unthinned one at $\varepsilon = p\varepsilon'$. The marginal ensembles therefore coincide as long as $p \geq p_{\min} = \varepsilon_c$. Because $1 - (1 - \varepsilon)^M \leq \varepsilon M$, $\lambda \leq \varepsilon\langle\kappa\rangle$, so a map with $R$ read pairs ($\langle\kappa\rangle = 2R/N$) needs $R \geq \lambda_c N/2$ reads to reach its critical point at all; for chr1-q at 10 kb this is $\approx 4 \times 10^3$ reads against $9.5 \times 10^7$ available. Read thinning of six chr1 windows ($N = 3184$) leaves $\lambda_{\mathrm{peak}}$ and the offset unchanged down to 1/512 depth (Fig. S7A). Because the ensemble identity does not guarantee identical estimates for individual thinned maps, the experiment probes sampling fluctuations and not systematic depth effects such as library complexity or duplicates. Replicate libraries of the same cells, which differ in depth, are the real test (section “Cell-line comparison”).

A protocol that changes only efficiency acts like depth. One that changes the random-ligation fraction adds structureless contacts and moves the offset toward zero as the background fraction grows (Fig. S7B; MboI, DpnII and HindIII libraries with and without injected background). Bin size acts through the contraction identity and is a step along the ladder; at fixed graph size ($N = 1272$), $\lambda_{\text{peak}}$ falls with $K$ as bin size varies (OLS slope $-1.40$, $r = -0.99$, $n = 12$; Fig. S7C), but bin size and genomic span co-vary in this design (12.7–95 Mb) and cannot be separated.

For the Hi-C and Micro-C comparison, the two maps of each arm were restricted to the bins that have contacts in both, and the deeper map was thinned binomially to the total of the shallower one, so that $T$ agrees to within 0.012% in every arm and the two maps share one ladder; each map was swept with $R = 1000$ realisations per rung, and each null was built from three independent draws. In the cell lines, every library was thinned binomially, chromosome-wide, to the read depth of the shallowest of the six libraries before tiles were cut (section “Generality across cell lines”).

The read-thinning experiment on the six chr1 windows used read fractions $p \in \left\{1, \frac{1}{2}, \frac{1}{4}, \frac{1}{16}, \frac{1}{64}, \frac{1}{256}, \frac{1}{512}\right\}$; each thinned level was drawn six times independently and each draw swept with two Monte Carlo seeds, and the unthinned map with twelve, so that every level has twelve sweeps ($R = 1000$ realisations per rung). The cell-line tiles of Fig. 2C and the 30 control windows of the percolation distance (Fig. S15) were restricted to copy-number-uniform regions by a screen applied before any analysis. The arm-level labels of the cell-line comparison are not corrected for copy number; because copy-number changes alter coverage, and coverage heterogeneity shifts the effective label, K562 arm values may partly reflect its aneuploidy.

### Grid phase, cropping and commensurability

The position of the coarse-graining grid and the cropping of the arm tail could in principle change the coarse maps. For block size $b$ we compare four coarse-map quantities across the $b$ grid origins at matched $\lambda$: the degree-only threshold proxy $\lambda^{\text{CL}} = \langle\kappa\rangle^2/\langle\kappa^2\rangle$, with $\kappa$ the expected degrees of the coarse map, the retained mass, the $|I - J| = 1$ mass, and the largest $\kappa$ (Fig. S8A). The pipeline’s own origin is the most deviant of the 32 origins at $b = 32$ ($-0.11\%$), still about $17\times$ below the Monte Carlo seed noise ($\pm 1.9\%$; 8 seeds, $R = 1000$; Fig. S8B). Any crop of 1 to 32 bins removes the last 32-bin block (0.27% of the arm), which explains the step at the smallest crops (Fig. S8C). The windows differ between analyses. The six GM12878 chr1 windows of Figs. 1–2 have 3184 bins (31.8 Mb) and start at bins 0, 3184 and 6368 of each arm, so the windows of one arm do not overlap. The 30 windows of the two-stage test (chr1 to chr3) have 3184 or 4368 bins; windows of one width do not overlap, windows of different widths do, so the six arms rather than the windows are the independent units. The cell-line tiles are 44 copy-number-uniform tiles of 3184 bins on 21 chromosomes, chosen from 65 candidates and frozen before analysis. The percolation-distance windows are 149 windows of 1592 bins (15.9 Mb) on 22 chromosomes, effectively disjoint (overlap at most 30 kb, from sample-specific edges). Arm boundaries are derived from the data (the coverage gap at the centromere), and the cell-line arm matrices are masked before tiling. The genomic coordinates of every window are listed in Supplementary Data S1.

### Spatial correlations of coverage

Spatially correlated disorder can change the critical exponents of a lattice model. For quenched disorder whose correlations decay as $C(r) \propto r^{-a}$ with $a < d$, the extended Harris criterion of Weinrib and Halperin [8] makes the disorder relevant when the exponent of the clean system satisfies $\nu < 2/a$, and at the correlated fixed point $\nu = 2/a$; for $a \geq d$ the ordinary Harris criterion applies. Here the coordinate is the genomic position, $d = 1$ and $N = L$, so $\bar{\nu} = \nu$ and the prediction is $a = 2/\bar{\nu}$. The criterion was derived for short-range lattice models, and its use for a one-dimensional chain with long-range bonds is a heuristic diagnostic rather than a derived result. We therefore asked whether coverage and the compartment track follow a power-law correlation. The exponent $a$ fitted to $C(r) \propto r^{-a}$ drifts with the fit range for both tracks, so there is no consistent power law (Fig. S9A; median and interquartile range over 400 windows, 20 arms $\times$ 5 time points). In a per-window test at 0.16–1.6 Mb the measured coverage exponent is only weakly related to the prediction ($r = +0.30$, slope 4.7 against a predicted slope of 1; Fig. S9B). The range of the compartment correlation (first zero crossing) has a median of 1.8 Mb and scales with window length only loosely (Fig. S9C). These diagnostics give no support for a power-law correlated-disorder description, but they do not exclude every form of spatial correlation, and the arrangement of coverage does matter for the exponents (Fig. S5E).

### Synthetic model of the interaction

*Construction.* Bond probabilities are $q_{ij} = 1 - \exp[-A\, u_i u_j |i-j|^{-\sigma}]$, with locus propensities $u$ and a pure power-law kernel, passed through the ladder of the main text (398 to 3184 bins; $|i-j| \leq 1$ removed once, at the finest rung). The amplitude $A$ is swept from 0.3 to 5 times the pilot peak position, each rung is rescaled to unit mean weighted degree, and the curves are collapsed against the exact mean degree $\lambda = (2/N) \sum_{i<j} q_{ij}$, as for the measured maps, with a fit edge of 5%. An earlier version used the mean weighted degree as the axis; the two agree at $\sigma = 0$ but separate for steep kernels, where near-diagonal bonds saturate, and all values given here use the exact mean degree.

*Propensities.* In the independent family the log-propensities are independent normal variates. In the correlated family they are the sum of a smooth component, correlated over a Gaussian kernel of 12, 16 or 20 bins, and an independent bin-to-bin component carrying 25% of the log-variance. These settings follow the measured coverage, which has an uncorrelated short-range part of about 25% of its log-variance and a $1/e$ correlation lag of 16 to 26 bins; the model fields have lags of 21, 27 and 34 bins. A rank transform to exact normal quantiles gives both families the same marginal distribution, so they differ only in the order of the propensities along the chromosome.

*Comparison at equal $K$.* Correlated propensities give a more heterogeneous network than independent ones with the same marginal distribution. The families are therefore compared at equal realised heterogeneity $K$ of the weighted degree at $N = 3184$, with the offset $D$ interpolated linearly in $K$,

$$I(\sigma, K) = [D(\sigma, K) - D(0, K)] - [D(\sigma, 1) - D(0, 1)].$$

Each cell has ten realisations with $R = 1000$. Fits at a parameter bound are dropped, and cells with fewer than six remaining fits are not used.

*Results (Table S13).* At $\sigma = 1$ and $K = 1.10$–$1.20$ the interaction is $+0.008$ to $+0.012$ for independent propensities and $-0.016$ to $-0.026$ for correlated ones, and every 90% interval excludes zero. The reversal is specific to $\sigma \approx 1$. At $\sigma = 0.5$ the independent interaction is indistinguishable from zero and the correlated one is at most weakly negative ($-0.001$ to $-0.008$). At $\sigma = 1.5$ both families are positive, the correlated one less so ($+0.018$ to $+0.040$ against $+0.038$ to $+0.052$). At $\sigma = 2$ the collapse is not identified: 195 of 200 fits reach a parameter bound.

*Comparison with the data.* The measured interactions ($-0.011$ on chr1; $-0.006$ to $-0.017$ per library) have the sign of the correlated family but are mostly weaker than it. Relative to the flat graph, the correlated model at $\sigma = 1$ and $K = 1.15$ gives offsets of about $-0.040$ for coverage only and $-0.093$ to $-0.096$ for coverage $\times P(s)$, close to the chr1 values ($-0.036$ and $-0.095$), but the $P(s)$-only offset is underestimated ($-0.030$ against $-0.049$). The model values use a 5% fit edge and the chr1 values all points, so this comparison is approximate. The empirical nulls are themselves in the correlated regime, because they are built from the measured coverage in its measured order.

Spatially arranged coverage is therefore sufficient for a negative interaction in this model and a plausible contributor in the real maps; it is not established as the cause. The model is minimal: one kernel family, and a white fraction taken from one library.

### Hi-C versus Micro-C: remaining arms and distance decay

Depth-matched H1 Hi-C and Micro-C maps were compared on 11 chromosome arms (Fig. S10A). Hollow markers are maps whose $\lambda_c$ lies on the fit floor, for which $g$ is an upper bound. On the five arms where both fits are clean (chr2-p, chr9-p, chr10-p, chr15-q and chr16-p), $\Delta g = g(\text{Micro-C}) - g(\text{Hi-C}) = -0.34 \pm 0.03$ (Fig. S10B). Micro-C reads lower on 10 of the 11 arms. On five of the remaining arms (chr1-p, chr1-q, chr2-q, chr10-q and chr16-q) only the Micro-C fit is on the floor, so the gap there is at least as large as shown; on chr9-q both fits are on the floor and the difference ($+0.006$) is not interpretable. All $g$ values here are raw and use the same ladder within each arm, so they are comparable only within an arm.

Shrinking the coverage of each coverage $\times P(s)$ null toward uniform at fixed $P(s)$ (Methods) raises $g$ toward 4 in both protocols. Matching the coefficient of variation of Micro-C's coverage to that of Hi-C removes $82 \pm 9\%$ of the gap between the nulls (mean $\pm$ s.e. over the five clean arms); at equal coefficient of variation Micro-C remains lower by $0.066 \pm 0.032$ ($t \approx -2$), which is marginal and is not interpreted.

**Sequential decomposition.** For Fig. 3C of the main text the departure $4 - g$ is split by replacing one ingredient at a time in the null, in the order distance kernel, coverage, compartments, and finally the real map; the last step is a residual, not a model of loops or domains:

$$
\begin{aligned}
\text{kernel} &= 4 - g(P(s)), \\
\text{coverage} &= g(P(s)) - g(\text{cov} \times P(s)), \\
\text{compartment-associated} &= g(\text{cov} \times P(s)) - g(+\text{A/B}), \\
\text{remaining real–null} &= g(+\text{A/B}) - g(\text{real}).
\end{aligned}
\tag{S13}
$$

The four terms sum to $4 - g(\text{real})$ by construction. The compartment-associated condition multiplies the coverage $\times P(s)$ weights of each distance shell by $(1 + \gamma\, s_i s_j)$, where $s_i$ is the sign of the compartment eigenvector E1, and fits the coverage exponent and $\gamma$ jointly to the real $K$ and to the real checkerboard strength (Methods). The decomposition is reported on the four arms on which no condition of either map has its $\lambda_c$ at the fit floor: chr2-p, chr9-p, chr10-p and chr15-q (Table S7). Over these arms (mean $\pm$ s.e.; per-arm $\sigma = \sqrt{2}\,\sigma(g) = 0.031$ on $\times 16$ and $0.051$ on $\times 8$ ladders), the kernel term is $0.076 \pm 0.011$ (Hi-C) and $0.056 \pm 0.023$ (Micro-C); the coverage term $0.183 \pm 0.038$ and $0.482 \pm 0.040$, a protocol difference of $+0.299 \pm 0.015$, positive on all four arms; the compartment-associated term $0.037 \pm 0.003$ and $0.018 \pm 0.020$; and the remaining real–null difference $-0.065 \pm 0.024$ and $-0.059 \pm 0.018$. Only the coverage term differs between the protocols beyond its uncertainty (kernel $-0.019 \pm 0.024$, compartment $-0.019 \pm 0.018$, remaining $+0.006$).

The split between the coverage and compartment terms depends on the order of replacement, because coverage partly tracks compartments: the coverage null already carries 67–84% of the real checkerboard on chr9-p and 31–36% on chr15-q, against 2–3% on chr2-p and 11% on chr10-p. Their sum does not depend on the order. Its protocol difference is $+0.28 \pm 0.02$ (four arms, 4/4 positive), and the protocol difference of the coverage term is the same on the two low-leak arms ($+0.256$, $+0.321$) as on the two high-leak arms ($+0.299$, $+0.322$). The conclusion that the protocol difference enters through coverage therefore does not rest on attributing coverage first, although the reversed order was not run.

**Table S7: Decomposition of $4 - g$ per arm, Hi-C / Micro-C.** Terms by successive replacement within distance shells (Methods): kernel $= 4 - g(\text{shell-mean})$; coverage $= g(\text{shell-mean}) - g(\text{coverage} \times P(s))$; compartment-associated $= g(\text{coverage} \times P(s)) - g(+\text{A/B})$; remaining $= g(+\text{A/B}) - g(\text{real})$. The four arms are those on which no condition of either map has $\lambda_c$ at the fit floor. Per-arm uncertainty $\sigma = \sqrt{2}\,\sigma(g)$: 0.031 on $\times 16$ ladders (chr2-p, chr15-q) and 0.051 on $\times 8$ ladders (chr9-p, chr10-p). $R = 1000$, three seeds per condition. [a]On chr9-p the checkerboard is weak ($\text{cmp}_{\text{real}} = 1.20$–$1.26$) and the fitted $\gamma$ is 0.01–0.02, so its compartment term is not identifiable.

| Arm | Kernel | Coverage | Compartment-associated | Remaining |
| --- | --- | --- | --- | --- |
| chr2-p | 0.090 / 0.082 | 0.215 / 0.471 | 0.041 / 0.041 | 0.000 / −0.007 |
| chr9-p | 0.042 / 0.050 | 0.116 / 0.415 | 0.033 / −0.041[a] | −0.113 / −0.092 |
| chr10-p | 0.082 / −0.007 | 0.127 / 0.448 | 0.032 / 0.030 | −0.065 / −0.064 |
| chr15-q | 0.088 / 0.100 | 0.274 / 0.596 | 0.043 / 0.043 | −0.081 / −0.072 |
| **Mean ± s.e.** | 0.076 ± 0.011 / 0.056 ± 0.023 | 0.183 ± 0.038 / 0.482 ± 0.040 | 0.037 ± 0.003 / 0.018 ± 0.020 | −0.065 ± 0.024 / −0.059 ± 0.018 |
| **Micro-C − Hi-C** | −0.019 ± 0.024 | +0.299 ± 0.015 | −0.019 ± 0.018 | +0.006 |

The remaining term is zero or negative on every arm in both assays. A negative value means the real map lies closer to mean field than the coverage-and-compartment null that precedes it: the nulls reproduce more departure from mean field than the real map shows, by about 0.06 in $g$. The excess is the same in both protocols, so it does not contribute to the protocol difference. What in the real map raises its $g$ above that of the null is not identified: no separate model of loops or domains was built, and the term also absorbs any mismatch in how the nulls combine coverage and compartments. We therefore do not name it for loops and domains.

### Sequence-bias control

Per-bin coverage is modelled by a negative-binomial regression (log link) on cubic splines of GC content and mappability (Umap k50) and, for Hi-C only, DpnII site count, fitted with each 1 Mb block held out in turn, so that every prediction is out of sample (leave-one-block-out $R^2$). The prediction defines the sequence-predicted coverage and the remainder, real coverage divided by the prediction, the residual coverage. Three coverage $\times P(s)$ nulls are built per map: with the sequence-predicted coverage, with the residual coverage, and with the full real coverage; each is built with and without matching the coefficient of variation of coverage to the real map ($K$ matched), and from models with and without the GC term. The statistic of each null is the protocol gap it reproduces,

$$O = g(\text{Hi-C null}) - g(\text{Micro-C null}), \tag{S14}$$

the difference in the effective label between the Hi-C and Micro-C nulls built the same way on the same arm. $O$ is a difference in $g$ between protocols, not the collapse offset $D = \gamma/\bar{\nu} - 1/\bar{\nu}$ of the main text; the real maps have a gap of $+0.34 \pm 0.03$ (Hi-C minus Micro-C, i.e. $-\Delta g$ of the main text) and the full null $O_{\text{full}} = +0.31$ (pooled; $+0.22$ to $+0.39$ per arm). The retention is

$$\rho = O_{\text{null}}/O_{\text{full}}, \tag{S15}$$

per arm, and pooled as the ratio of the arm means. $\rho = 1$ means the null keeps the whole gap and $\rho = 0$ none of it; $\rho < 0$ means the null reverses the protocol order, with the Micro-C null reading higher $g$ than the Hi-C null. A ratio is used because the question is what fraction of the gap a component of coverage carries, and $O_{\text{full}}$ differs between arms. The sequence-predicted null counts as reproducing the gap when $\rho \geq 0.5$, and the residual null counts as keeping it when $\rho \geq 0.5$; these are separate tests.

On five H1 arms (chr2-p, chr9-p, chr10-p, chr15-q and chr16-p) the regression predicts held-out blocks with $R^2$ of 0.70 to 0.92 Table S8 . With GC content in the model, the sequence-predicted null reproduces about 80% of the protocol gap ($\rho = 0.79$; 0.84 with $K$ matched; $\rho \geq 0.5$ in 4 and 5 of 5 arms) and the residual null keeps none of it ($\rho = 0.02$ and 0.03; 0 of 5 arms). Without GC content both verdicts reverse for the unmatched nulls ($\rho = 0.78$ for the residual null and $-0.17$ for the sequence-predicted one). With $K$ matched both are borderline ($\rho = 0.47$, 3 of 4 arms, and 0.52, 2 of 5 arms; the residual null of chr15-q is omitted because its Micro-C fit is on the floor). The attribution therefore depends on whether GC content is included in the sequence-predicted component. Micro-C coverage depends on GC content 1.5 to 1.8 times more strongly than Hi-C coverage on every arm, dividing out the GC model brings the coefficients of variation of the two maps’ coverage to within 0.03 of each other, and the restriction-site term is small. GC content at this scale also tracks compartments and accessibility, so this control locates the protocol gap in sequence-predictable coverage without separating it cleanly from chromatin.

**Table S8: Sequence model of coverage, five H1 arms.** Leave-one-1-Mb-block-out $R^2$ of log coverage, with and without the GC term; size of the GC term (s.d. across bins of its contribution to log coverage); coefficient of variation of coverage, real and after dividing out the GC model. Hi-C / Micro-C.

| Arm | $R^2$, with GC | $R^2$, without GC | GC term (s.d.) | CV real | CV, GC model divided out |
|---|---|---|---|---|---|
| chr2-p | 0.854 / 0.891 | 0.696 / 0.509 | 0.207 / 0.334 | 0.321 / 0.436 | 0.161 / 0.164 |
| chr9-p | 0.906 / 0.920 | 0.896 / 0.870 | 0.145 / 0.265 | 0.395 / 0.466 | 0.256 / 0.259 |
| chr10-p | 0.718 / 0.696 | 0.556 / 0.338 | 0.160 / 0.263 | 0.265 / 0.347 | 0.163 / 0.190 |
| chr15-q | 0.848 / 0.852 | 0.796 / 0.724 | 0.209 / 0.331 | 0.384 / 0.492 | 0.249 / 0.256 |
| chr16-p | 0.779 / 0.758 | 0.708 / 0.633 | 0.290 / 0.436 | 0.513 / 0.636 | 0.404 / 0.416 |

### Cohesin recovery: estimators and secondary analyses

**Estimator comparison.** The change in the threshold between each time point and the 20-minute reference was recomputed on the same 20 arms with six estimators (Table S9; Fig. 4D of the main text). Three are collapse-based and differ only in which exponents are held fixed; one is the parameter-free spectral estimate $\langle\kappa\rangle/\rho(M)$; two are the directly measured susceptibility peak $\lambda_{\text{peak}}$, at the finest and at the coarsest rung of the ladder. The collapse family agrees on the direction at every time point. The directly measured peak does not: at the coarsest rung the mean change reverses sign, and only 1 of 20 arms is negative at 180 minutes. The collapse-derived threshold is an extrapolation across the whole ladder, so it is not expected to coincide with the peak at one rung; the disagreement locates the effect in the ladder as a whole rather than at a single resolution. The explained variance in the last column of Table S9 is $1 - \text{SS}_{\text{res}}/\text{SS}_{\text{tot}}$ of the measured against the null change across the 20 arms, about the identity line and without rescaling, so it can be negative, as in the main text. The null is the doubly constrained coverage $\times P(s)$ null (Methods), with two independent draws per arm and time point, each swept with $R = 1000$ realisations per rung; the noise ceiling for the free collapse, the largest explained variance a perfect null could reach given the per-arm errors, is 57%. The spectral estimator was not run on the null maps: it uses no extrapolation, and its measured change is small ($-0.45$, $-0.64$ and $-0.34\%$ at 40, 60 and 180 minutes; 19, 16 and 15 of 20 arms lower), below the resolution of the explained-variance comparison.

**Effective label and genomic covariates.** The effective label $g$ dips transiently at 60 minutes by $-0.033$, outside the $\pm 2$ s.e. bootstrap band, and returns inside it by 180 minutes. The coverage

**Table S9:** Change in the threshold relative to the 20-minute map, read with six estimators on the same 20 chromosome arms. Entries are the number of arms of 20 in which the change is negative. The last column is the variance in the real change explained by the coverage $\times P(s)$ null, without rescaling.

| Estimator | 40 min | 60 min | 180 min | Null EV |
| --- | --- | --- | --- | --- |
| Free collapse | 18 | 18 | 19 | 29% |
| Collapse, 20-min exponents | 19 | 17 | 20 | 25% |
| Collapse, mean-field exponents | 19 | 18 | 19 | 41% |
| Spectral $\langle\kappa\rangle/\rho(M)$ | 19 | 16 | 15 | - |
| $\lambda_{\text{peak}}$, finest rung | 17 | 15 | 11 | 40% |
| $\lambda_{\text{peak}}$, coarsest rung | 9 | 2 | 1 | −34% |

$\times P(s)$ null reproduces about two thirds of the dip ($-0.022$ at 60 minutes), while the $P(s)$-only and coverage-only nulls reproduce none of it. The 60-minute map is also the one most affected by sequence bias: GC content and restriction-site density explain $R^2 = 0.51$ of its per-bin coverage change relative to 20 minutes, against 0.23 at 40 and 0.03 at 180 minutes, so we do not interpret the dip. To ask what the coverage change follows, the per-bin change in $\log_2$ coverage relative to 20 minutes (170 808 bins) was regressed on these sequence covariates, and the residual was correlated with the compartment eigenvector E1, the insulation score and the distance to the nearest TAD boundary of the reference map, with significance against 200 circular shifts of each feature within its arm (smallest attainable $p = 0.005$). Only at 180 minutes, where sequence covariates explain little of the change, are the corrected and raw correlations the same; there coverage moves slightly away from TAD boundaries ($\rho = +0.065$ corrected and raw, shift-null band $\pm 0.030$, $p = 0.005$, about 0.045 after correction for the nine feature–time tests), with no association with E1 or insulation beyond correction for multiple tests. At 40 minutes all three features lie outside the shift null after correction (E1 $+0.145$, insulation $+0.041$, boundary distance $+0.027$; $p = 0.005$ each), but the raw correlations differ markedly (E1 $+0.33$, insulation $+0.18$) because compartment identity and GC content are correlated, so these values depend on the bias regression. At 60 minutes the corrected E1 correlation is $-0.30$ while the raw one is $+0.02$: the correction creates it. The architecture-aligned part of the coverage change is below 2% of its per-bin variance. Values are given in Table S10.

### Two-stage collapse test.

The two-stage test compares maps in a scalar collapse statistic. Let $S(H)$ be the scale-invariant residual of the $\chi$ collapse with the exponents fixed at hypothesis $H$ and only $\lambda_c$ free, let $H_{\text{mf}}$ be $(a, b) = (1/3, 1/3)$ and let $H_{\text{ref}}$ be a reference class. The statistic

$$\Delta = \ln S(H_{\text{ref}}) - \ln S(H_{\text{mf}}) \tag{S16}$$

is evaluated on one map, one ladder and one estimator, so the calibration bias enters both terms and is expected to largely cancel, which is assessed on controls of known class. Negative $\Delta$ means the collapse prefers $H_{\text{ref}}$ over mean field S13A. Neither stage assigns an asymptotic exponent. $H_{\text{ref}}$ is the pair $(0.2481, 0.1904)$ measured on the chr1 windows of this run, on the ladder actually used. Because this makes chr1 both reference and test set, the analysis was repeated with a synthetic anchor, $H_{g_0} = (0.189, 0.174)$, the exponents the estimator returns on Chung–Lu networks of known $g_0 = 3.3$ on the same ladder: $\Delta_{\text{ref}}$ and $\Delta_{g_0}$ are linearly related across the 30 windows (Deming slope 1.01, Spearman 0.93), and the Stage 1 verdicts agree in 30 of 30 windows.

**Table S10: Coverage change and genomic features in the cohesin washout series.** Per-bin change in $\log_2$ coverage relative to 20 minutes (each map normalised to its arm mean; 170 807–170 811 bins), regressed on sequence covariates (GC, $GC^2$, restriction-site count); bias $R^2$ is the variance explained by that regression. $\rho$ corrected: Spearman correlation of the residual with the feature of the reference map; $\rho$ raw: the same without the regression. Null band: 2.5–97.5% range of $\rho$ under 200 circular shifts of the feature within each arm, pooled over arms; $p$ from the same shifts (smallest attainable value 0.005). Nine feature–time tests: Bonferroni threshold 0.0056. E1 is oriented so that A compartments are GC-rich.

| Time vs 20 min | Bias $R^2$ | Feature | $\rho$ corrected (null band) | $p$ | $\rho$ raw |
| --- | --- | --- | --- | --- | --- |
| 40 min | 0.23 | E1 | $+0.145$ $(-0.018, +0.014)$ | 0.005 | $+0.326$ |
| | | Insulation | $+0.041$ $(-0.013, +0.011)$ | 0.005 | $+0.184$ |
| | | TAD-boundary distance | $+0.027$ $(-0.018, +0.016)$ | 0.005 | $-0.009$ |
| 60 min | 0.51 | E1 | $-0.299$ $(-0.040, +0.043)$ | 0.005 | $+0.024$ |
| | | Insulation | $-0.025$ $(-0.037, +0.036)$ | 0.15 | $+0.169$ |
| | | TAD-boundary distance | $-0.048$ $(-0.032, +0.033)$ | 0.010 | $-0.086$ |
| 180 min | 0.03 | E1 | $-0.040$ $(-0.030, +0.036)$ | 0.025 | $-0.037$ |
| | | Insulation | $+0.018$ $(-0.029, +0.037)$ | 0.26 | $+0.015$ |
| | | TAD-boundary distance | $+0.065$ $(-0.030, +0.030)$ | 0.005 | $+0.065$ |

### S0.1 Stage 1.

The mean-field null is the distribution of $\Delta$ on Chung–Lu controls at $g = 4.0$ matched in ladder shape and $N$ ($n = 16$; mean $\bar{\Delta} = 1.110$, standard deviation $s = 0.195$). A map rejects the mean-field endpoint if

$$\Delta < \bar{\Delta} - t_{0.999,15}\, s\sqrt{1 + 1/16} = 0.36, \tag{S17}$$

which allows for the uncertainty in $s$ (relative s.e. $1/\sqrt{2(n-1)} = 0.18$). A $3\sigma$ edge (0.52) is more permissive; the pass counts are the same under both. Of 30 windows on chr1 to chr3, 28 pass (8 of 10, 11 of 11 and 9 of 9;S13B ), all at $\Delta \leq -0.85$ in both Monte Carlo replicates. The two failing windows are the overlapping chr1-p windows at the telomeric start of the arm (3184 and 4368 bins, both starting at bin 0), so they are one region. Their $\Delta$ is unstable between the two Monte Carlo replicates ($+1.08$ and $+0.12$; $+0.77$ and $+0.24$), against a median replicate difference of 0.07 in the other windows: one replicate sits on the mean-field null and the other between the null and the passing windows. They have the highest free-fit $\hat{g}$ of the 30 (4.09 and 3.92, against 3.31 to 3.85), and across all windows $\Delta$ tracks $\hat{g}$ (Spearman 0.64) rather than coverage heterogeneity ($K$, $-0.16$), coverage coefficient of variation ($-0.16$), fill (0.37) or distance to the centromere (0.14) (Fig. S12). The relation with $\hat{g}$ is expected, because both are read from the same $\chi$ curves: a window whose free-fit exponents lie near mean field fits $H_{\mathrm{mf}}$ almost as well as $H_{\mathrm{ref}}$. Their $K$ is the lowest of the 30 (1.07 and 1.08), but the adjacent chr1-p window has the same $K$ (1.085) and passes clearly ($\Delta = -1.51$ and $-1.53$), so no single coverage property explains the failure. These are the windows closest to mean field, where $\Delta$ is least stable and cannot be told apart from it; they are excluded from Stage 2. The controls are matched to the windows in $N$ and ladder but not in fill.

**Stage 2.** Two maps are called equivalent, operationally at corresponding states, if their $\Delta$ values are equivalent within a margin, by a two one-sided test (TOST) [9, 10] against $\delta_\Delta = s_\Delta\, \delta_g$, where $s_\Delta \approx 3.95$ maps true $g$ to $\Delta$ and is distinct from the response slope $s_{\hat{g}}$, which maps true $g$ to the free-fit label. Equivalence of a calibrated statistic is not identification of identical exponents. Natural margins are 0.05 (calibration residual per map), 0.15 (ladder stability) and 0.24 (spread of $g$ among regions of one arm). Because the verdict depends on the margin, for each pair we report the smallest margin at which equivalence holds; for the 90% interval $[L, U]$ of the difference in $\Delta$ this is

$$\delta_g^{\min} = \max(|L|, |U|)/s_\Delta, \tag{S18}$$

not the half-width, unless the interval is centred on zero. Equivalence is not transitive, so all maps are placed on one $\Delta$ axis and pairs are tested from there. Equivalence is relative to the chr1 reference, the mean of the eight passing chr1 windows, and chr1 also supplies $H_{\text{ref}}$, a circularity. The noise model is $\text{Var}(\Delta_A - \Delta_B) = \sigma^2_{\text{seed}} + \sigma^2_{\text{cal}} + \sigma^2_{\text{region}} + \sigma^2_{\text{rep}}$, where $\sigma^2_{\text{region}}$ enters only for unpaired (non-homologous) windows; this is a conceptual model, and the variance components have not been separately estimated. With $s_\Delta = 3.95$ and the 90% intervals of the main analysis, the smallest margins at which equivalence holds are $\delta g^{\min} = 0.103$ for chr2−chr1 ($[L, U] = [+0.006, +0.405]$), 0.049 for chr3−chr1 ($[-0.194, +0.185]$) and 0.103 for chr3−chr2 ($[-0.405, -0.014]$), all below the 0.24 spread among regions of one arm. The chr2−chr1 and chr3−chr2 intervals exclude zero, so chr2 differs detectably from chr1 and chr3, by about 0.05 in $g$; this difference lies inside every margin of 0.15 or more and outside the 0.05 margin. To remove the circularity of the chr1 reference, the analysis was repeated with a synthetic anchor, $H_{g_0}$, the pair of exponents the estimator returns on Chung–Lu networks of known $g_0 = 3.3$ on the same ladder. $\Delta_{\text{ref}}$ and $\Delta_{g_0}$ are linearly related across the 30 windows (Deming slope 1.01, Spearman 0.93), the Stage 1 verdicts agree in 30 of 30 windows, the calibration slope becomes $s_\Delta = 4.16 \pm 0.11$ (chr1 anchor: $3.95 \pm 0.10$), and every pairwise interval stays inside the 0.24 margin under the synthetic anchor . Equivalence at the 0.24 margin therefore does not depend on using chr1 as the reference; equivalence at margins of 0.10 or below is not established for pairs involving chr2.

**Replicate scale.** Two biological replicates of the same cell line differ by $|\Delta g| \approx 0.11$ per arm,corresponding to a scatter of $\sigma_{\text{rep}} = 0.13$ (Fig. S13D). The unit of replication is the library, so windows of one chromosome from one library are not independent experimental units. With two libraries per line, window- and arm-level quantities are descriptive, and no population-level inference is drawn about cell lines.

### Cell-line comparison

We applied the test to 16 chromosome arms in GM12878, IMR90 and K562, each with two biological replicates [11]. K562 is aneuploid and its copy number enters coverage [12]. K562 values are conditional on the exclusion of libraries whose threshold reached the fit bound (below). In the remaining arms the effective $g$ lies in the same range for all three lines and varies from arm to arm within a line by about 0.5, more than between lines. Pooled over arms, IMR90 sits above GM12878 by 0.111 (arm-level s.e. 0.021, $n = 16$), toward mean field. The shift is comparable with the replicate scatter of 0.13 per map, and between-line differences in $|\Delta g|$ of one window are almost the size of the replicate differences (Fig. S13D). Arms of one library are not independent replicates, and with two libraries per line this is descriptive and supports no population-level inference. The effective scaling coordinate thus varies more across genomic regions than between these cell lines and discriminates poorly at the level of individual maps. Libraries whose threshold reached the fit bound were excluded: 4 of the 32 K562 arm-libraries (16 arms × 2 libraries) and none of the 64 from GM12878 or IMR90 (crosses in Fig. S13C), that is 4 of 96 arm-libraries in all. All four lie at the low end of $g$ (3.19 to 3.29), and because $\lambda_c$ at the bound makes their $g$ an upper bound, their true values are lower still. Excluding them raises the K562 mean and narrows its spread, so any statement that K562 lies in the same range as the other lines is conditional on this exclusion; the arm-level values are not corrected for copy number, whereas the tiles of Fig. 2C and the 30 control windows of the percolation distance (Fig. S15) were restricted to copy-number-uniform regions.

### Percolation distance and its controls

*Definition.* Windows of 1592 bins (15.9 Mb) are cut from the 10 kb maps and are never coarse-grained, because the distance depends on the box size; all maps are therefore compared at the same $N$. Each window is evaluated at its own susceptibility peak $\lambda_\chi$, the refined maximum of $\chi(\lambda)$ measured on the window itself (2000 realisations), not the extrapolated $\lambda_c$. At $\lambda_\chi$ the raw counts with $|i-j| \geq 2$ are turned into a bond graph, $p_{ij} = 1 - \exp(-\lambda_\chi m_{ij}/T)$, and from $R = 16\,000$ realisations three laws of the non-giant clusters (largest cluster removed) are recorded: the cluster-size law $P(s)$; the genomic-extent law $P(L)$, with $L$ the span between the first and last locus of a cluster; and the separation law of connected pairs, $P_{\mathrm{conn}}(r) \propto \pi(r)(N-r)$, with $\pi(r)$ the probability that two loci a distance $r$ apart belong to the same cluster. The same laws are measured on a null of the same window that keeps its distance kernel, coverage profile, $K$ and fill and destroys the remaining arrangement (three independent draws), and the descriptor of map $A$ is the residual $\delta_A(y) = Q_A(y) - \langle Q_A^{\mathrm{null}}(y) \rangle$, concatenated over the three laws. The distance between maps is a linearised Hellinger distance of the residuals,

$$d^2(A,B) = \frac{1}{8} \sum_y \frac{[\delta_A(y) - \delta_B(y)]^2}{\mathrm{ref}(y)}, \tag{S19}$$

where $\mathrm{ref}(y)$ is the mean law of the real maps in the window and bins with $\mathrm{ref}(y) < 10^{-4}$ are dropped. Two noise floors set the scale: the Monte Carlo floor, the mean over maps of $d$ between two halves of the realisations divided by $\sqrt{2}$; and the randomisation floor, the spread between residuals formed against each null draw separately. They are combined in quadrature, and distances are expressed in units of this floor. Distances between lines are divided by the mean within-line replicate distance of the same window. SCC is computed with HiCRep [13] on the same 1592-bin windows and the same raw count matrices as the distance (resolution 10 kb, smoothing parameter $h = 20$, distances from 0 to 5 Mb, the standard range; SCC includes the diagonal, which the percolation graph excludes). A variant using all distances within the window (up to 15.9 Mb) gives the same conclusions and is reported alongside. To compare the two measures as classifiers, every between-line distance in a window is compared with every replicate distance of that window ($4 \times 2 = 8$ comparisons per pair of lines); the AUC is the fraction of comparisons in which the between-line distance is the larger, ties counted as one half, and Cliff's $\delta = 2\,\mathrm{AUC} - 1$. Intervals are 95% bootstrap intervals over chromosomes (20 000 resamples of whole chromosomes with all their windows), and the difference in AUC between the two measures is taken window by window on the same bootstrap draws.

**Results.** Across 149 windows on 22 chromosomes, between-line distances divided by the mean within-line distance lie mostly above 1 for all three pairs of lines, with GM12878–IMR90 the furthest apart and GM12878–K562 the closest (S14B). The separation is modest: the ratio exceeds 2 in only a minority of windows (about 40%, 15% and 7% for GM12878–IMR90, IMR90–K562 and GM12878–K562). Across 2235 map pairs (149 windows $\times$ 15 pairs), the distance is only weakly related to $1 - \mathrm{SCC}$ within each class of pair: Spearman $\rho = -0.03$ among the 447 replicate pairs and $+0.16$ among the 1788 between-line pairs with SCC up to 5 Mb ($-0.20$ and $+0.21$ with all distances in the window; S14C). Pooled over both classes $\rho = 0.34$, which reflects that both measures are larger between lines than between replicates rather than agreement within a class; per chromosome the pooled correlation ranges from $+0.01$ to $+0.63$. The distance is not the better classifier: averaged over windows, it separates between-line from replicate pairs with AUC 0.80 $[0.76, 0.82]$ (Cliff's $\delta = 0.59$), whereas $1 - \mathrm{SCC}$ reaches about 1.00 in nearly every window at either distance range, so the AUC of the distance is lower by 0.20 on average and lower on all 22 chromosomes. The two are best read as complementary, and we do not present the distance as a better measure of difference between cell lines. The 149 windows are effectively disjoint: neighbouring windows overlap by at most 30 kb (0.05% of the total), from window edges that differ slightly between samples, not from shared bins.

**Controls.** Controls on a 30-window subset against descriptive acceptance tolerances give a mixed verdict (Fig. S15). Two independent depth-matched nulls lie at 0.86 times the floor (tolerance 1.2), and all 180 maps exceed their reference distributions of 199 depth-matched multiplicative coverage-and-distance nulls (exact $p = 1/200$, the smallest possible), so every real map departs from its multiplicative coverage-and-distance null beyond noise. The coverage-swap gate failed: giving map A the coverage profile of line B moves it by 1.9 times the floor (tolerance 1.2) and brings it closer to B, because the multiplicative coverage-and-distance null shares contacts by $\kappa^{0.7}$ and not by the exact coverage product. Replicates differ in coverage almost as much as the lines do (standard deviation of $\log_2$ coverage 0.29 within a line, 0.41 between), and after a linear coverage adjustment about 77% of the between-line effect remains (95% CI 53 to 100%, cluster bootstrap over windows). The distance is therefore not coverage-invariant, and the remaining 77% does not show that this fraction is independent of coverage. These diagnoses are post hoc and the failed gate stands. We do not claim that the distance reads architecture beyond coverage, and we leave a label-permutation null for follow-up. Null–null distances use two independent depth-matched multiplicative coverage-and-distance nulls; the linear adjustment regresses the between-line distance divided by the floor on the difference in coverage between the two maps.

### Per-map tables and data provenance

Table S11 summarises the per-map estimates that support the main text; the full per-map tables (raw and calibrated $g$, $\lambda_c$, flags for maps at the fit bound) are supplied as Supplementary Data.

**Datasets.** All Hi-C and Micro-C data were obtained from the 4D Nucleome (4DN) Data Portal. (i) The six GM12878 chr1 windows (main Figs. 1 and 2A–B) use the combined GM12878 in situ Hi-C map (MboI, hg38; 4DN 4DNFIYECESRC), which pools the replicate libraries of Rao et al. [11]. (ii) The cell-line tiles (main Fig. 2C–D) use the two biological replicate libraries of GM12878, IMR90 and K562 from the same study [11], analysed separately and not pooled. Each library was thinned binomially, chromosome-wide, to the depth of the shallowest of the six libraries on that chromosome ($4.31 \times 10^6$ contacts on chr1; $0.47$–$4.31 \times 10^6$ across chromosomes). (iii) H1 hESC Hi-C (DpnII) and Micro-C (MNase) are from Krietenstein et al. [14] (4DN experiment sets 4DNES2M5JIGV and 4DNES21D8SP8). For each arm the two maps were restricted to bins with contacts in both, and the deeper map was thinned to the total of the shallower one (section “Read thinning and depth”). (iv) The cohesin series is the HCT-116 RAD21-mAC auxin-inducible degron series of Rao et al. [15] (GSE104334): a 6 h auxin-depletion library and washout at 20, 40, 60 and 180 minutes, analysed on 20 chromosome arms.

**Table S11: Summary of $g$ and $\lambda_c$ estimates per chromosome, window and cell line.** Sets (a) to (d) summarise the datasets, the number of observations and the principal features of each analysis; the full tables are supplied as Supplementary Data.

| Set | Data | Rows | What to note |
| --- | --- | --- | --- |
| (a) | Cohesin series, RAD21 degron, 20 arms × 5 conditions, $R = 1000$ | 100 | 92 maps read above the $g = 4.2$ control; absolute $g$ is not calibrated; offsets are positive. A total of 92 maps have raw $\hat{g}$ values above the raw estimate returned by the $g_0 = 4.2$ control on their respective ladders (3.78-3.88). Their calibrated exponents are therefore right-censored ($g > 4.2$), and absolute $g$ values are not calibrated for this series. This is the saturation shown in Fig. S1C, viewed from the data side: the raw labels of these maps lie on the flat upper plateau of the estimator response curve. |
| (b) | GM12878 chr1 windows of Fig. 2, 3184 bins, 4 rungs | 6 | $q_{\mathrm{w3184}}$ has the lowest calibrated $g$ ($\approx 3.10$); $p_{\mathrm{w0}}$ is above the top control. |
| (c) | GM12878 windows of the two-stage test, chr1–3, free fit at a 5% edge | 30 | Free-fit offsets range from $-0.05$ to $-0.12$; $g$ is obtained from the constrained fit. |
| (d) | Cell lines, 21 regions × 6 libraries, $R = 110$ | 126 | Five maps are at the $0.05\,\lambda_c$ bound (four K562B1,one GM12878B3); K562B1 versus K562B2: $K = 1.27$ versus 1.10, $\Delta g = 0.22$. |

$g_{\mathrm{raw}}$ is from the $\chi$ collapse; $g_{\mathrm{calibrated}}$ inverts it through the Chung–Lu response curve of the same ladder (Fig. S2;The per-ladder calibration table S12 ). Values reported as $> 4.2$ lie above the top control. For flagged maps, $\lambda_c$ lies on the fit bound, so $g$ is an upper bound and its standard deviation is not meaningful. Compare maps using raw $g$ only on identical ladders.Standard deviations are from the parametric bootstrap (12 replicates per map for sets (a) and the H1 maps, R = 1000; 8 replicates for set (d), R = 110); in set (d) the spread between libraries of one line (0.15–0.21) is about twice the bootstrap s.d

**Table S12: Calibration of the free-fit label for every ladder shape.** Recovered $g$ (mean over seeds, s.d. in brackets) for Chung–Lu networks of known $g$ built on each ladder and collapsed with the polished estimator used for the real maps ($R = 1000$; three seeds per $g$ for the arm ladders, five for the window ladder). Slope: $[g_{\mathrm{rec}}(3.9) - g_{\mathrm{rec}}(3.3)]/0.6$. Arm ladders are labelled by their finest rung.

| Ladder | Rungs ($N$) | $n$ | $g = 3.0$ | 3.1 | 3.3 | 3.6 | 3.9 | 4.2 | Slope |
|---|---|---|---|---|---|---|---|---|---|
| Arm, $N = 3872$ | 121–3872 | 6 | – | 3.47 (0.02) | 3.58 (0.04) | 3.75 (0.03) | 3.85 (0.02) | 3.88 (0.03) | 0.44 |
| Arm, $N = 4256$ | 133–4256 | 6 | – | 3.46 (0.01) | 3.58 (0.02) | 3.72 (0.02) | 3.82 (0.01) | 3.87 (0.05) | 0.40 |
| Arm, $N = 4576$ | 143–4576 | 6 | – | 3.43 (0.03) | 3.57 (0.02) | 3.69 (0.01) | 3.80 (0.01) | 3.88 (0.02) | 0.38 |
| Arm, $N = 4864$ | 152–4864 | 6 | – | 3.42 (0.01) | 3.56 (0.02) | 3.70 (0.04) | 3.82 (0.01) | 3.88 (0.01) | 0.42 |
| Arm, $N = 5760$ | 180–5760 | 6 | – | 3.41 (0.02) | 3.52 (0.02) | 3.70 (0.02) | 3.77 (0.02) | 3.86 (0.01) | 0.41 |
| Arm, $N = 5792$ | 181–5792 | 6 | – | 3.40 (0.02) | 3.51 (0.01) | 3.68 (0.02) | 3.79 (0.02) | 3.88 (0.00) | 0.48 |
| Arm, $N = 6912$ | 216–6912 | 6 | – | 3.38 (0.03) | 3.52 (0.02) | 3.67 (0.01) | 3.76 (0.02) | 3.84 (0.01) | 0.40 |
| Arm, $N = 8896$ | 278–8896 | 6 | – | 3.34 (0.02) | 3.50 (0.02) | 3.65 (0.01) | 3.80 (0.02) | 3.83 (0.02) | 0.51 |
| Arm, $N = 8992$ | 281–8992 | 6 | – | 3.35 (0.03) | 3.49 (0.02) | 3.64 (0.00) | 3.74 (0.02) | 3.81 (0.03) | 0.41 |
| Arm, $N = 9056$ | 283–9056 | 6 | – | 3.35 (0.01) | 3.50 (0.01) | 3.66 (0.01) | 3.75 (0.01) | 3.83 (0.02) | 0.41 |
| Arm, $N = 9600$ | 300–9600 | 6 | – | 3.34 (0.02) | 3.48 (0.02) | 3.66 (0.01) | 3.75 (0.01) | 3.82 (0.03) | 0.45 |
| Arm, $N = 9888$ | 309–9888 | 6 | – | 3.35 (0.01) | 3.49 (0.01) | 3.65 (0.01) | 3.73 (0.02) | 3.79 (0.03) | 0.40 |
| Arm, $N = 9952$ | 311–9952 | 6 | – | 3.32 (0.02) | 3.50 (0.02) | 3.62 (0.01) | 3.75 (0.00) | 3.83 (0.01) | 0.43 |
| Arm, $N = 10400$ | 325–10400 | 6 | – | 3.33 (0.00) | 3.49 (0.00) | 3.64 (0.02) | 3.73 (0.03) | 3.82 (0.01) | 0.40 |
| Arm, $N = 10944$ | 342–10944 | 6 | – | 3.31 (0.02) | 3.47 (0.00) | 3.62 (0.01) | 3.75 (0.01) | 3.79 (0.03) | 0.47 |
| Arm, $N = 11968$ | 374–11968 | 6 | – | 3.30 (0.01) | 3.47 (0.02) | 3.63 (0.00) | 3.73 (0.03) | 3.80 (0.04) | 0.44 |
| Arm, $N = 13088$ | 409–13088 | 6 | – | 3.28 (0.01) | 3.45 (0.01) | 3.62 (0.02) | 3.70 (0.01) | 3.80 (0.01) | 0.42 |
| Arm, $N = 13792$ | 431–13792 | 6 | – | 3.29 (0.02) | 3.45 (0.01) | 3.61 (0.01) | 3.71 (0.03) | 3.78 (0.03) | 0.43 |
| Arm, $N = 14368$ | 449–14368 | 6 | – | 3.27 (0.01) | 3.44 (0.02) | 3.61 (0.02) | 3.70 (0.02) | 3.78 (0.02) | 0.43 |
| Windows (Fig. 2) | 398–3184 | 4 | 3.31 (0.01) | – | 3.52 (0.03) | 3.68 (0.04) | 3.81 (0.01) | 3.87 (0.05) | 0.48 |

**Table S13: Interaction in the synthetic model at equal network heterogeneity.** $I(\sigma, K)$ on the exact mean-degree axis, with 90% bootstrap intervals (500 resamples); ten realisations per cell. Correlated: Gaussian kernel of 12, 16 or 20 bins and a white fraction of 0.25. Results at $\sigma = 2$ are not identified. n.i., not identified; –, not evaluated.

| $\sigma$ | $K$ | Independent | Correlated, 12 bins | Correlated, 16 bins | Correlated, 20 bins |
|---|---|---|---|---|---|
| 0.5 | 1.10 | +0.004 [−0.002, +0.009] | −0.001 [−0.006, +0.004] | −0.003 [−0.007, +0.002] | −0.005 [−0.010, +0.001] |
| 0.5 | 1.15 | +0.001 [−0.003, +0.006] | −0.004 [−0.008, +0.001] | −0.006 [−0.011, −0.001] | −0.005 [−0.009, 0.000] |
| 0.5 | 1.20 | 0.000 [−0.005, +0.006] | −0.003 [−0.008, +0.003] | −0.007 [−0.012, −0.001] | −0.008 [−0.013, −0.003] |
| 0.5 | 1.30 | – | −0.006 [−0.011, −0.001] | −0.008 [−0.013, −0.003] | −0.008 [−0.013, −0.003] |
| 0.5 | 1.40 | – | −0.002 [−0.008, +0.002] | −0.002 [−0.007, +0.003] | −0.003 [−0.008, +0.002] |
| 1 | 1.10 | +0.008 [+0.003, +0.014] | −0.016 [−0.021, −0.011] | −0.018 [−0.023, −0.012] | −0.018 [−0.024, −0.012] |
| 1 | 1.15 | +0.010 [+0.005, +0.015] | −0.022 [−0.028, −0.016] | −0.023 [−0.028, −0.019] | −0.026 [−0.031, −0.021] |
| 1 | 1.20 | +0.012 [+0.006, +0.017] | −0.018 [−0.024, −0.012] | −0.021 [−0.026, −0.015] | −0.022 [−0.027, −0.016] |
| 1 | 1.30 | – | −0.016 [−0.022, −0.009] | – | – |
| 1.5 | 1.10 | +0.038 [+0.030, +0.046] | +0.024 [+0.013, +0.033] | +0.021 [+0.011, +0.031] | +0.018 [+0.006, +0.032] |
| 1.5 | 1.15 | +0.045 [+0.038, +0.052] | +0.034 [+0.024, +0.045] | +0.030 [+0.017, +0.042] | +0.031 [+0.017, +0.044] |
| 1.5 | 1.20 | +0.052 [+0.044, +0.061] | +0.040 [+0.023, +0.057] | +0.040 [+0.021, +0.060] | +0.035 [+0.013, +0.055] |
| 1.5 | 1.30 | – | +0.064 [+0.053, +0.074] | +0.068 [+0.058, +0.078] | +0.072 [+0.059, +0.085] |
| 1.5 | 1.40 | – | +0.066 [+0.052, +0.080] | +0.060 [+0.048, +0.071] | n.i. |

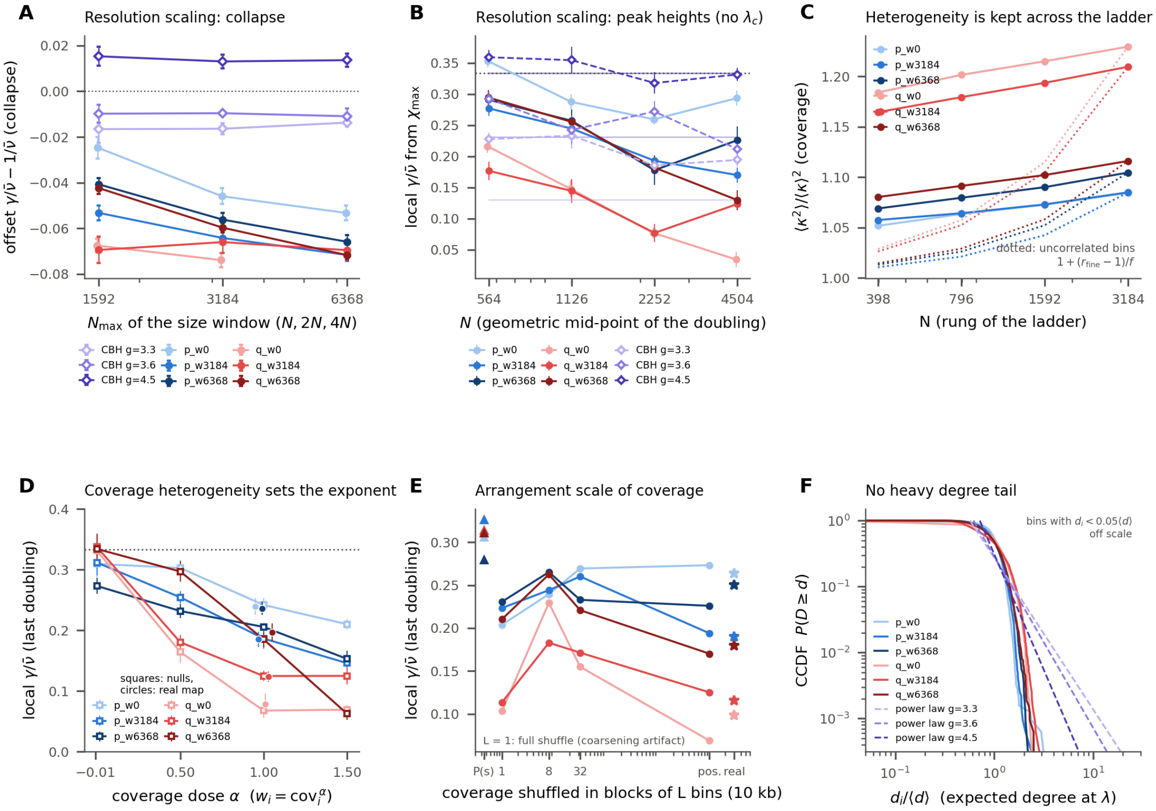


**Figure S5: Effective exponents depend on the amount and spatial organisation of coverage heterogeneity, not on a heavy degree tail.** Six GM12878 chr1 windows (p arm, blue; q arm, red) and CBH controls of known $g$ (purple); estimators as in Fig. 1 of the main text; errors are s.e. over Monte Carlo seeds. (**A**) Collapse offset $\gamma/\bar{\nu} - 1/\bar{\nu}$ against the largest size in the fitted window ($N$, $2N$, $4N$). CBH controls remain nearly constant. The p-arm windows and q_w6368 become more negative with increasing size, q_w3184 is flat, and q_w0 has only two points. (**B**) Local $\gamma/\bar{\nu}$ from the growth of the susceptibility peak at successive doublings, without $\lambda_c$. Real-map exponents fall over the first doublings and are not monotonic at the largest $N$. Horizontal lines, exact control values; the $g = 3.3$ control reads above its exact value. (**C**) Coverage heterogeneity $\langle\kappa^2\rangle/\langle\kappa\rangle^2$ across the ladder. Windows retain 60 to 80% of their excess heterogeneity after eightfold coarsening; dotted lines, expectation for uncorrelated bins. (**D**) Local $\gamma/\bar{\nu}$ at the last doubling for coverage $\times P(s)$ nulls (squares) against the coverage weighting $\alpha$ ($w_i = \kappa_i^{\alpha}$); circles, real maps, placed at $\alpha = 1$; dotted line, mean field (1/3). Increasing the weighting lowers the exponent. (**E**) Local $\gamma/\bar{\nu}$ at the last doubling after shuffling the measured coverage in blocks of $L$ bins (10 kb). Triangles, $P(s)$ only; “pos.”, coverage in its measured order; stars, real maps. Shuffling at $L = 8$ to 32 (80 to 320 kb) raises the exponent above the real value in most windows, so the arrangement of coverage contributes to the reduction. $L = 1$, the full shuffle, loses most of the heterogeneity on coarse rungs and is not interpreted. (**F**) Complementary cumulative distribution of the expected degree. The distributions are narrow and lack the power-law tails of the reference graphs (dashed).

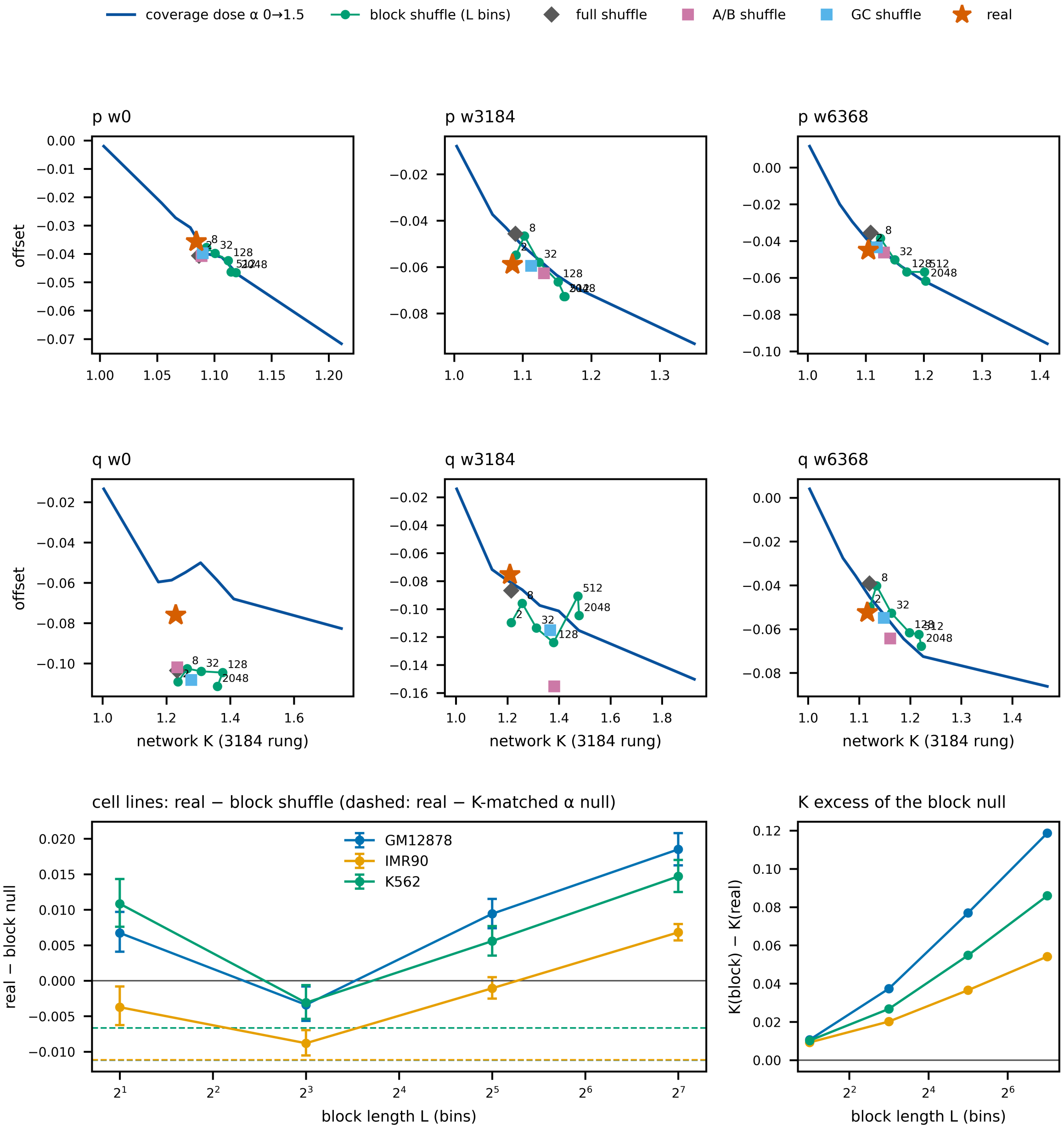


**Figure S6: What the block nulls preserve of the coverage arrangement.** Top and middle, GM12878 chr1, six windows (p and q arms at $w0$, $w3184$ and $w6368$): collapse offset against the network heterogeneity $K$ at the 3184-bin rung. Line, coverage dose $\alpha = 0$ to 1.5; green points, block-shuffled coverage at block lengths $L = 2$ to 2048 (labelled); diamond, full shuffle; squares, A/B-shuffle and GC-shuffle; star, real map. Bottom left, real minus block-shuffle offset against $L$ in GM12878, IMR90 and K562 (90% tile-resample interval within a line; dashed, real minus the $K$-matched dose null). Bottom right, difference in network heterogeneity, $K(\text{block}) - K(\text{real})$, against $L$.

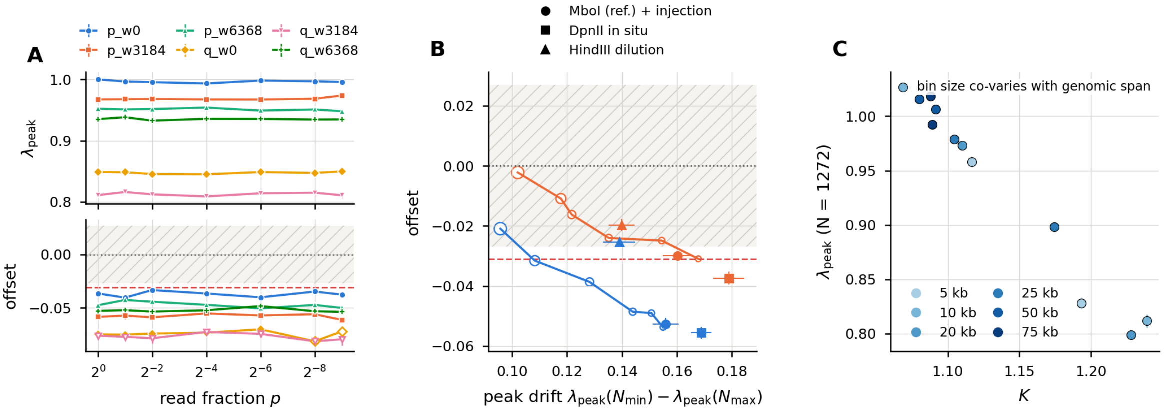


**Figure S7: Technical controls for the coverage-dependent effects in Fig. 2 of the main text.** (**A**) Read-depth thinning of six chr1 windows ($N = 3184$) leaves $\lambda_{\mathrm{peak}}$ and the collapse offset unchanged down to 1/512 depth; offsets are unreliable where fits reach the $\lambda_c$ bound. (**B**) Library-protocol controls in two chr10 windows (blue, orange): offset against peak drift for the MboI reference with increasing injected background (open circles), a DpnII in situ library (squares) and a HindIII dilution library (triangles). (**C**) Bin-size dependence at fixed graph size ($N = 1272$). $\lambda_{\mathrm{peak}}$ decreases with $K$ (OLS slope $-1.40$, $r = -0.99$, $n = 12$); bin size and genomic span co-vary and cannot be separated in this design.

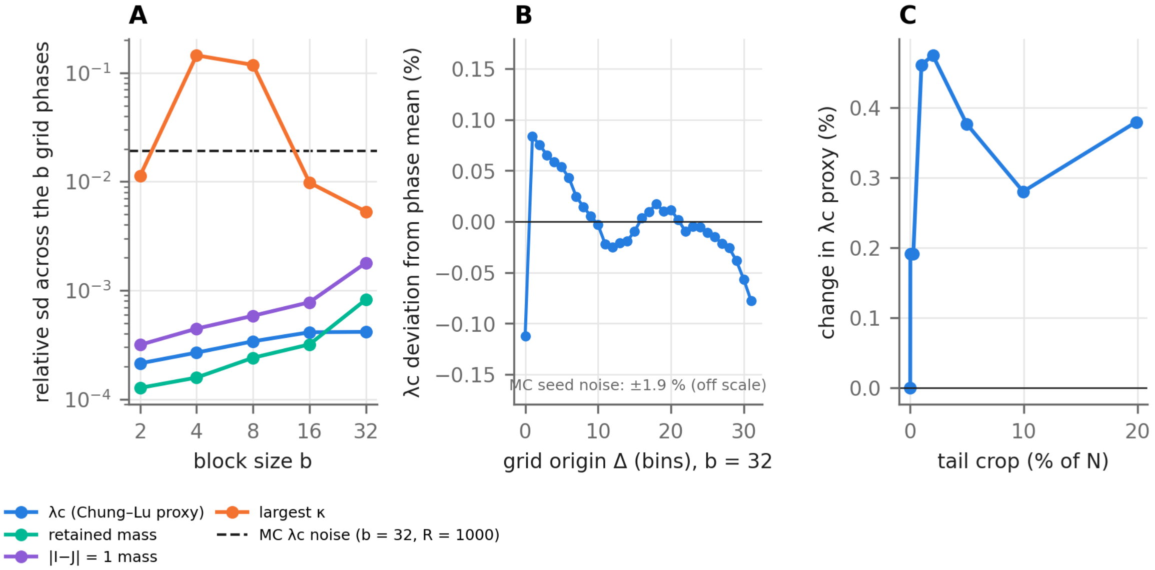


**Figure S8: Sensitivity of coarse-map quantities to grid-origin selection and tail cropping.** (**A**) Relative s.d. across the $b$ grid origins of four coarse-map quantities at matched $\lambda$: threshold proxy $\lambda^{\mathrm{CL}} = \langle\kappa\rangle^2/\langle\kappa^2\rangle$ (blue), retained mass (green), $|I - J| = 1$ mass (purple) and largest $\kappa$ (orange). (**B**) Deviation of $\lambda^{\mathrm{CL}}$ from its mean over the 32 origins at $b = 32$. The pipeline's own origin ($\Delta = 0$) is the most deviant ($-0.11\%$), still about $17\times$ below the Monte Carlo seed noise ($\pm 1.9\%$, off scale). (**C**) Change in $\lambda^{\mathrm{CL}}$ with tail crop at $b = 32$. Any crop of 1 to 32 bins removes the last 32-bin block (0.27% of the arm), hence the step at the smallest crops.

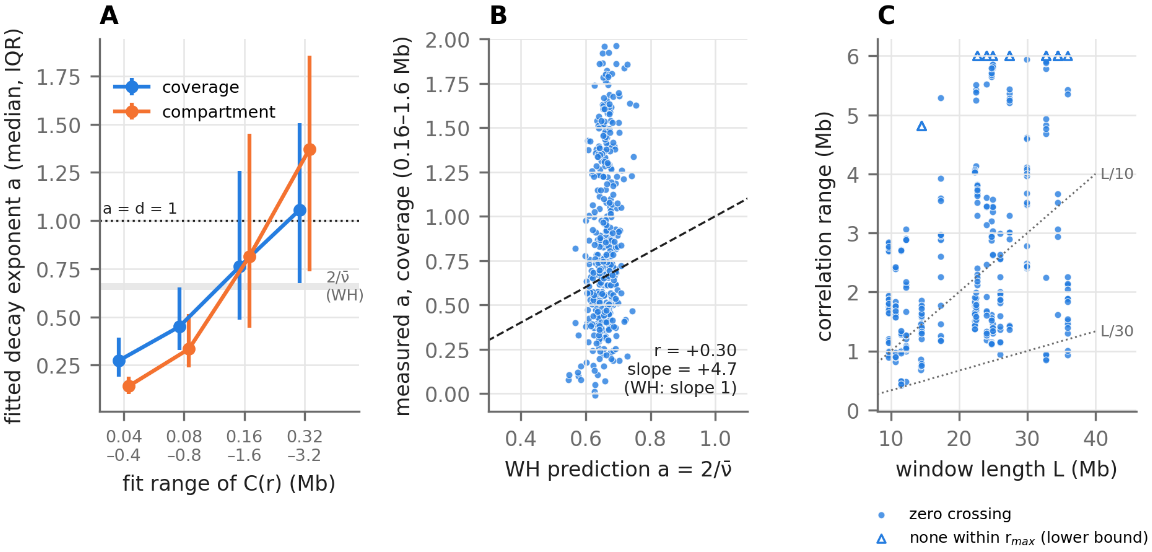



**Figure S9: Coverage and compartment correlations do not follow a consistent power law.** (**A**) Exponent $a$ fitted to $C(r) \propto r^{-a}$ for coverage (blue) and the compartment track (orange) over four fit ranges; median and IQR over 400 windows (20 arms × 5 conditions). Grey band: Weinrib–Halperin prediction $2/\bar{\nu}$; dotted: $a = d = 1$. … The exponent drifts with the range, so there is no consistant power law. (**B**) Per-window test at 0.16–1.6 Mb: measured coverage exponent against $2/\bar{\nu}$. Dashed: prediction (slope 1); measured $r = +0.30$, slope 4.7. (**C**) Range of the compartment correlation (first zero crossing) against window length; triangles: no crossing within $r_{\max}$ (lower bound). Dotted: $L/10$ and $L/30$. Median range 1.8 Mb.

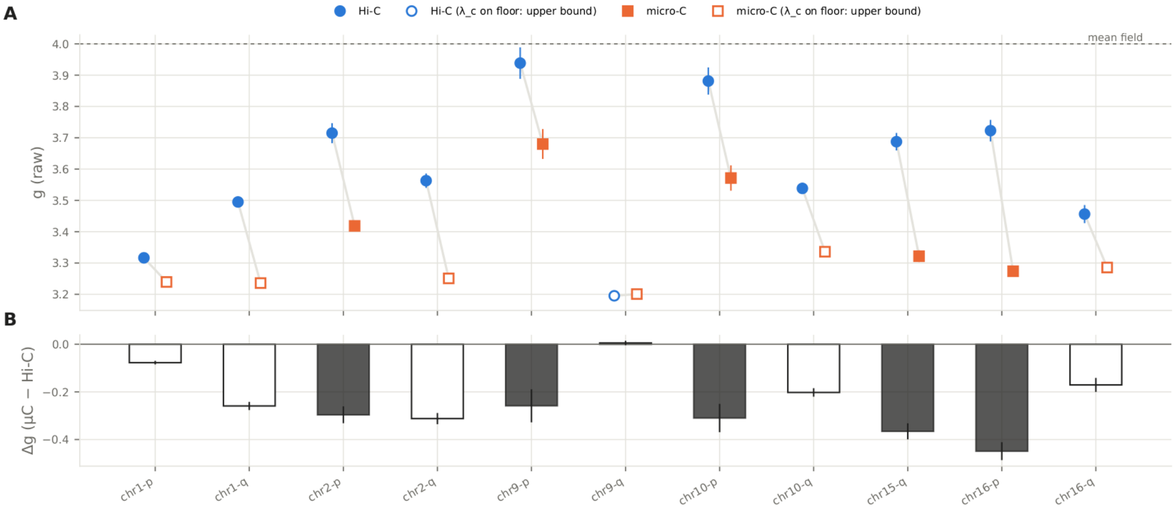



**Figure S10: Hi-C versus Micro-C on all chromosome arms.** (**A**) Raw $g$ for both maps on all 11 chromosome arms (bootstrap s.d.). Hollow markers: $\lambda_c$ at the fit floor, so $g$ is an upper bound. Dashed lines: mean-field value. (**B**) $\Delta g = g(\text{Micro-C}) - g(\text{Hi-C})$ for each arm; filled bars are the five clean arms, giving $\Delta g = -0.34 \pm 0.03$.The comparison of real maps with their coverage × P(s) nulls, on the five clean arms.

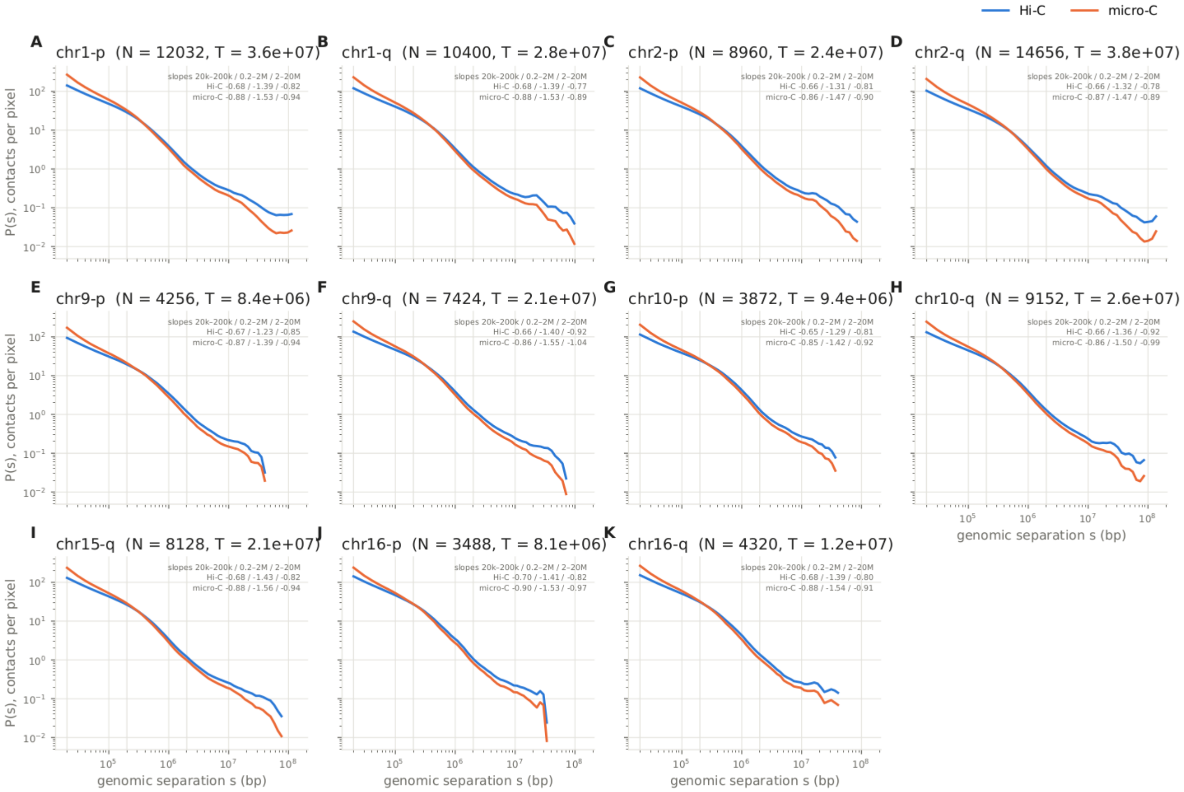


**Figure S11: Contact probability against genomic distance on each chromosome arm, Hi-C and Micro-C.** Log–log contacts per distance class, one panel per arm (A–K). Insets: local slopes over 20–200 kb, 0.2–2 Mb and 2–20 Mb. Micro-C (orange) is steeper at every scale on every arm. At 20–200 kb the slopes are $-0.85$ to $-0.90$ for Micro-C and $-0.65$ to $-0.70$ for Hi-C; at 0.2–2 Mb they are $-1.39$ to $-1.56$ and $-1.23$ to $-1.43$. The curves cross near 0.3 Mb. The difference in the $P(s)$ term between protocols is $-0.015 \pm 0.011$.

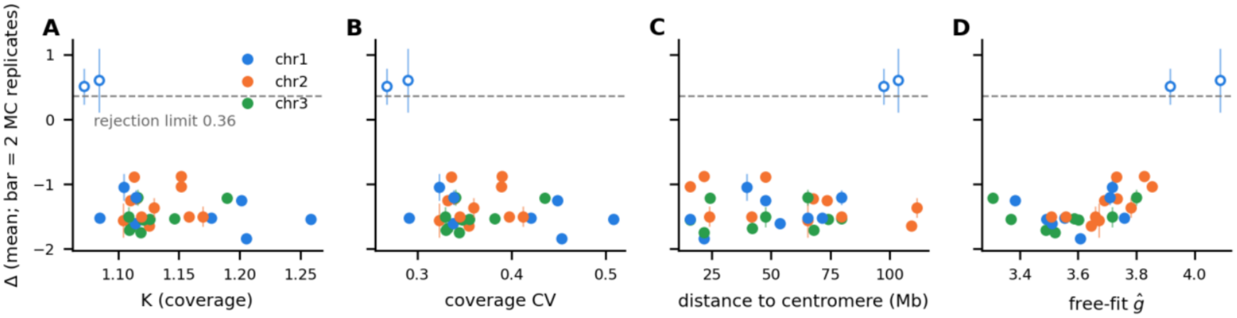


**Figure S12: Stage-1 statistic against window covariates.** $\Delta$ (mean of two Monte Carlo replicates; bars show the two replicates) for the 30 windows of chr1–3, plotted against (A) coverage heterogeneity $K$, (B) coverage coefficient of variation (CV) [$K = 1 + \mathrm{CV}^2$, so panels A and B carry the same ranking], (C) distance to the centromere, and (D) free-fit $\hat{g}$. A window rejects the mean-field null at Stage 1 if $\Delta$ falls below the 99.9% one-sided prediction limit of the null (0.36, dashed; null $1.110 \pm 0.195$, $n = 16$ Chung–Lu graphs with $g = 4.0$ on the same ladder) in both replicates; open circles denote the two windows that fail this criterion. These are overlapping chr1-p windows at the start of the arm (W3184_s0 and W4368_s0), which have the highest $\hat{g}$ values among the 30 (4.09 and 3.92; next highest, 3.83), among the lowest $K$ and CV values ($K = 1.08$ and 1.07; CV = 0.29 and 0.27; overall ranges: $K = 1.07$–1.26 and CV = 0.27–0.51), and strongly discordant $\Delta$ values between replicates (+1.08/+0.12 and +0.77/+0.24, respectively; median replicate difference elsewhere, 0.07). Across all 30 windows, $\Delta$ is associated with $\hat{g}$ (Spearman $\rho = 0.64$, $p = 2 \times 10^{-4}$; $\rho = 0.55$ among the 28 passing windows), but not with $K$ or CV ($\rho = -0.16$ and 0.03, respectively; among passing windows) or distance to the centromere ($\rho = 0.14$ and $-0.02$, respectively; among passing windows). Fill (not shown) gives $\rho = 0.36$ ($p = 0.049$) across all 30 windows and 0.25 among the passing windows. $\hat{g}$ is a collapse index that compresses towards approximately 3.9 on this ladder (recovered-versus-true slope, 0.38–0.51, on Chung–Lu graphs; $g = 3.9$ and 4.2 are indistinguishable; Table S 12); therefore, its association with $\Delta$ should not be interpreted as a dependence on the true exponent. Instead, the windows with the highest $\hat{g}$ and lowest $K$ are closest to mean-field behaviour, where $\Delta$ is least stable.

**Table S14: Real minus $K$-matched null for each estimator, and real minus known-class controls.** Upper part: means with 90% intervals ($t$-interval over six windows for chr1; tile-cluster bootstrap for cell lines, $n = 77$, 85 and 72 tile–library pairs). The offset formed from peak positions is noisy, depends on the $\lambda$ grid and has the opposite sign to the collapse offset; it is listed for completeness and not interpreted. Lower part: real minus Chung–Lu controls for 30 GM12878 windows on chr1–3.

| Estimator | chr1 | GM12878 | IMR90 | K562 |
|---|---|---|---|---|
| Offset, four rungs | −0.007 [−0.014, −0.0002] | −0.011 [−0.013, −0.010] | −0.011 [−0.012, −0.010] | −0.007 [−0.008, −0.006] |
| Offset, top three rungs | – | −0.016 [−0.018, −0.015] | −0.020 [−0.022, −0.019] | −0.010 [−0.011, −0.009] |
| $\gamma/\bar{\nu}$, collapse | −0.022 [−0.036, −0.008] | −0.018 [−0.022, −0.014] | −0.004 [−0.008, +0.0003] | −0.013 [−0.017, −0.009] |
| $\gamma/\bar{\nu}$, $\chi_{\max}(N)$ | −0.037 [−0.052, −0.022] | −0.014 [−0.018, −0.009] | −0.003 [−0.006, +0.001] | −0.010 [−0.014, −0.007] |
| Offset from peaks | – | +0.061 [+0.042, +0.081] | +0.120 [+0.091, +0.151] | +0.054 [+0.029, +0.079] |
| $\lambda_{\mathrm{peak}}$, finest rung | +0.014 [+0.008, +0.020] | +0.012 [+0.010, +0.015] | +0.026 [+0.024, +0.028] | +0.003 [+0.001, +0.005] |
| **Real minus controls** | **Nearest control level (Fig. 2D)** | | **Interpolated in $g$ (Fig. S3C)** | |
| 5% edge | −0.030 [−0.035, −0.026] | | $-0.030 \pm 0.002$ | |
| 30% edge | −0.028 [−0.032, −0.024] | | $-0.027 \pm 0.003$ | |
| 50% edge | −0.037 [−0.042, −0.033] | | $-0.035 \pm 0.003$ | |

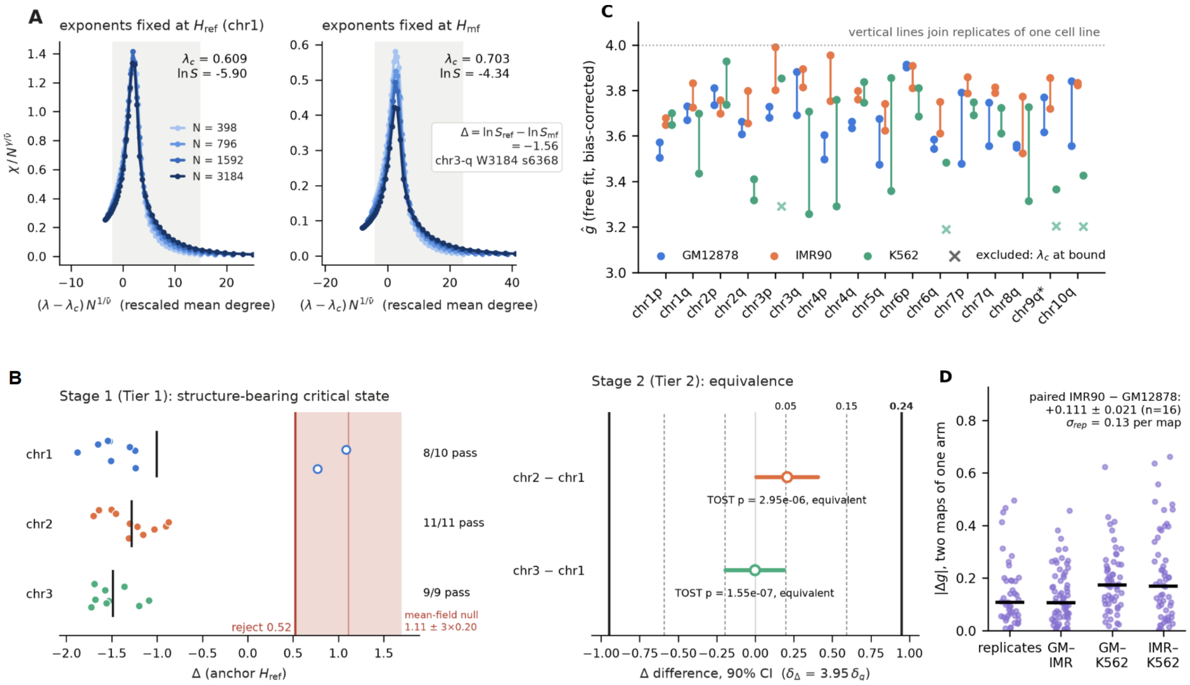


**Figure S13: Calibrated collapse comparisons and descriptive cell-line differences.** (**A**) Collapse of one window (chr3-q, $N = 398$ to $3184$) with exponents fixed at $H_{\mathrm{ref}}$ (left; $\ln S = -5.90$) and at $H_{\mathrm{mf}}$ (right; $\ln S = -4.34$); $\Delta = \ln S_{\mathrm{ref}} - \ln S_{\mathrm{mf}} = -1.56$. $S$ is the scale-invariant collapse residual with only $\lambda_c$ free. Axes are rescaled with the exponents of each hypothesis, so the scales differ between the two panels. Shaded: fitting range. (**B**) Left, Stage 1: $\Delta$ for windows of chr1 to chr3 (anchor $H_{\mathrm{ref}}$); the mean-field null is $1.110 \pm 0.195$ ($n = 16$ Chung–Lu networks at $g = 4.0$, matched in $N$ and ladder), and the line at 0.52 is its $3\sigma$ edge (the one-sided 99.9% prediction limit, 0.36, gives the same verdicts): 8/10, 11/11 and 9/9 windows pass. Open circles: the two overlapping chr1-p windows at the start of the arm, whose $\Delta$ differs strongly between the two Monte Carlo replicates (means $+0.60$ and $+0.51$); they are excluded from Stage 2. Black bars: group means over all plotted windows. Right, Stage 2: $\Delta$ differences of chr2 and chr3 from the chr1 reference (the mean of the eight passing chr1 windows) with 90% intervals; top axis, margins $\delta_g = 0.05$, 0.15 and 0.24 converted by $\delta_\Delta = 3.95\,\delta_g$. Both pairs are equivalent at $\delta_g = 0.24$; chr2−chr1 excludes zero and is not equivalent at 0.05 (smallest margins 0.10 and 0.05; Methods). TOST $p$-values are descriptive. (**C**) Effective label $\hat{g}$ (free fit, bias-corrected) for 16 arms in GM12878, IMR90, and K562. Vertical lines connect the two biological replicates of each cell line; crosses indicate libraries whose $\lambda_c$ reached the fitting bound ($\lambda_{\min} = 0.05$) and are excluded (4 of 32 K562 arm-libraries, all from replicate B1). chr9q* denotes the long arm of chromosome 9 (60.52–138.22 Mb, hg38).(**D**) Absolute difference in $\hat{g}$ for the same chromosome arm between two maps, considering biological replicates and the three pairwise cell-line comparisons (bars indicate medians). The paired IMR90–GM12878 difference is $+0.111 \pm 0.021$ (arm-level s.e., $n = 16$ arms; these are not independent biological replicates, so the value is descriptive). Replicate scatter is $\sigma_{\mathrm{rep}} = 0.13$ per map, calculated as the root-mean-square replicate difference divided by $\sqrt{2}$.

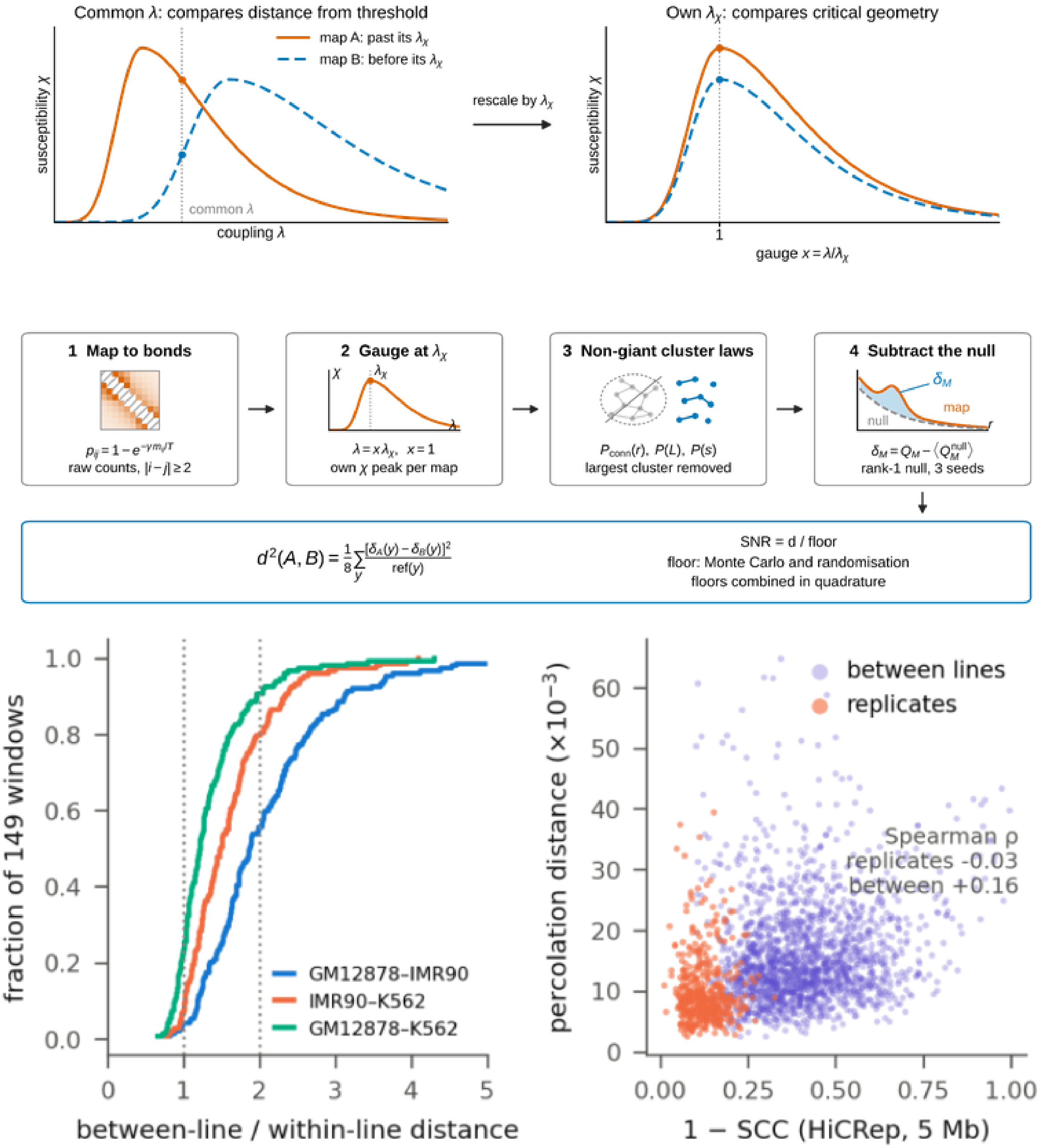


**Figure S14: Percolation distance at the aligned state.** (**A**) Schematic (curves illustrative). At a common coupling $\lambda$ (left) maps differ by their distance from threshold; at each map's own critical point $x = \lambda/\lambda_\chi = 1$ (right) they differ by critical geometry. Pipeline: raw contacts ($|i-j| \geq 2$) to bond percolation; non-giant cluster laws $P_{\mathrm{conn}}(r)$, $P(L)$, $P(s)$ at $\lambda_\chi$; residual $\delta$ against a multiplicative coverage-and-distance null (3 seeds); linearised $d(A, B)$ with Monte Carlo and randomisation floors combined in quadrature. (**B**) Percolation distance between maps of different lines divided by the mean within-line replicate distance, cumulative over 149 windows on 22 chromosomes (GM12878, IMR90, K562; two biological replicates each). Dotted lines at 1 and 2. (**C**) Percolation distance against $1 - \mathrm{SCC}$ (HiCRep, 5 Mb) for 2235 map pairs; replicates (orange) and between lines (purple). Spearman $\rho = -0.03$ (replicates) and $+0.16$ (between lines).

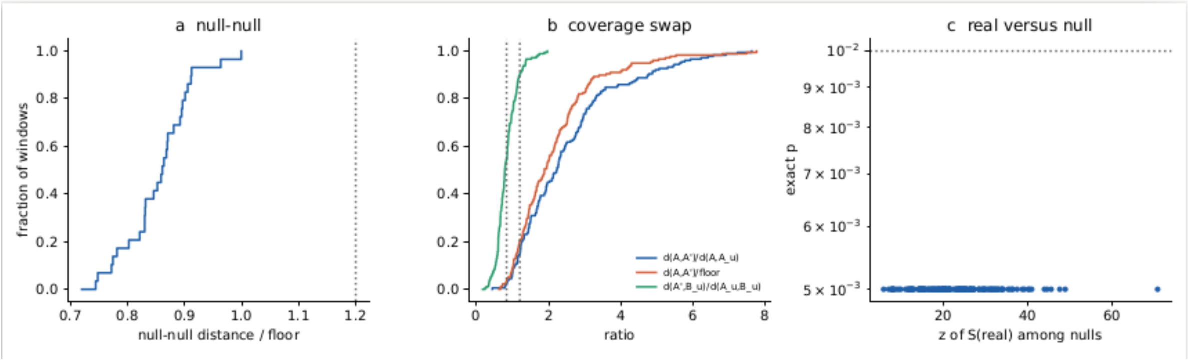


**Figure S15: Controls on the percolation distance.** (**A**) Null–null: distance between two independent depth-matched nulls divided by the floor, cumulative over 30 windows (median 0.86; tolerance 1.2, dotted). (**B**) Coverage swap: ratios $d(A, A')/d(A, A_u)$ (blue), $d(A, A')/$floor (orange) and $d(A', B_u)/d(A_u, B_u)$ (green) over 179 units; dotted lines mark the tolerance. The swap gate fails (median 1.9 times the floor against a tolerance of 1.2). (**C**) Real versus null: $z$ of the distance of each real map among its 199 depth-matched nulls (180 maps); exact $p = 1/200$ for every map, the smallest value possible (dotted line, 0.01).
